# The nucleic acid chimera EpiDEC promotes H3K18 debutyrylation in Alzheimer’s disease

**DOI:** 10.64898/2026.12.09.771679

**Authors:** Yiting Shi, Sai Liu, Wei Jiang, Fei Wang, Zheng Zhou, Yuan Sun, Haotian Li, Yue Yu, Chongxi Wang, Enhua Song, Qun Xue, Zheying Zhu, Guangji Wang, Xinuo Li

## Abstract

Precise pharmacological control of disease-associated histone post-translational modifications (PTMs) remains unachieved in Alzheimer’s disease (AD). We identify disrupted histone butyrylation homeostasis and implicate histone H3 lysine 18 butyrylation (H3K18bu) in AD pathogenesis. In over 500 plasma and 200 cerebrospinal fluid samples, butyrate and butyryl-CoA were reduced in AD, whereas disease models showed elevated histone butyrylation and H3K18bu. We identify SIRT1 as the primary H3K18bu debutyrylase and develop epigenetic directed-editing chimera (EpiDEC), an AI-guided nucleic-acid chimera recruiting SIRT1 to histone H3 for selective H3K18 debutyrylation. Subcutaneous EpiDEC (2 nmol/mouse) alleviated amyloid burden, neuroinflammation, oxidative stress, synaptic dysfunction, and cognitive deficits in APP/PS1 mice. These findings establish EpiDEC as a candidate precision PTM-intervention platform for AD and suggest a broadly applicable therapeutic-design framework with substantial translational promise.

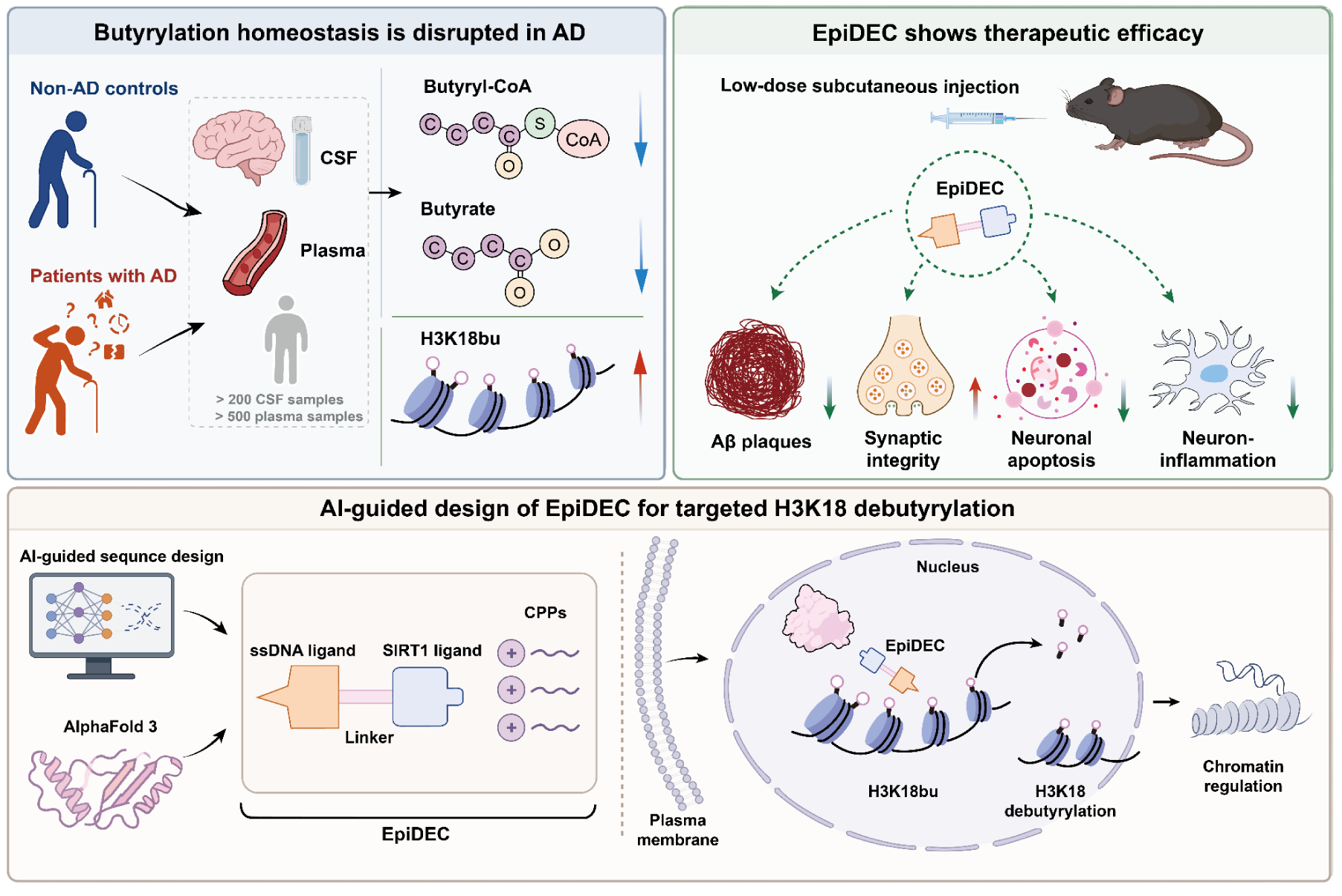

## Introduction

Alzheimer’s disease (AD) is a clinically and biologically heterogeneous disorder characterized by the convergence of multiple, partially overlapping pathogenic processes^1,2^. Over the past two decades, AD drug development has been associated with an estimated overall failure rate of 99.6%, while the few approved disease-modifying biologics are anti-amyloid monoclonal antibodies, notably aducanumab, lecanemab, and donanemab^3–5^. These large biologic therapies typically require intravenous infusion, are associated with substantial adverse effects, and impose a considerable treatment burden that may compromise patient adherence^6,7^. Collectively, these limitations underscore the need to develop new pharmacological strategies for AD.

Histone post-translational modifications (PTMs) regulate chromatin structure and gene expression, contributing to the maintenance of cellular homeostasis^8,9^. Their dysregulation has been implicated in diverse pathological conditions, including cancer^10^, metabolic disorders^11^, immune dysfunction^12^, and neurodegenerative diseases^13^. In AD, altered histone acetylation and cell type-specific changes in three-dimensional chromatin organization have been associated with transcriptional dysregulation^14,15^. Beyond the well-characterized roles of acetylation and methylation, newly identified metabolite-derived histone acylations expand the range of chemical states through which cellular metabolism can influence chromatin function^16^. These findings motivate pharmacological intervention at histone modification states; however, drug strategies that recruit endogenous modifying enzymes to histone substrates remain underexplored in AD.

Despite the growing recognition of histone PTMs as key regulators of disease pathogenesis, therapeutic strategies capable of selectively controlling a specific PTM state at a defined site on a target histone remain underdeveloped in AD. Previous studies have demonstrated the feasibility of locus-specific epigenetic regulation using engineered CRISPR–dCas9-based systems, including targeted recruitment of histone acetyltransferase activity to promoters and enhancers to modulate local histone acetylation and gene expression^17^. AceTAG recruits endogenous p300/CBP to genetically tagged histone H3.3 to induce targeted acetylation in cells^18^. However, extending these approaches to therapeutic interventions in AD remains challenging. Current drug-based approaches primarily act through modulation of writer and eraser activity, blockade of reader proteins, or indirect manipulation of upstream metabolic pathways that alter cofactor and substrate availability. Representative studies have shown that targeting PTM writers, erasers, or readers can ameliorate disease-related phenotypes in neurodegenerative models, including through CBP/p300 activation^19^, HDAC2 inhibition^20^, and BET bromodomain blockade^21^. Yet these enzyme- and reader-directed interventions generally do not provide simultaneous protein-, site-, and state-selective control of a disease-relevant histone PTM, underscoring the need to explore drug strategies that direct endogenous modifying enzymes toward histone substrates in AD.

Here, we identify disrupted histone butyrylation homeostasis in AD spanning both metabolic and epigenetic levels. In large clinical cohorts comprising more than 500 plasma samples and 200 cerebrospinal fluid (CSF) samples, we observed reductions in butyrate and butyryl-CoA, whereas disease models showed elevated protein butyrylation and increased histone H3 lysine 18 butyrylation (H3K18bu). We further identify H3K18bu as the most prominently elevated histone butyrylation event in AD and establish SIRT1 as the primary debutyrylase for H3K18bu. Collectively, these findings implicate H3K18bu in AD pathogenesis and provide a rationale for exploring its therapeutic modulation.

On this basis, we develop epigenetic directed-editing chimera (EpiDEC), an AI-guided nucleic-acid platform for targeted H3K18 debutyrylation that recruits SIRT1 to histone H3 and enables selective erasure of a disease-associated chromatin PTM state. EpiDEC demonstrates target engagement and rescue of disease-relevant phenotypes in cellular models and, notably, retains robust *in vivo* efficacy after low-dose subcutaneous administration at only 2 nmol per mouse. Under these conditions, EpiDEC ameliorates amyloid burden, neuroinflammatory and oxidative-stress responses, synaptic dysfunction, and cognitive deficits in APP/PS1 mice. These findings establish butyrylation as a therapeutically actionable layer of AD biology and support EpiDEC as a candidate therapeutic platform with a favorable developability profile and substantial translational potential in AD. More broadly, EpiDEC provides a conceptual and pharmacological framework for the rational design of precision therapeutics targeting specific PTM states on target proteins in diseases.

## Results

### Clinical cohort and model analyses identify disrupted butyrylation homeostasis in AD

Given the limited understanding of histone lysine butyrylation (Kbu) in AD^22–24^, we first examined its abundance across AD-relevant *in vivo* and *in vitro* models. Histone Kbu levels were markedly increased in APP/PS1 transgenic mice and in cellular models expressing the APP Swedish mutation (APPswe) (Figure 1A and 1B). To further define this butyrylation-related dysregulation, we quantified butyryl-CoA and butyrate in two large, well-characterized human clinical cohorts comprising more than 500 plasma samples and 200 cerebrospinal fluid (CSF) samples using targeted liquid chromatography-tandem mass spectrometry (LC-MS/MS) with multiple reaction monitoring (MRM) (Figure 1C). In both cohorts, butyryl-CoA levels were significantly lower in patients with AD than in cognitively normal controls (Figure 1D and Data S1). Consistent with this finding, short-chain fatty acid levels were also decreased in AD, with butyrate showing the most pronounced decline (Figure 1E and Data S1). A similar pattern of reduced butyryl-CoA and butyrate levels was observed in APP/PS1 mice (Figure S1A-S1C). The reduced levels of butyrate and butyryl-CoA may be associated with increased substrate utilization for protein butyrylation, potentially contributing to elevated Kbu levels in AD. Together, these findings reveal an imbalance between butyrate metabolism and protein butyrylation in AD.

**Figure 1.**
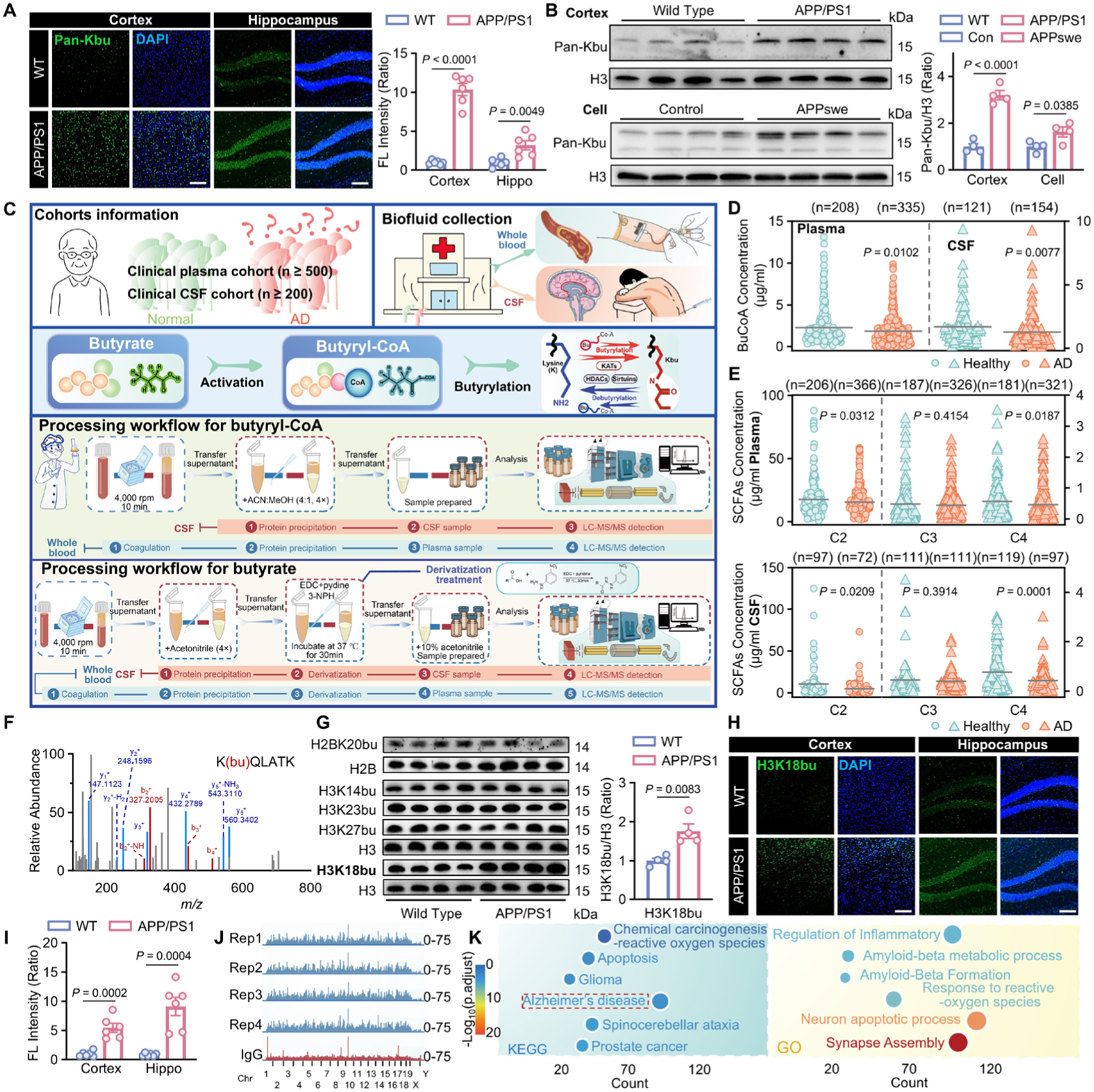
Elevated histone H3 lysine 18 butyrylation in Alzheimer’s disease models and associated chromatin landscapes. (**A**) Representative immunofluorescence images of pan-lysine butyrylation (pan-Kbu) staining in cortical and hippocampal sections from wild-type (WT) and APP/PS1 mice. n = 6 mice per group. Scale bars, 50 μm. (**B**) Immunoblot analysis and quantification of histone butyrylation levels in the cortex of APP/PS1 mice and APPswe-expressing Neuro-2a cells. N = 4 per group. (**C**) Schematic overview of plasma and cerebrospinal fluid (CSF) sample collection from a clinical cohort and subsequent liquid chromatography-tandem mass spectrometry (LC-MS/MS) analysis of butyryl-CoA and butyrate. (**D**) Butyryl-CoA levels in plasma and CSF from patients with Alzheimer’s disease (AD) and non-AD controls. (**E**) Levels of short-chain fatty acids in plasma (top) and CSF (bottom) samples from patients with AD and non-AD controls. Circles and triangles represent data plotted against the left and right y-axes, respectively. (**F**) MS/MS spectra of representative histone peptides containing Kbu at H3K18 (**G**) Immunoblot analysis of the indicated histone butyrylation sites in the cortex of WT and APP/PS1 mice, n = 4 per group. (**H**) Representative immunofluorescence images of histone H3 lysine 18 butyrylation (H3K18bu) in cortical and hippocampal sections from WT and APP/PS1 mice. n = 6 per group. Scale bars, 50 μm. (**I**) Quantification of H3K18bu by immunofluorescence intensity in (H) using ImageJ. n = 6 per group. (**J**) Representative Integrative Genomics Viewer (IGV) tracks showing H3K18bu CUT&Tag signals (blue) and IgG controls (red) at the indicated genomic loci. (**K**) Kyoto Encyclopedia of Genes and Genomes (KEGG) pathway and Gene Ontology (GO) enrichment analyses of high-confidence H3K18bu peaks reproducibly identified across biological replicates.

### H3K18 butyrylation is selectively elevated and associated with AD-related chromatin landscapes

To identify histone butyrylation sites altered in AD, we performed unbiased profiling of histone Kbu in wild-type (WT) and APP/PS1 mouse brains using antibody-conjugated agarose bead enrichment followed by high-resolution LC-MS/MS. This analysis identified six histone lysine butyrylation sites (Figure 1F and Figure S2A-S2E). Among the six histone lysine butyrylation sites identified, H3K18bu, as independently confirmed with multiple H3K18bu-specific antibodies, showed the most pronounced increase in APP/PS1 mouse brains and APPswe-expressing cells (Figure 1G-1I and S1D-S1F). To further characterize the genome-wide occupancy of H3K18bu, we performed Cleavage Under Targets and Tagmentation (CUT&Tag) in APP/PS1 mouse brains (Figure 1J and S1H). Genomic distribution analysis showed that H3K18bu peaks were predominantly located in intergenic and intronic regions (Figure S1G). KEGG pathway analysis of peak-associated genes identified the AD pathway as a prominently enriched pathway, together with other neurodegeneration-related pathways. GO enrichment analysis further showed that peak-associated genes were enriched in biological processes related to neuroinflammation, oxidative stress, and synaptic function, further implicating H3K18bu in AD-relevant chromatin landscapes (Figure 1K). Together, these data identify H3K18bu as a selectively elevated histone butyrylation mark in AD and implicate it in disease-relevant chromatin landscapes.

### SIRT1 is the primary debutyrylase for H3K18bu

To enable precise therapeutic targeting of H3K18bu, we next sought to identify the enzyme responsible for its removal, which has not previously been defined. Emerging evidence indicates that enzymes conventionally classified as histone deacetylases (HDACs) and Sirtuins can also regulate diverse novel lysine acylations^16^ (Figure 2A). In particular, SIRT1, SIRT2, and SIRT3 have been reported to possess broad deacylase activities, including debutyrylation^16^, while HDAC11 has been shown to remove butyrylation from HSP90^25^. Guided by these findings, we systematically analyzed H3 affinity purification coupled with mass spectrometry (AP-MS) data^26^. This analysis identified 608 candidate H3-interacting proteins (Data S2), among which SIRT1, HDAC1, and HDAC2, representing the sirtuin and HDAC families, were prioritized as candidate H3K18bu debutyrylases (Figure 2B). We then used Protenix to model the interaction of an H3K18bu-containing peptide with SIRT1 in the presence of NAD^+^, and with HDAC1 or HDAC2 in the presence of Zn^2+^ (Figure 2C and S3A). All three predicted complexes showed high confidence (pLDDT > 92, ipTM > 0.95), supporting a plausible structural basis for their interaction with butyrylated substrates (Figure S3B). Notably, MM/GBSA-predicted binding free energy (ΔG_bind) ranked SIRT1 above HDAC1 and HDAC2, nominating it as the leading candidate for subsequent functional validation (Figure S3B).

**Figure 2.**
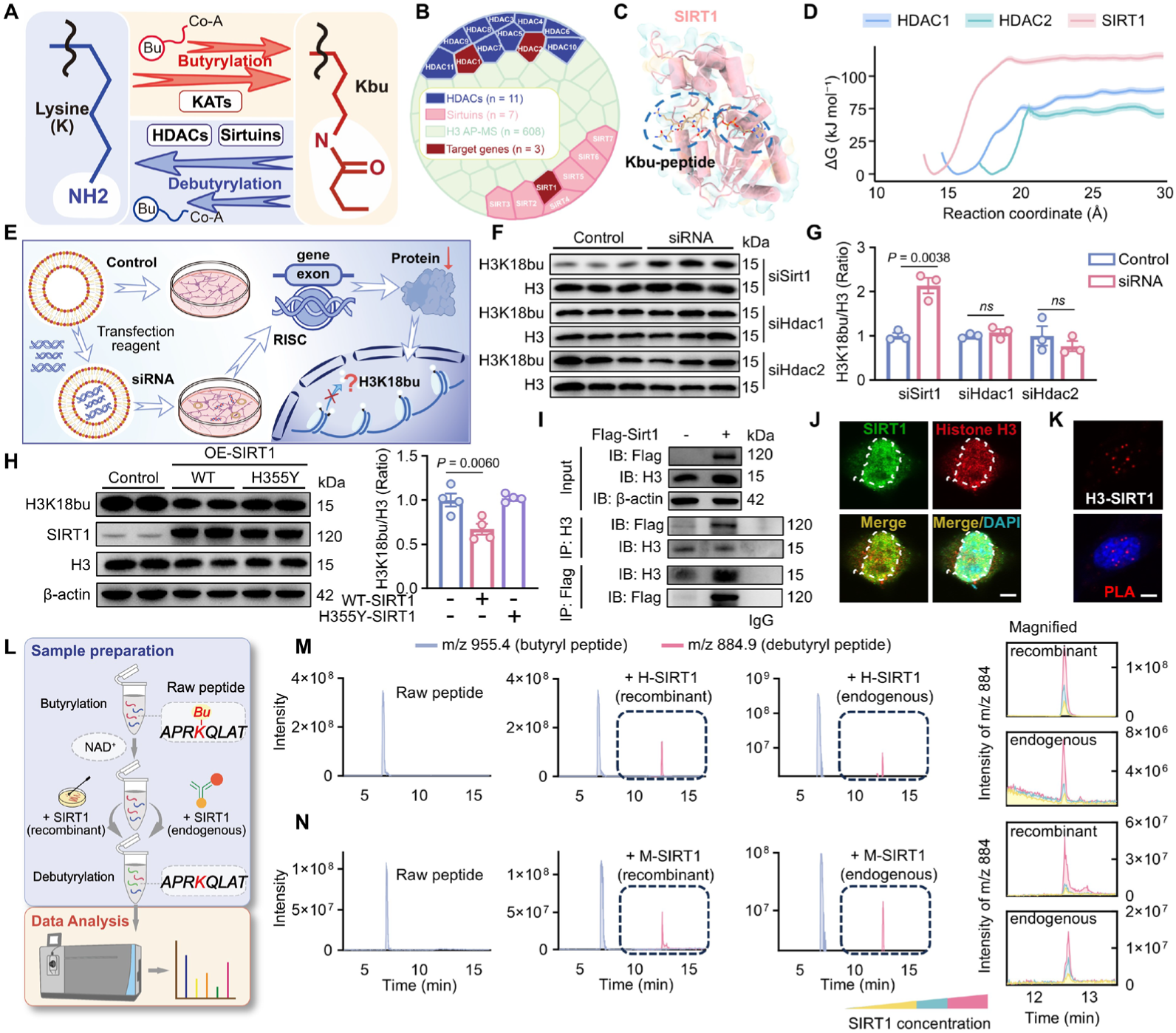
SIRT1 is the primary debutyrylase for H3K18bu. (**A**) Diagram illustrating the enzymatic writing and erasing of butyryl-lysine. (**B**) Venn diagram of the intersection of AP-Mass of H3 with the SIRT family and HDAC family. (**C**) Predicted binding conformation of SIRT1 to the H3K18bu short peptide using Protenix. (**D**) PMF profiles along the ligand dissociation reaction coordinate for HDAC1, HDAC2, and SIRT1. (**E**) Schematic illustrating the knockdown of deacetylases by siRNA to investigate their effects on H3K18bu levels. (**F**) Immunoblot analysis of H3K18bu in Neuro-2a cell lysates following 48 h treatment with siSirt1, siHdac1, or siHdac2. (**G**) Quantification of H3K18bu levels in (F) following treatment with siSirt1, siHdac1, or siHdac2. n = 3 per group. (**H**) Immunoblot analysis and quantification of H3K18bu in Neuro-2a cell lysates following 48 h overexpression of wild-type SIRT1 or the H355Y mutant. n = 4 per group. (**I**) Co-immunoprecipitation analysis of Flag-SIRT1 and H3 in Neuro-2a cells. (**J**) Immunofluorescence analysis showing co-localization of Flag-SIRT1 and H3. (**K**) Proximity ligation assay (PLA) demonstrating the spatial proximity between SIRT1 and H3. (**L**) Diagram illustrating the experimental workflow for *in vitro* validation of debutyrylation activity. (**M and N**) Mass spectrometry analysis of the debutyrylation of a synthetic H3K18bu peptide by recombinant or bead-bound endogenous SIRT1 from human (M) and mouse (N). Reactions were performed with increasing amounts of SIRT1 for 1 h.

Three independent 200-ns MD simulations were performed for each of the SIRT1, HDAC1, and HDAC2 complexes to evaluate candidate H3K18bu deacylases. RMSD analysis showed that the SIRT1 complex exhibited comparatively smaller structural fluctuations as assessed by this metric (Figure S3C). SIRT1 also had the most favorable MM/PBSA binding free energy (−72.86 ± 1.98 kcal/mol) (Figure S3D) and the deepest PMF free-energy well (89.3 kJ/mol) (Figure 2D). Together, these computational results supported prioritizing SIRT1 for experimental validation of H3K18bu deacylase activity.

We next performed knockdown of the three initial candidates and assessed H3K18bu levels to evaluate their potential debutyrylase activity toward H3K18bu (Figure 2E). Among them, only SIRT1 knockdown led to a marked increase in H3K18bu levels, identifying SIRT1 as a candidate H3K18bu debutyrylase (Figure 2F, 2G and S3E). Consistently, H3K18bu levels were reduced upon expression of wild-type SIRT1, but not the catalytically inactive H355Y mutant (Figure 2H). Moreover, treatment with the pan-sirtuin inhibitor NAM increased H3K18bu levels, further implicating sirtuins in this debutyrylation process (Figure S3F). To refine this observation within the sirtuin family, we individually knocked down SIRT2-7 and found that none reproduced the effect of SIRT1 depletion, identifying SIRT1 as the primary enzyme mediating H3K18 debutyrylation (Figure S3G).

Having identified SIRT1 as the leading candidate H3K18bu debutyrylase, we next sought to determine whether SIRT1 interacts with H3 and directly catalyzes H3K18 debutyrylation. Co-immunoprecipitation revealed an association between SIRT1 and histone H3, which was further supported by immunofluorescence co-localization and proximity ligation assay (PLA), indicating close spatial proximity between the two proteins (Figure 2I-K). To test whether SIRT1 directly removes the butyryl group from H3K18, we performed *in vitro* debutyrylation assays using a synthetic H3K18bu peptide as substrate (Figure 2L). Mass spectrometry showed that incubation with recombinant SIRT1 or bead-bound endogenous SIRT1 generated a debutyrylated peptide product in a dose-dependent manner, confirming the direct debutyrylation activity of SIRT1 toward H3K18bu (Figure 2M, 2N, and S3H). Together, these findings identify SIRT1 as the enzyme directly responsible for H3K18bu removal.

### AI-guided design and assembly of EpiDEC for targeted H3K18bu debutyrylation

Given the disease relevance of H3K18bu in AD, and the substantial off-target liabilities associated with direct activation of the broadly acting deacetylase SIRT1 by conventional small-molecule modulators, we sought to develop a strategy for selective H3K18bu-targeted debutyrylation. To this end, leveraging the intrinsic interaction between histones and DNA, we designed a bifunctional debutyrylation-targeting chimera, termed EpiDEC, to recruit SIRT1 to H3K18bu and thereby induce site-specific debutyrylation (Figure 3A). We further incorporated AI-guided sequence design to prioritize H3K18bu-associated sequences for subsequent experimental evaluation of binding and debutyrylation activity (Figure 3B).

**Figure 3.**
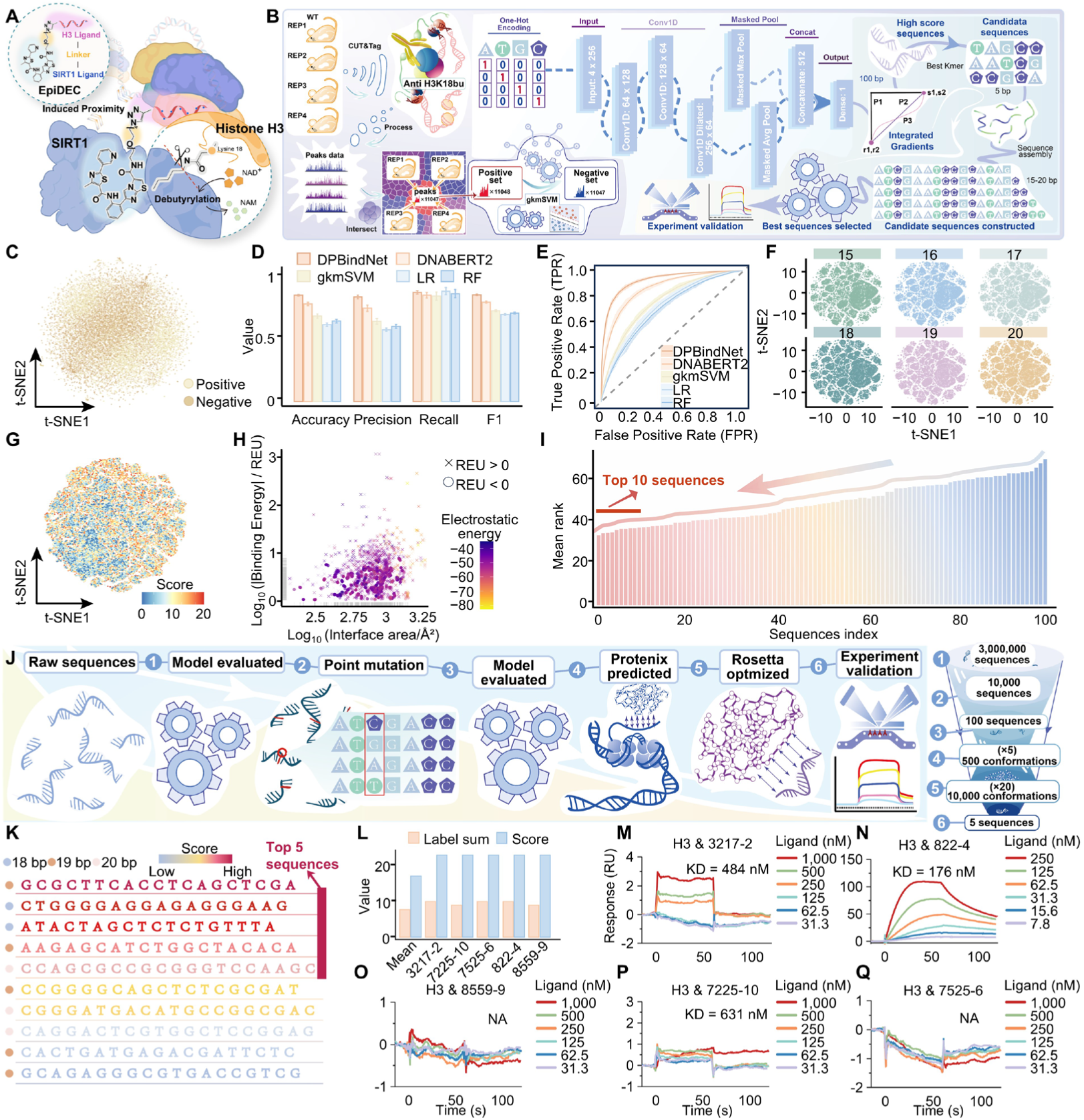
AI-guided design and assembly of EpiDEC for targeted H3K18bu debutyrylation. (**A**) Schematic illustration of the EpiDEC design. A bifunctional molecule links an H3-targeting nucleic acid ligand to a SIRT1-binding ligand to promote proximity-induced H3K18 debutyrylation. (**B**) Workflow of deep learning-based screening of nucleic acid ligands. (**C**) t-SNE plot showing the distribution of training sequences in feature space. (**D**) Bar plot comparing the performance on the holdout test sets of the DPBindNet and baseline methods (DNABERT2, gkmSVM, logistic regression (LR), and random forest (RF)) in classifying H3K18bu-associated sequences versus background sequences. (**E**) ROC curves of different models on the holdout test sets, demonstrating superior classification performance of the DPBindNet. (**F**) t-SNE plot showing the distribution of candidate sequences generated from high-frequency k-mer assembly. (**G**) t-SNE plot showing the distribution of sequences after random point mutations at one to five positions, along with their composite scores. (**H**) Scatter plot showing Rosetta-derived multi-parameter scoring of candidate sequences across multiple conformations, including dG_separated, dSASA_int, and fa_elec. (**I**) Ranking of candidate sequences based on integrated Rosetta multi-parameter scores (including dG_separated, dSASA_int, and fa_elec). (**J**) Schematic overview of the sequence screening and optimization pipeline. (**K**) Top 10 candidate sequences ranked by the integrated score and their nucleotide composition features. (**L**) The bar chart shows the score and number of models classifying the candidate sequence as positive (label_sum) levels of the top 5 sequences. (**M-Q**) SPR sensorgrams showing concentration-dependent binding of top 5 ranked DNA ligands to immobilized H3, including 3217-2 (M), 822-4 (N), 8559-9 (O), 7225-10 (P) and 7525-6 (Q), with equilibrium dissociation constant (KD) values determined.

To identify DNA sequence features associated with H3K18bu-enriched chromatin, we analyzed four biological replicates of CUT&Tag data using DiffBind and identified 11,128 unique consensus peaks (Figure S4A). Matched background sequences were generated at a 1:1 ratio using gkmSVM. After removal of sequences with overlapping genomic coordinates, 22,095 non-overlapping sequences distributed across multiple chromosomes were retained for model development (Figure 3C and Figure S4B-D). To minimize potential data leakage, we adopted a repeated random chromosome holdout splitting strategy, in which the dataset was partitioned into development and holdout test sets at a ratio of 8:2, and the development set was further divided into training and validation sets at a ratio of 8:2. On the basis of chromosome indices, ten completely independent training, validation and holdout test sets were constructed (Figure S4E). We then developed DPBindNet (DNA-Protein Binding Network), a three-layer one-dimensional convolutional neural network (1D-CNN), to distinguish H3K18bu-associated DNA sequences from background sequences (Figure 3B). Following iterative training and optimization, DPBindNet showed consistent performance in H3K18bu-associated sequence classification across the ten independent holdout test sets, achieving an accuracy of 0.8515 ± 0.0069, precision of 0.8370 ± 0.0154, recall of 0.8738 ± 0.0137, F1-score of 0.8548 ± 0.0059 and ROC-AUC of 0.9258 ± 0.0042. Notably, DPBindNet outperformed several established methods, including DNABERT2, gkmSVM, random forest and logistic regression (Figure 3D, 3E, and S4F).

After training DPBindNet, we used the Integrated Gradients (IG) to extract sequence features contributing to H3K18bu-associated sequence classification. This analysis identified high-importance k-mers, from which the 100 most frequent were combinatorially assembled to generate 3,000,000 candidate sequences of 15-20 nucleotides, thereby substantially expanding the candidate sequence space (Figure S4G). By integrating predicted H3K18bu-associated class probabilities with IG attribution scores, we derived a composite score for each candidate (Figure 3F and S4H). Sequences assembled from high-frequency k-mers exhibited significantly higher composite scores than those derived from low-frequency k-mers. By contrast, sequence length within the 15-20 nt range showed no significant association with composite score (Figure S4H, S4I).

From the 3,000,000 candidates generated, we selected the 10,000 sequences with the highest composite scores and further expanded this pool by introducing random point mutations at 1-5 positions, resulting in an additional 100,000 mutated sequences (Figure 3G). The top 100 sequences were then subjected to structure-based prioritization using Protenix-predicted complex models with an H3 N-terminal peptide bearing K18bu, followed by Rosetta refinement and scoring (Figure 3H). This multistep ranking strategy prioritized five candidate sequences for experimental binding assays using an H3 N-terminal peptide bearing K18bu (Figure 3I-L and S4J-S4L). Surface plasmon resonance (SPR) analysis showed that 822-4 exhibited the highest binding affinity among the five candidates tested (Figure 3M-3Q and S4M-S4R).

To construct the SIRT1-recruiting arm of EpiDEC, we selected SRT2104, a selective SIRT1 agonist^27^, and confirmed its high-affinity binding to SIRT1 by SPR, yielding a dissociation constant (KD) of 3.08 nM (Figure 4A, 4B, and S5A-S5E). We then incorporated 822-4 as the H3-targeting ligand. A chemically stabilized 822-4 strand derivative bearing 2’-0-(2-methoxyethy)(2’-MOE), together with a 3’-terminal alkyne, was conjugated to SRT2104 through a polyethylene glycol (PEG) linker by click chemistry to generate the bifunctional molecule EpiDEC (Figure 4C). Biophysical analyses showed that EpiDEC bound histone H3 with reproducible affinity in SPR and MST assays (Figure 4D, 4E, S5F, and S5G). EpiDEC also bound SIRT1 with reproducible affinity, as independently validated by SPR and MST (Figure 4F, 4G, and S5H-S5M). Together, these findings support the successful assembly of a bifunctional molecule capable of engaging both histone H3 and SIRT1.

**Figure 4.**
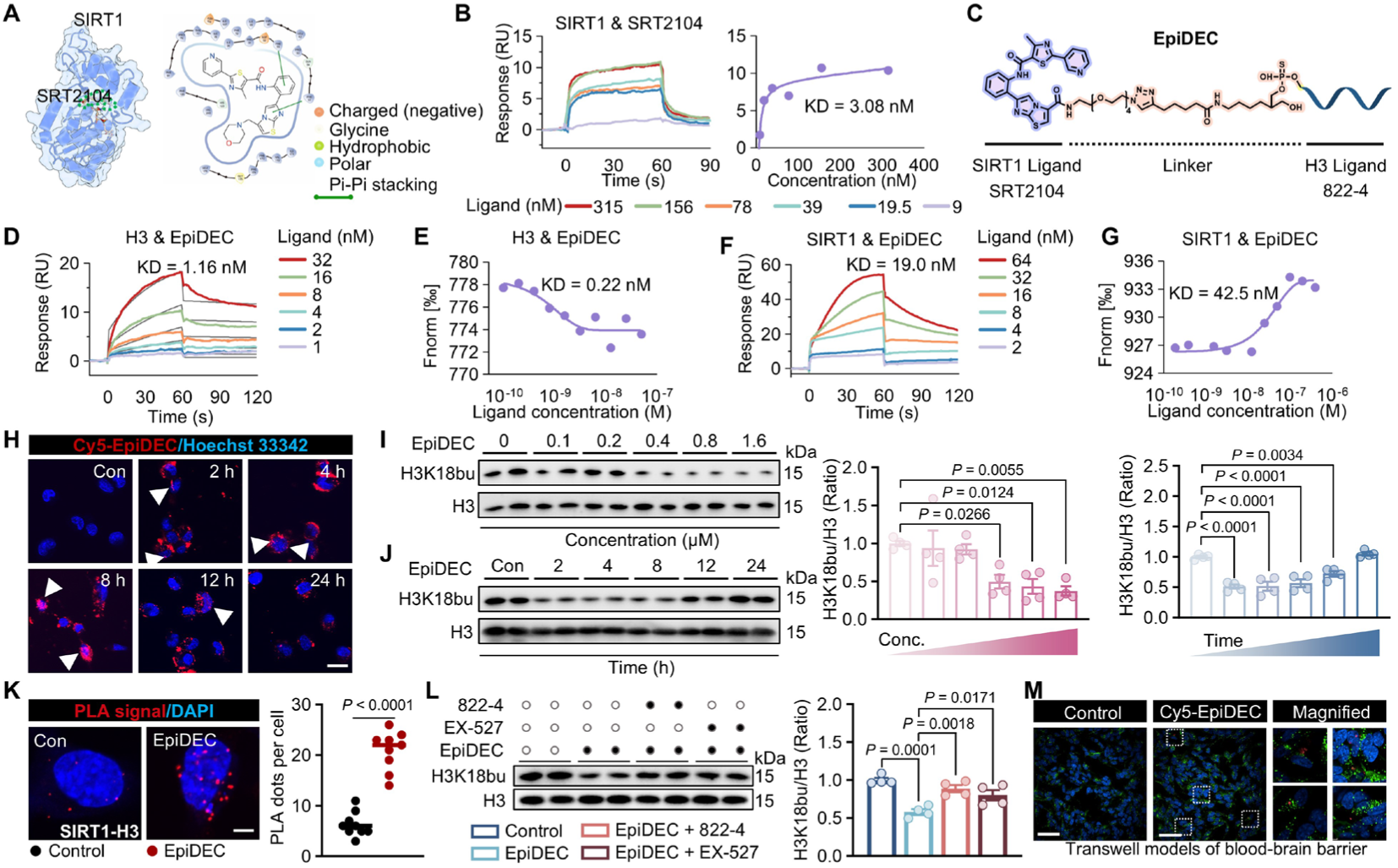
EpiDEC induces dose- and time-dependent H3K18 debutyrylation in a SIRT1-dependent and proximity-driven manner. (**A**) Structural model of SIRT1 bound to SRT2104 and corresponding interaction map showing key contacts. (**B**) SPR sensorgrams showing concentration-dependent binding of SRT2104 to immobilized SIRT1, with equilibrium dissociation constant (KD) values determined. (**C**) Chemical structure of EpiDEC for targeted removal of H3K18 butyrylation. (**D and F**) SPR sensorgrams showing concentration-dependent binding of EpiDEC to immobilized H3 (D) and SIRT1 (F), with equilibrium dissociation constant (KD) values determined. (**E and G**) MST measurement of the binding affinity of EpiDEC to H3 (E) and SIRT1 (G). (**H**) Fluorescence microscopy showing nuclear localization of Cy5-EpiDEC at different time points following treatment. Scale bars, 10 μm. (**I and J**) Immunoblot analysis and quantification showing dose-dependent (I) and time-dependent (J) H3K18 debutyrylation induced by EpiDEC in Neuro-2a cells. n = 4 per group. (**K**) Proximity ligation assay (PLA) analysis of SIRT1-H3 proximity in Neuro-2a cells, with quantification of PLA puncta per cell. (**L**) Immunoblot analysis and quantification of H3K18bu in Neuro-2a cells treated with vehicle, EpiDEC, EpiDEC in the presence of SIRT1 inhibitor EX-527, or EpiDEC in the presence of H3 ligand 822-4. n = 4 per group. (**M**) Transwell blood-brain barrier model showing the passage of Cy5-EpiDEC across the barrier.

### EpiDEC induces SIRT1-dependent H3K18 debutyrylation and ameliorates AD-related cellular phenotypes

To evaluate the cellular uptake and intracellular distribution of EpiDEC, we conjugated the molecule to a Cy5 fluorophore and co-stained cells with Hoechst 33342. Fluorescence imaging showed that Cy5-EpiDEC was detectable in the nucleus as early as 2 h after treatment, indicating rapid cellular uptake and nuclear accumulation. Nuclear signal increased over time and reached a maximum at 8 h (Figure 4H). Having established its nuclear localization, we next examined the intracellular debutyrylation activity of EpiDEC. EpiDEC reduced H3K18bu levels in a dose-dependent manner, with an apparent IC50 of 0.32 μM (Figure 4I). Time-course analysis further revealed that EpiDEC-induced H3K18 debutyrylation was evident as early as 2 h, with H3K18bu levels gradually recovering toward baseline by 24 h (Figure 4J). This transient effect was consistent with the observed temporal changes in EpiDEC nuclear accumulation (Figure 4H).

PLA analysis further showed that EpiDEC increased the SIRT1-H3 proximity in cells (Figure 4K). At matched concentration and exposure time, EpiDEC displayed greater efficacy in reducing H3K18bu than the SIRT1 agonist SRT2104 (Figure S6A). In addition, EpiDEC did not alter SIRT1 protein abundance and, unlike SRT2104, did not produce a detectable reduction in histone acetylation under the tested conditions (Figure S6A). To further validate this proximity-dependent mechanism, we performed competition and inhibition assays. Pre-occupancy of histone H3 with the targeting ligand 822-4 abolished EpiDEC-induced H3K18 debutyrylation (Figure 4L). Similarly, pharmacological inhibition of SIRT1 with EX-527 blocked the effect of EpiDEC, indicating that both H3 engagement and SIRT1 activity are required for its function (Figure 4L). Together, these findings support a mechanism in which EpiDEC lowers H3K18bu through proximity-driven recruitment of SIRT1 to histone H3.

To further assess the therapeutic potential of EpiDEC, we first evaluated its delivery and target engagement in AD-relevant cellular models. EpiDEC was formulated with a cell-penetrating peptide (CPP) for cellular administration (Figure S6B) and showed no detectable cytotoxicity across the tested concentration range in Neuro-2a and SH-SY5Y cells (Figure S6C and S6D). In APPswe-expressing Neuro-2a and SH-SY5Y cells, EpiDEC reduced H3K18bu levels, indicating effective target engagement in disease-relevant cellular contexts (Figure S6E). Moreover, Cy5-labelled EpiDEC crossed the endothelial layer in a Transwell-based in vitro blood-brain barrier model and was detected in neurons in the lower chamber, supporting its potential for brain delivery (Figure 4M). These findings provided the rationale for further evaluating the effects of EpiDEC on AD-related phenotypes in cells and in APP/PS1 mice.

Having established the cellular delivery and pharmacodynamic effects of EpiDEC, we next evaluated its effects on cellular readouts of inflammation, oxidative stress, and synaptic function. EpiDEC significantly reduced the protein abundance of Aβ, TNF-α and IL-1β (Figure S6, F and G), as well as the mRNA levels of *Il1b*, *Cxcl15*, and *Tnf* (Figure S6H), consistent with attenuation of inflammatory responses. EpiDEC also decreased ROS levels (Figure S6I) and increased the expression of antioxidant markers, including *Ppargc1a*, *Mgst1*, and *Nqo1* (Figure S6J), indicating an improved oxidative stress state. In addition, EpiDEC increased PSD95 expression at both the protein (Figure S6K) and mRNA (Figure S6L) levels, consistent with improved synaptic integrity in disease-relevant cellular contexts. Notably, these cellular effects were accompanied by selective reduction of H3K18bu, with no detectable changes in other examined histone modifications or representative SIRT1-regulated substrates (Figure S6M-S6P).

### Ultralow-dose subcutaneous EpiDEC ameliorates AD-related pathology and cognitive decline

To comprehensively assess the anti-AD effects of EpiDEC, we administered EpiDEC subcutaneously to APP/PS1 mice at 2 nmol per mouse, twice per week for 40 days (Figure 5A). Throughout the treatment period, EpiDEC did not cause significant body weight loss or alter serum ALT, AST, creatinine, or triglyceride levels (Figure S7A-S7D), suggesting favorable tolerability. Importantly, EpiDEC significantly reduced H3K18bu levels in the cortex and hippocampus of treated mice (Figure 5B), without detectably affecting other reported SIRT1-regulated modifications at H3K18, other histone modifications at this residue, butyrylation at other histone sites, acetylation of representative non-histone SIRT1 substrates, or global acetylation (Figure S7E-S7J), consistent with limited detectable off-target effects.

**Figure 5.**
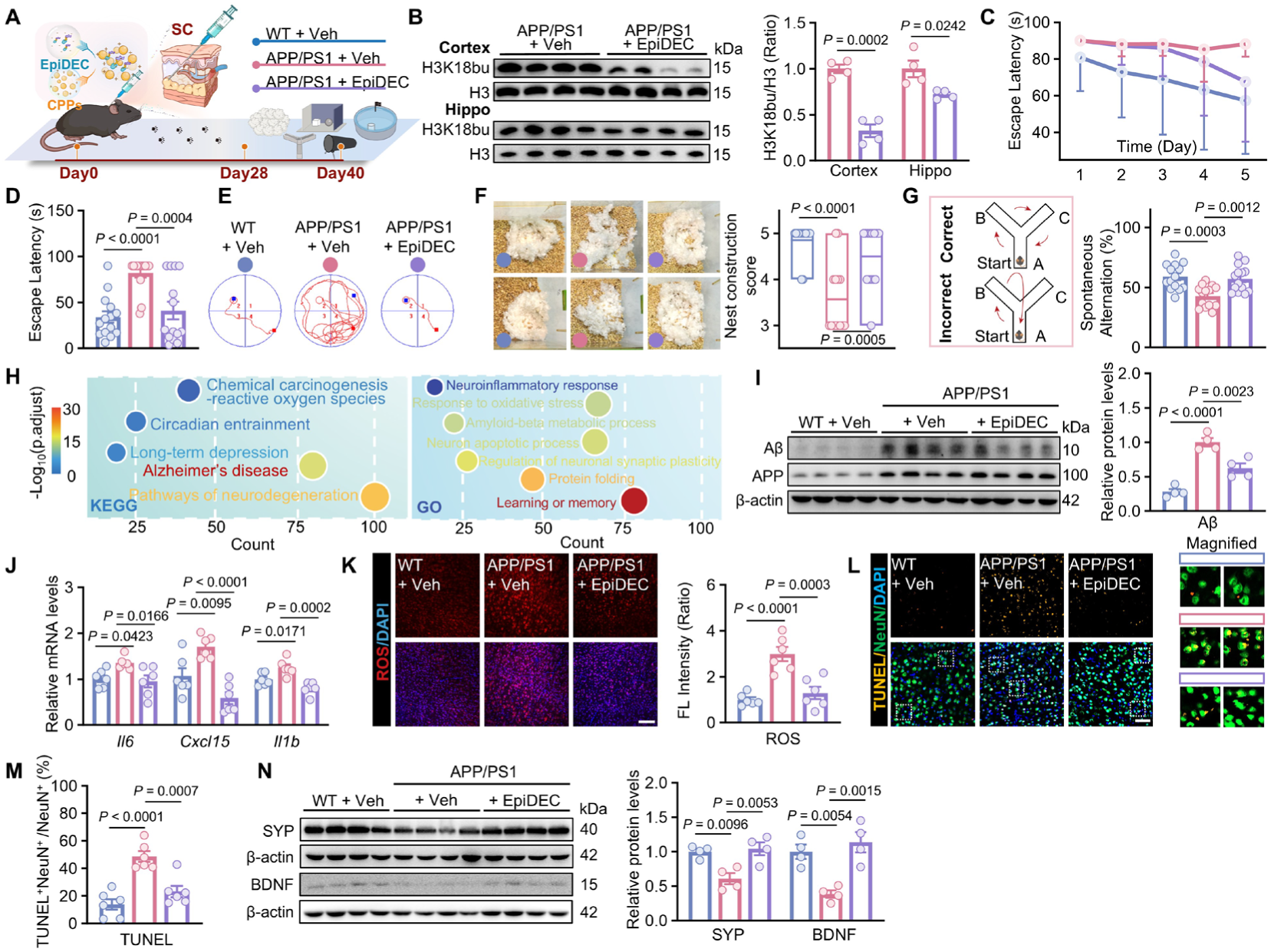
EpiDEC selectively reduces H3K18bu and improves cognitive performance in APP/PS1 mice. (**A**) Experimental scheme for EpiDEC administration and behavioral assessment in APP/PS1 mice. (**B**) Immunoblot analysis and quantification showing EpiDEC-induced H3K18 debutyrylation in the cortex and hippocampus of APP/PS1 mice. n = 4 per group. (**C-E**) Morris water maze test. Escape latency during the training phase (C) and probe test (D), and representative swimming trajectories of the three groups (E). (**F**) Representative images of nest-building behavior and corresponding nest scores. (**G**) Schematic of the Y-maze test and quantification of spontaneous alternation. n = 14 mice per group for behavioral experiments. (**H**) KEGG and GO enrichment analysis of differentially expressed genes in the brains of APP/PS1 mice following EpiDEC treatment. (**I**) Immunoblot analysis and quantification of Aβ and APP in the cortex across three groups. n = 4 per group. (**J**) qPCR analysis of mRNA levels of inflammatory genes *Il6*, *Cxcl15* and *Il1b* in the cortex. n = 6 per group. (**K**) Representative DHE staining images and quantification of ROS levels in the cortex. n = 6 per group. Scale bars, 50 μm. (**L** and **M**) Representative immunofluorescence images of TUNEL and NeuN co-staining, with quantification of TUNEL⁺NeuN⁺ neurons as a percentage of total NeuN-positive neurons. n = 6 per group. Scale bars, 25 μm. (**N**) Immunoblot analysis and quantification of Synaptophysin (SYP) and BDNF in the cortex across three groups. n = 4 per group.

Having established *in vivo* target engagement and limited detectable off-target effects of EpiDEC, we next examined its effects on cognitive function using several behavioral assays. In the Morris water maze, EpiDEC-treated APP/PS1 mice began to show improved performance from day 4 of training, with reduced escape latency relative to vehicle-treated APP/PS1 mice, and this benefit was maintained in the subsequent probe trial (Figure 5C). During the probe test on day 6, EpiDEC-treated mice exhibited a shorter escape latency, spent more time in the target quadrant, and covered a greater distance within the target quadrant (Figure 5D, 5E, and S7K). Additional behavioral tests supported these findings. In the nest building test, EpiDEC-treated mice used more nesting material and constructed more complete nests (Figure 5F). Likewise, EpiDEC-treated mice showed increased spontaneous alternation in the Y-maze, greater exploration of the novel object, and increased digging activity (Figure 5G, S7L, and S7M), consistent with improvements in working memory, recognition memory, and motivation. Together, these behavioral data indicate that EpiDEC improves multiple domains of cognitive and exploratory behavior in APP/PS1 mice.

### EpiDEC reverses AD-associated molecular and pathological processes

To further explore the mechanisms underlying effects of EpiDEC on cognitive deficits and memory impairment, we performed RNA sequencing on brain tissue from vehicle- and EpiDEC-treated APP/PS1 mice. Principal component analysis (PCA) revealed clear differentiation between the EpiDEC-treated group and the APP model group, highlighting distinct gene expression profiles (Figure S8A). EpiDEC treatment induced substantial transcriptional remodeling, as reflected by the identification of numerous differentially expressed genes (DEGs) (Figure S8B and Data S3). Gene ontology (GO) analysis further showed that these DEGs were significantly enriched in pathways related to neuroinflammation, amyloid-beta metabolism, oxidative stress, neuronal apoptosis and synaptic plasticity (Figure 5H). Consistent with the transcriptomic changes implicating amyloid-beta-related processes, we next examined Aβ pathology. Immunoblotting and Thioflavin S staining showed that EpiDEC reduced Aβ levels in APP/PS1 mice without altering APP expression (Figure 5I, S8D, and S8E).

To further define the molecular changes associated with EpiDEC treatment *in vivo*, we performed snATAC-seq to assess treatment-induced alterations in chromatin accessibility (Figure S9A-S9C). Based on marker gene activity, we identified five major cell populations and 151,335 accessible chromatin regions (Figure S9D-S9G). Inferred gene activity further showed that neurons harbored the largest set of differentially accessible genes (DAGs) following EpiDEC treatment (Figure S9H-S9J and Data S4), indicating pronounced remodeling of the neuronal chromatin landscape, accompanied by an overall reduction in inferred gene activity. Further transcription factor prediction and integrative analysis of DAGs identified 84 high-confidence candidate regulators enriched in biological processes related to inflammation, oxidative stress and neuronal apoptosis (Figure S9K, S9L and Data S5). Consistent with these chromatin-level changes, single-cell transcriptomic analysis further showed that EpiDEC attenuated transcriptional programs associated with inflammation, oxidative stress and neuronal apoptosis (Figure S10).

We next assessed inflammatory changes in APP/PS1 mice. EpiDEC reduced the mRNA levels of *Il6*, *Cxcl15* and *Il1b* (Figure 5J), decreased NLRP3 and IL-1β protein abundance (Figure S8, F and G), and lowered IL-1β levels measured by ELISA (Figure S8H), consistent with attenuation of neuroinflammatory responses. EpiDEC also mitigated oxidative stress, as evidenced by reduced ROS levels (Figure 5K and S8I) and increased expression of the antioxidant genes *Nqo1*, *Mgst1* and *Hmox1* (Figure S8J and S8K). Consistent with reduced oxidative stress, TUNEL-NeuN co-staining revealed fewer apoptotic neurons in EpiDEC-treated APP/PS1 mice (Figure 5L and M). In parallel, EpiDEC increased SYP and BDNF protein abundance (Figure 5N and S8N), together with elevated expression of *Syp, Bdnf, Camk2b*, *Gdnf* and *Dlg4* mRNA (Figure S8L and S8M), consistent with improved synaptic function and neuroprotection. Together, these findings indicate that EpiDEC attenuates multiple AD-relevant pathological processes in APP/PS1 mice.

## Discussion

Here, we establish EpiDEC as a platform for selective *in vivo* rewriting of a disease-associated histone modification state. This therapeutic concept is grounded in a clinically relevant biochemical signature of AD, as large patient cohorts showed reduced butyrate and butyryl-CoA, whereas disease models exhibited elevated histone butyrylation and increased H3K18 butyrylation, indicating disruption of butyrylation homeostasis. By recruiting SIRT1 to histone H3, EpiDEC enables selective H3K18 debutyrylation rather than broad perturbation of the cellular acylation machinery. Functionally, this nucleic-acid-based chimera not only achieved target engagement and phenotypic rescue in disease-relevant cellular models but also retained robust *in vivo* efficacy after low-dose subcutaneous administration at only 2 nmol per mouse, reducing amyloid burden, neuroinflammatory and oxidative-stress responses, synaptic dysfunction, and cognitive deficits in APP/PS1 mice. Together, these findings position EpiDEC not merely as a candidate molecule, but as a mechanistically defined therapeutic modality with favorable developability characteristics in AD.

The conceptual advance of this work lies in shifting the point of intervention from the regulatory enzyme alone to the disease-associated modification state itself. Most PTM-directed therapeutic strategies still rely on broad modulation of writers, erasers, or readers, a logic that often compromises substrate and site selectivity. In contrast, EpiDEC exploits proximity-guided recruitment to impose selectivity on an otherwise pleiotropic enzyme. Although SIRT1 participates in diverse acylation-related processes, EpiDEC reduced H3K18bu without detectably altering other reported SIRT1-regulated modifications at H3K18 or global histone acetylation under the conditions tested. In this sense, EpiDEC provides a pharmacological route to editing a defined disease-associated chromatin state rather than globally perturbing its enzymatic regulators.

This platform has implications beyond H3K18 butyrylation and beyond AD. The H3-binding element of EpiDEC was identified through an AI-guided sequence prioritization workflow followed by experimental binding validation. The model classified H3K18bu-associated chromatin sequences against background sequences, whereas direct binding was established through biophysical assays. This workflow illustrates how chromatin profiling can inform candidate sequence selection for subsequent ligand development. More broadly, this study illustrates how clinical signatures, PTM biology, AI-guided ligand design, and chemical proximity engineering can be integrated into a unified strategy for therapeutic development. In this sense, EpiDEC is not only a candidate therapeutic for AD, but also a proof of concept for a broader class of precision medicines targeting disease-associated PTM states. Such a framework may be extendable to other histone acylation marks and, more generally, to PTM classes in which functional selectivity has been difficult to achieve through direct enzyme modulation alone.

Our findings establish EpiDEC as a promising therapeutic modality for AD and support the broader translational potential of precision PTM-state intervention. Its nucleic-acid-based architecture, selective mode of action, and robust efficacy after low-dose subcutaneous administration together suggest favorable developability and provide a strong rationale for further translational development.

Several challenges will nevertheless need to be addressed as this strategy advances toward clinical translation. One limitation concerns the computational framework underlying DPBindNet-guided oligonucleotide design. The DPBindNet was trained on H3K18bu CUT&Tag peaks, which reveal associations between DNA sequences and H3K18bu enrichment, not direct recognition by the oligonucleotide ligand. Although structural scoring and SPR supported candidate prioritization and H3 binding, the training labels and sequence-selection strategy require further validation.

Another major limitation lies in the pharmacokinetic evaluation of EpiDEC. Owing to its nucleic-acid nature and bifunctional conjugated architecture, EpiDEC poses analytical challenges for pharmacokinetic characterization that are distinct from, and more complex than, those encountered with conventional small-molecule assays^28,29^. Available analytical platforms remain limited in their ability to comprehensively quantify the intact parent, closely related metabolites, and tissue biodistribution of such emerging modalities *in vivo*^30–32^. In addition, the primary activity of EpiDEC on PTMs limits the applicability of conventional methods used to monitor drug efficacy, as these approaches are typically based on measuring target degradation^33–36^. Despite these challenges, the strong efficacy, selectivity, and modularity of EpiDEC suggest that targeted rewriting of disease-associated PTM states may become a clinically tractable therapeutic strategy in AD and, more broadly, a generalizable framework for precision drug design across disease settings.

## Supporting information

https://doi.org/10.6084/m9.figshare.35239639

## Methods

### Human plasma and cerebrospinal fluid (CSF) samples

Human plasma and CSF samples were collected from participants at The First Affiliated Hospital of the University of Science and Technology of China and The First Affiliated Hospital of Soochow University. The study was approved by the respective institutional ethics committees of the two hospitals (approval nos. 2023KY117 and 2025143), and all procedures involving human samples were performed in accordance with the approved protocols. Demographic and clinical characteristics of the participants are provided in Data S1. Peripheral blood samples were processed immediately after collection by centrifugation at 4,000 rpm for 10 min to isolate plasma. CSF samples were obtained by lumbar puncture following standard clinical procedures and were promptly centrifuged at 1,000g for 10 min to remove cells and debris. Plasma and CSF supernatants were then aliquoted and stored at - 80 °C until analysis.

### Animals and ethics statement

All animal experiments were approved by the Animal Care and Use Committee of China Pharmaceutical University (ethics number: YSL-202506101). C57BL/6J and APP/PS1 mice (male, 5 months old) were purchased from Hangzhou Ziyuan Experimental Animal Technology Company. The mice were housed individually in ventilated cages under specific pathogen-free conditions with a 12 h light/dark cycle, and they had free access to food and water prior to the experiments. For treatment, EpiDEC was complexed with TAT at a molar ratio of 1:10 in saline. The treatment group received subcutaneous injections of the EpiDEC–TAT complex (2 nmol EpiDEC per injection in a total volume of 200 μL) twice weekly for 40 days. The control APP/PS1 mice and C57BL/6J mice received an equivalent volume (200 μL) of TAT solution containing 20 nmol TAT per injection, following the same administration schedule. All animal experiments were conducted in accordance with relevant ethical regulations and institutional guidelines for animal care and use.

### Cell culture and treatments

Neuro-2a and SH-SY5Y cells were cultured in Dulbecco’s Modified Eagle Medium (DMEM, Thermo Fisher Scientific, C11995500BT) supplemented with 10% fetal bovine serum (FBS, Thermo Fisher Scientific, 10099141) and 1% penicillin/streptomycin (Thermo Fisher Scientific, 15140122) at 37°C with 5% CO_2_. All cell lines were routinely tested for mycoplasma contamination using PCR-based detection and were confirmed to be negative.

WT-SIRT1 and H355Y-SIRT1 plasmids were purchased from Shanghai Genechem Co., Ltd. The sequences of all siRNAs, including those targeting SIRT1-SIRT7, HDAC1, and HDAC2, are provided in Table S1. Transient transfections were performed using Lipofectamine™ 3000 (Invitrogen, L3000008) in serum-free Opti-MEM (Thermo Fisher Scientific, 31985070), according to the manufacturer’s instructions. Total RNA was collected 24 h after transfection, whereas proteins were harvested at 48 h for functional assays and evaluation of knockdown efficiency.

For Neuro-2a cells, separate small molecule compound treatments were performed as follows: cells were treated with 10 mM, 20 mM, or 50 mM nicotinamide (NAM, Beyotime, S1761) for 24 h; exposed to 2 μM EX-527 (MCE, HY-15452) for 12 h; or treated with 0.8 μM SRT2104 for 8 h. For macromolecule compounds, EpiDEC and the H3 ligand 822-4, both were diluted in Opti-MEM and mixed at a 1:10 ratio with TAT peptide. The mixture was incubated at room temperature for 30 minutes to allow complex formation before being added to the cells. The APP lentivirus overexpression model was established as previously described^37^.

### RNA isolation and quantitative real-time PCR

Total RNA was isolated from mouse tissues and cells using RNA isolater Total RNA Extraction Reagent (Vazyme, R401-01) and reverse-transcribed with HiScript II Reverse Transcriptase (Vazyme, R323-01) on a GeneExplorer system (BIOER). Quantitative PCR was performed on a CFX Opus 384 (Bio-Rad) using SYBR Green PCR Master Mix (Vazyme, Q311-02) with an initial denaturation at 95 °C for 10 min, followed by 35 cycles of 95 °C for 15 s, 60 °C for 30 s and 72 °C for 30 s. Relative expression was determined by the 2^−ΔΔCt method after normalization to an endogenous control. Primer sequences are listed in Table S2.

### Immunoblotting and Immunofluorescence

Immunofluorescence staining and immunoblotting were performed as previously described^38^. The antibodies used in this section are listed in Table S3.

### Histone extraction

Histones were extracted using a previously described method with minor modifications^39^. Briefly, cells were harvested, washed with ice-cold PBS, while tissue samples were homogenized in lysis buffer. Following cell lysis, nuclei were collected by centrifugation and incubated with 0.4 N H_2_SO_4_ overnight at 4°C. The samples were then centrifuged, and histones in the supernatants were precipitated with trichloroacetic acid (TCA). The resulting histone pellets were washed with ice-cold acetone, dissolved in deionized water, and subsequently used for immunoblotting.

### Extraction and derivatization of short-chain fatty acids (SCFAs) and extraction of butyryl-CoA

Approximately 20 mg of mouse brain tissue was homogenized in PBS and centrifuged at 10,000 rpm for 10 min, and the supernatant was collected. Plasma, CSF, or brain homogenate (25 µL) was mixed with 125 µL acetonitrile containing internal standard, vortexed, diluted with 75 µL water, and centrifuged. 50 µL of supernatant was reacted with 25 µL 200 mM 3-NPH (Aladdin, N708987) and 25 µL 120 mM EDC·HCl (Aladdin, E106172) in 6% pyridine (Aladdin, P111513) at 37°C for 30 min. The reaction was diluted with an equal volume of 10% acetonitrile, centrifuged, and the supernatant transferred to vials for analysis.

A 100 µL sample of plasma, CSF, or brain tissue homogenate was mixed with 4 volumes of precooled precipitation reagent (acetonitrile:methanol = 4:1) containing the internal standard. The mixture was then centrifuged at 20,000 g for 15 minutes at 4°C, and the supernatant was collected. After vacuum centrifugation to concentrate the supernatant, it was dissolved in 100 µL of methanol. The solution was subjected to high-speed centrifugation, and the supernatant was transferred into a sample vial for subsequent mass spectrometry analysis.

### Quantification of SCFAs and butyryl-CoA by Liquid Chromatography-Tandem Mass Spectrometry (LC-MS/MS)

An ACQUITY UPLC HSS T3 column (1.8 μm, 2.1 mm × 100 mm, Waters) was used for the separation of analytes. The column was maintained at a constant temperature of 40°C. Mobile phase A consisted of water with 0.1% formic acid, and mobile phase B was acetonitrile. A gradient elution method was applied with a flow rate of 0.3 mL/min, as follows: 0-1 min, 2% B; 1-3 min, 2% to 95% B; 3-5 min, 95% B; 5-5.2 min, 95% to 2% B; and re-equilibration at 2% B for the remaining time until 7 min. A 1 μL injection volume was used. Mass spectrometric analysis was performed using a SCIEX QTRAP 5500, operating in positive electrospray ionization (ESI+) mode. The following parameters were applied: curtain gas at 35, ionspray voltage set to 5500 V, ion source temperature at 550°C, and both ion source gases 1 and 2 set to 55. The declustering potential (DP) was set to 55 V, and the collision energy (CE) was 28 V. Multiple reaction monitoring (MRM) mode was used for analyte detection, with the ion transition of 838→331 monitored for butyryl-CoA.

A different UPLC method was employed for the separation of SCFAs. The separation was performed using an ACQUITY UPLC HSS T3 column (1.8 μm, 2.1 mm × 100 mm, Waters). The column temperature was maintained at a stable 40°C throughout the analysis. The mobile phase consisted of phase A, which was aqueous with 5 mM ammonium formate in water, and phase B, which was acetonitrile. The gradient program was as follows: 0-1 min, 10% B; 1-4.8 min, 10% to 95% B; 4.8-6 min, 95% B; 6-6.1 min, 95% to 10% B; with re-equilibration at 10% B until 8 min. The flow rate was set to 0.3 mL/min, and the injection volume was 1 μL. For mass spectrometry analysis, a SCIEX QTRAP 5500 was used, operating in negative electrospray ionization (ESI-) mode. The following instrument parameters were applied: curtain gas pressure at 35, ionspray voltage at -4500 V, ion source temperature at 550°C, and ion source gases 1 and 2 both set to 55. The DP was optimized to -151 V, and the CE was set as follows: for acetate, 19 V; for propionate, 25 V; and for butyrate, 28 V. The MRM mode was used to detect the target analytes, with the following ion transitions monitored: acetate, 194→152; propionate, 208→137; butyrate, 222→137.

### Immunoaffinity enrichment and identification of lysine butyrylation by LC-MS/MS

Brain tissue was homogenized in 9 M urea lysis buffer and centrifuged at 14,000 g for 15 minutes to collect the supernatant. After BCA quantification, 5 mg of protein was reduced with 10 mM DTT at 35°C for 1.5 hours. Alkylation was performed by adding 20 mM IAM and incubating in the dark for 45 minutes. Proteins were then digested overnight at 37°C with mass spectrometry-grade trypsin (protein:trypsin = 1:100, Promega, V5111). The peptides were desalted using a SepPak C18 column (Waters, WAT054945) and dried under vacuum. The peptides were resuspended in NETN buffer (50 mM Tris-HCl, pH 8.0, 100 mM NaCl, 1 mM EDTA, 0.5% Nonidet P-40) and incubated overnight at 4°C with pre-washed anti-butyrylated pan-antibody-conjugated resin (PTM Biolabs, PTM-302). The enriched agarose beads were washed three times with NETN buffer, ETN buffer (50 mM Tris-HCl, pH 8.0, 100 mM NaCl, 1 mM EDTA), and liquid chromatography-grade water. The enriched peptides were eluted three times with 1% trifluoroacetic acid.

Desalted peptides were further purified using MonoSpin C18 (GL Sciences, 5010-21701) and analyzed by Nano HPLC-MS/MS. The samples were reconstituted in 0.1% formic acid and injected into a nano-LC system (EASY-nLC™ 1200, Thermo Fisher). Solvent A consisted of water with 0.1% formic acid, and solvent B was acetonitrile with 0.1% formic acid. Peptides were separated at a flow rate of 300 nL/min on a C18 column (AcclaimPepMap® RSLC, 75 μm × 15 cm, 3 μm, 100 Å, Thermo Fisher) and analyzed using an Orbitrap Eclipse Tribrid mass spectrometer. The spray voltage was set to 2.0 kV, and the ion transfer tube temperature was 320°C.Data-dependent acquisition was performed with dynamic exclusion and an optimized FAIMS CV (compensation voltage) to collect the most intense parent ions. The acquisition cycle was set to 1 s, with a large cycle time of 2-3 s. Data were processed using Proteome Discoverer software (version 2.4, Thermo Fisher Scientific) and searched against the Uniprot mouse proteome database. The peptide false discovery rate (FDR) was set to < 1%. Trypsin-specific cleavage was allowed, with a maximum of two missed cleavages, and the minimum peptide length was set to 7. Cysteine alkylation was considered a fixed modification, while butyrylation on lysine residues and acetylation on the peptide N-terminus were considered variable modifications. The parent ion mass tolerance was set to ± 10 ppm, and MS/MS mass tolerance was set to ± 0.02 Da.

### Immunoprecipitation

Cells were lysed in IP lysis buffer (Beyotime, P0013J) supplemented with protease inhibitors (Beyotime, P1005). Following centrifugation, the supernatants were collected and incubated with the indicated primary antibodies or control IgG at 4 °C overnight with rotation. Immune complexes were captured using protein A/G magnetic beads (Thermo Fisher Scientific, 88803) for 2-4 h, washed extensively with IP lysis buffer, and eluted by boiling in SDS loading buffer (Beyotime, P0015L). Eluted proteins were subjected to SDS-PAGE and analyzed by immunoblotting with the indicated antibodies.

### Proximity ligation assay

The binding of H3 and SIRT1 was assessed using a PLA kit (Sigma, DUO92101) following the manufacturer’s instructions. PLA signals were visualized as red dots using a Zeiss LSM 800 confocal laser scanning microscope.

### Expression and purification of SIRT1

The plasmids pET-28b-6H-SIRT1 (Human) and pET-28a-6H-SIRT1 (Mouse) were separately transformed into BL21 (DE3) cells and cultured at 37°C until the OD₆₀₀ reached 0.6-0.8. Protein expression was induced by adding 1 mM IPTG (Sangon Biotech, A600168), and the cultures were further incubated at 18°C for 16-20 hours. The cells were then harvested by centrifugation and resuspended in lysis buffer (1% Triton-X, 50 mM Tris, 150 mM NaCl, 20 mM imidazole, 3 mM BME, pH 8.0). The cells were lysed using a high-pressure homogenizer at 880 bar for 5 minutes, followed by centrifugation at 20,000 rpm for 45 minutes at 4°C to collect the supernatant. The supernatant was loaded onto a pre-equilibrated Ni-NTA column (Smart-Lifesciences, SA004GC05). After washing with lysis buffer, the column was further washed with a low-imidazole buffer (50 mM Tris, 20 mM imidazole, 3 mM BME, pH 8.0) to remove non-specifically bound proteins. The bound protein was then eluted with a high-imidazole elution buffer (50 mM Tris, 250 mM imidazole, 3 mM BME, pH 8.0). The eluted protein was transferred to a 50 mL centrifugal concentrator with a 30 kDa cutoff and concentrated to approximately 5 mL by centrifugation at 4°C and 4,000 rpm. Subsequently, the protein was purified using size-exclusion chromatography on a Superdex 16/600 S75 (Cytiva, GE28-9893-33) column in a buffer containing 50 mM Tris, pH 7.5, 300 mM NaCl, and 0.1 mM TCEP. The purified protein was aliquoted, concentrated, and stored at -80°C.

### *In vitro* debutyrylation of synthetic butyrylated peptide monitored by LC-MS/MS

To isolate endogenous SIRT1, 0.5 mL of N2A or SH-SY5Y cell extracts (10 mg/mL total protein) was incubated overnight at 4°C with 5 µg of anti-SIRT1 antibody. Subsequently, 30 µL of magnetic beads was added, and the mixture was further incubated at 4°C for 4 h. After incubation, the beads were washed twice with TBS and debutyrylation buffer (25 mM Tris-Cl, pH 8.0, 137 mM NaCl, 2.7 mM KCl, 1 mM MgCl₂, 1 mM DTT, 2 mM NAD^+^, and 25 µM ZnCl₂). The magnetic bead-conjugated SIRT1 was then resuspended in 15 µL of debutyrylation buffer.

The *in vitro* debutyrylation assay was performed in a total volume of 20 µL of debutyrylation buffer, using 5 µg of synthetic H3K18bu peptide (APRK(bu)QLAT, synthesized by GenScript) as the substrate. The reaction mixtures contained different amounts of magnetic bead-conjugated SIRT1 (2, 4, or 8 µL) or purified SIRT1 protein (200, 400, or 800 ng). Reactions were incubated at 37°C for 1 h, followed by high-speed centrifugation to collect the supernatant for subsequent analysis. Peptide samples were analyzed using a SCIEX QTRAP 5500 mass spectrometer coupled to an ACQUITY UPLC HSS T3 column (1.8 μm, 2.1 × 100 mm, Waters). Full-scan mass spectra were acquired over an m/z range of 850-980.

### Surface plasmon resonance (SPR)

SPR measurements were performed on a Biacore T200 instrument (Cytiva) using CM5 sensor chips. Histone H3 (Proteintech, 31894), mouse SIRT1, and human SIRT1 were immobilized using standard amine coupling. Analytes were injected over the sensor surface with an association time of 60 s and a dissociation time of 120 s. SRT2104 was analyzed in 1× PBST containing 5% DMSO, whereas Tac and DNA ligands were measured in 1× HBS-EP running buffer. Sensorgrams were fitted using a 1:1 binding model to determine binding parameters.

### Microscale thermophoresis (MST)

MST measurements were performed on a Monolith NT.115 instrument (NanoTemper). Proteins were labeled with RED-NHS dye using a commercial labeling kit (NanoTemper, MO-L011). Ligands were serially diluted and mixed with a constant amount of labeled protein in the respective storage buffers of the proteins. Samples were loaded into capillaries (MO-K022), and thermophoresis was recorded. Binding affinities were obtained by fitting normalized fluorescence changes as a function of ligand concentration.

### *In vitro* blood-brain barrier (BBB) model studies

An *in vitro* BBB model was established using 12-well Transwell inserts (Corning) with 0.4 μm pore size membranes. bEnd.3 cells were seeded in the upper chamber at a density of 2 × 10^5 cells and cultured to form a confluent monolayer, while SH-SY5Y cells were plated in the lower chamber at the same density. Cy5-EpiDEC was preincubated with TAT at a 1:10 ratio for 30 min and then added to the upper chamber. After incubation for 16 h, transport across the endothelial layer was evaluated by measuring Cy5 fluorescence in SH-SY5Y cells using an Opera Phenix high-content imaging system.

### MTT

Cells were seeded in 96-well plates and cultured to 80% confluence before treatment with increasing concentrations of the EpiDEC-TAT complex. After 24 h, MTT (Beyotime, ST316) reagent was added and incubated at 37 °C for 4 h. Formazan crystals were dissolved in DMSO, and absorbance was measured at 570 nm using a microplate reader. Cell viability was calculated relative to the control group.

### DHE staining

DHE staining of brain sections was performed as previously described^38^. For cellular ROS detection, culture medium was removed and cells were washed once with PBS, followed by incubation with 500 μl DHE (Beyotime, S0064S) per well in 12-well plates at 37 °C for 20 min. Fluorescence images of brain sections were acquired using a Zeiss LSM 800 confocal laser scanning microscope, and cellular fluorescence was imaged with a BioTek Cytation 5 fluorescence microscope.

### Behavioral test

For the Morris water maze, mice were subjected to the Morris water maze in a circular pool (radius 60 cm, height 45 cm) filled with water maintained at 25 °C and rendered opaque with titanium dioxide. The pool was divided into four equal quadrants, with a hidden platform (10 cm diameter) positioned in the center of one quadrant and submerged 1 cm below the water surface. Following a habituation session, mice underwent one training trial per day for 5 consecutive days, with a maximum trial duration of 90 s. Mice that located the platform were allowed to remain on it for 10 s, whereas those failing to do so were guided to the platform and kept there for the same duration. A probe test was conducted on day 6. Swimming behavior, including latency, path length, velocity, and trajectory, was recorded and analyzed using a tracking system.

For the nesting test, mice were housed individually and provided with a nesting pad (5 cm × 5 cm × 0.5 cm). Nest construction was scored after 24 h using a 1-5 scale^40^.

For the Y-maze, spontaneous alternation was evaluated over a 10 min session. Mice were allowed to freely explore the maze, and arm entries were recorded. Alternation performance was expressed as the percentage of consecutive entries into three different arms relative to total possible alternations. The maze was cleaned with 75% ethanol between trials.

For the novel object recognition test, mice were first habituated to the testing arena for 10 min. During the training phase, two identical objects (cylinders) were placed in opposite positions, and mice were allowed to explore for 5 min. After a 1 h interval, one object was replaced with a novel object (cube), and exploration was recorded for 5 min. Object exploration was defined as sniffing or approaching within 2-3 cm of the object. Recognition memory was expressed as the proportion of time spent exploring the novel object relative to total object exploration.

For the burrowing test, mice were individually housed in cages containing a burrow tube (200 mm length × 68 mm diameter) preloaded with 310 g of food pellets. After a 24 h period, the remaining pellets were weighed, and burrowing activity was quantified based on the displaced food.

### TUNEL staining

For co-staining, brain sections were subjected to immunofluorescence staining with the neuronal marker NeuN, followed by TUNEL labeling using a commercial kit (Beyotime, C1090) according to the manufacturer protocol. Briefly, sections were fixed, permeabilized, and incubated with primary and secondary antibodies, then processed for TUNEL staining. Nuclei were counterstained with DAPI. Fluorescence images were acquired using a Zeiss LSM 800 confocal laser scanning microscope, and TUNEL-positive neurons were quantified using ImageJ.

### Thioflavin S staining

Thioflavin S staining was conducted following established procedures^37^. Briefly, brain sections were incubated with 0.005% Thioflavin S solution (Sigma, T1892) in the dark for 10 min, followed by differentiation in 50% ethanol and washes with PBS. Sections were then counterstained with DAPI, mounted, and imaged using a a BioTek Cytation 5 fluorescence microscope. Images were analyzed and quantified using ImageJ.

### ELISA

Serum levels of IL-1β were measured using a commercial ELISA kit (Elabscience, E-EL-M0037) following the manufacturer protocol. Briefly, serum samples were added to ELISA plates and processed with the indicated reagents. Absorbance was recorded at 450 nm using a microplate reader, and IL-1β concentrations were calculated based on the standard curve.

### Molecular Dynamics Simulations

Molecular dynamics (MD) simulations were performed using GROMACS 2026.3. Systems were constructed using CHARMM-GUI Solution Builder with the CHARMM36m protein force field and solvated with explicit TIP3P water. Parameters for butyrylated lysine (Kbu) and NAD were prepared using CHARMM-GUI Ligand Reader & Modeler with CGenFF program version 4.0 and CGenFF topology and parameter set version 5.0. The custom Kbu residue topology and parameters were derived from an ACE–BTK (residue code for butyrylated lysine) –NME model and incorporated into the protein topology. Zn²⁺ ions were represented as single-atom species with a charge of +2e using CHARMM water/ion parameters, together with the pair-specific nonbonded parameters included in the converted topology. System topologies and force-field parameters were converted to GROMACS format using CHARMM-GUI FF-Converter. Prior to MD simulations, energy minimization was carried out using the steepest descent algorithm for a maximum of 5,000 steps, with early termination when the maximum force fell below 1,000 kJ·mol^-1^·nm^-1^.

The minimized systems were subsequently subjected to 125 ps of restrained NVT equilibration with a time step of 1 fs. During equilibration, positional restraints of 400 and 40 kJ·mol^-1^·nm^-2^ were applied to backbone and side-chain heavy atoms of the protein and peptide, respectively. Temperature was maintained at 303.15 K using the velocity-rescaling thermostat, with solute and solvent coupled separately and a temperature coupling time constant of 1.0 ps. To generate independent replicate trajectories, initial velocities were regenerated for each replicate. Random seeds of 2202 and 3303 were used for replicates 2 and 3, respectively, whereas replicate 1 used an automatically generated random seed in GROMACS.

Following equilibration, 200 ns NPT production simulations were performed without positional restraints using a 2 fs integration time step. Temperature was maintained at 303.15 K using the velocity-rescaling thermostat, with solute and solvent coupled independently and a coupling time constant of 1.0 ps. Pressure was maintained at 1 bar using isotropic stochastic cell rescaling (C-rescale), with a pressure coupling time constant of 5.0 ps and an isothermal compressibility of 4.5 × 10^-5^ bar^-1^. Periodic boundary conditions were applied in all three spatial dimensions. All covalent bonds involving hydrogen atoms were constrained using the LINCS algorithm.

Long-range electrostatic interactions were treated using the particle mesh Ewald (PME) method with a real-space cutoff of 1.2 nm, a Fourier grid spacing of 0.12 nm, and fourth-order interpolation. van der Waals interactions were treated using a force-switching scheme between 1.0 and 1.2 nm and truncated at 1.2 nm. Neighbor searching was performed using the Verlet cutoff scheme, with the neighbor list updated every 20 integration steps. Compressed coordinate trajectories were saved every 100 ps. Three independent 200 ns production simulations were performed for each system, yielding a cumulative production simulation time of 600 ns.

### Potential of Mean Force Calculations

The one-dimensional potential of mean force (PMF) for dissociation of the BTK-modified peptide from the binding site was calculated using umbrella sampling combined with the weighted histogram analysis method (WHAM). PMF simulations were initiated from the final coordinates and corresponding checkpoint file of the conventional MD production simulation.

A constant-velocity steered molecular dynamics (SMD) simulation was first performed to generate starting configurations for umbrella sampling. A moving harmonic potential with a force constant of 1,000 kJ·mol⁻¹·nm⁻² was applied to the distance between the two centers of mass, and the pulling rate was set to 0.0002 nm·ps⁻¹, corresponding to 0.2 nm·ns⁻¹, such that the distance between the two groups gradually increased over time.

The SMD simulation employed the same NPT conditions as the conventional production simulations, including a temperature of 303.15 K, a pressure of 1 bar, and a 2 fs integration time step. Temperature was controlled using the velocity-rescaling thermostat, whereas pressure was maintained using isotropic C-rescale coupling. Electrostatic interactions were treated using PME, and van der Waals interactions were handled using the same force-switching scheme described above.

Initial umbrella-sampling configurations were extracted from the SMD trajectory at approximately 0.10 nm intervals along the reaction coordinate. Selected windows were subsequently used for PMF reconstruction. In each window, the reaction coordinate was restrained using a static harmonic potential with a force constant of 1,000 kJ·mol⁻¹·nm⁻².

### Umbrella Sampling Simulations

Each umbrella window was first equilibrated for 2 ns under NPT conditions, followed by a 10 ns NPT production simulation. Initial velocities were regenerated independently during the equilibration stage of each window. The random seed was initialized at 20260806 and incremented according to the window index. Production simulations inherited the coordinates and velocities from the corresponding equilibration runs. The thermodynamic conditions and nonbonded interaction settings used for umbrella sampling were identical to those employed in the SMD simulation. During the production stage, structural trajectories were saved every 10 ps, whereas the reaction coordinate and restraint forces were recorded every 0.2 ps.

### WHAM Analysis and Convergence Assessment

PMF profiles were reconstructed using the gmx wham utility implemented in GROMACS 2026.3. To reduce the influence of initial relaxation within each window, the first 1 ns of each 10 ns production trajectory was discarded, and the remaining 9 ns were used for the final PMF reconstruction. The WHAM analysis was performed at 303.15 K using 200 bins along the reaction coordinate and was based on the pulling-force data collected from each umbrella window. Statistical uncertainties in the PMF were estimated using 200 bootstrap resampling iterations. To assess convergence with respect to sampling time, PMF profiles were independently reconstructed using cumulative trajectory lengths extending to 2.5, 5.0, 7.5, and 10.0 ns for each window. The resulting PMF profiles were compared to evaluate changes with increasing sampling duration. In addition, the probability distributions of the reaction coordinate in individual umbrella windows were examined to assess overlap between neighboring windows and to verify the continuity and coverage required for reliable WHAM reconstruction.

### MM/PBSA Binding Free Energy Calculations

MM/PBSA binding free energy calculations were performed using gmx_MMPBSA 1.6.5, which is based on MMPBSA.py 16.0. Independent 200 ns MD production trajectories were analyzed separately. Prior to MM/PBSA calculations, trajectories were sequentially processed to correct periodic boundary condition artifacts, center the complex, and perform least-squares fitting based on the receptor structure, thereby minimizing the effects of periodic imaging, global translation, and rotation on subsequent energy calculations. Because the original production trajectories were saved every 100 ps, every 10th frame was selected for MM/PBSA analysis, corresponding to a sampling interval of 1 ns. For each 200 ns production trajectory, a total of 201 frames were included in the calculation.

The polar solvation free energy was calculated using the Poisson-Boltzmann (PB) model with an ionic strength of 0.150 mol·L⁻¹ and a fillratio of 4.0, using CHARMM atomic radii. The nonpolar solvation free energy was estimated using a solvent-accessible surface area (SASA)-based model. For each system, the three independent MD trajectories were analyzed separately by MM/PBSA to preserve the statistical independence of the replicate simulations.

### CUT&Tag sequencing and data analysis

The nuclear extraction for the CUT&Tag assay was conducted using the Nuclear Extraction Kit (Solarbio, SN0020) with mouse brain tissue as the starting material. The CUT&Tag experiment was performed using the Hyperactive Universal CUT&Tag Assay Kit for Illumina (Vazyme, TD903) according to the manufacturer’s instructions. Briefly, concanavalin A-coated magnetic beads were introduced to capture the resuspended nuclei at room temperature. Permeabilization was carried out using digitonin at a final concentration of 5% to allow anti-H3K18bu antibodies and secondary antibodies to access the nuclei. Subsequently, hyperactive pA-Tn5 transposase was applied to cleave DNA fragments associated with the target protein. The generated fragments were ligated with P5 and P7 adapters, followed by library amplification through PCR using the TruePrep Index Kit V2 for Illumina (Vazyme, TD202). The amplified libraries were purified, assessed for quality, and sequenced on the Illumina NovaSeq X Plus platform by Novogene Bioinformatics Technology Co., Ltd.

Raw paired-end sequencing data were first processed using fastp for adapter trimming and low-quality read filtering. The clean reads were then aligned to the mouse reference genome mm9 (UCSC) using Bowtie2 (v2.3.5.1) (*41*). The resulting SAM files were converted to BAM format using samtools (v1.5) (*42*), followed by removal of unmapped reads and sorting by genomic coordinates. PCR duplicates were subsequently removed using sambamba (v1.0.0) (*43*) to obtain deduplicated BAM files, which were then indexed with samtools for downstream analyses.

### Consensus peak calling

Peak calling was performed using MACS3 (v3.0.0a6) on four H3K18bu BAM files, with IgG samples used as controls, and the parameter --keep-dup auto applied to handle duplicate reads^44^. Signal tracks were generated from BAM files using deepTools (v3.5.1) and visualized with IGV (v2.16.2)^45,46^.

To integrate consistent binding sites across samples and provide unified peak regions for downstream quantitative analysis, DiffBind (v3.12.0) was employed^47^. Specifically, the dba.count function was used to generate a consensus peak set across the four biological replicates, with the parameter minOverlap = 2, retaining only peaks present in at least two samples. This approach reduces noise from sample-specific peaks and improves the robustness of the consensus peak set. A total of 11,146 consensus peaks were initially identified. After removing duplicate peaks, 11,128 consensus peaks remained.

### Negative dataset generation

First, based on the consensus peaks obtained from DiffBind, 100bp genomic regions were constructed using the summit of each peak as the center, forming the positive sample set. Subsequently, background sequences were generated using the genNullSeqs function from gkmSVM on the mouse reference genome (mm9, UCSC masked version). These negative samples were matched to the positive set in terms of number, length, and sequence characteristics.

After excluding regions with duplicated genomic coordinates or invalid boundary positions, 11,048 positive sequences were retained. Negative sequences were generated to match the positive set as closely as possible in length and sequence characteristics; after the same quality-control procedure, 11,047 valid negative sequences were retained. Subsequent Jaccard similarity analysis with k=5 showed that the overall similarity among the sequence sets was low, with a median similarity of 0.1790.

### Repeated random chromosome holdout splitting strategy

To avoid information leakage caused by neighboring genomic regions and to improve the reliability of model evaluation, a repeated random chromosome holdout splitting strategy was adopted to construct training, validation, and holdout test sets. First, based on a dataset containing sequence locations and class labels, the total number of samples and positive samples on each chromosome were calculated, along with the positive sample proportion per chromosome and the global positive ratio.

The dataset was split by chromosome into a development set and a holdout test set at an approximately 8:2 ratio. The development set was further divided by chromosome into training and validation sets at an approximately 8:2 ratio, ensuring that no chromosome was shared among the training, validation, and holdout test sets within each split. This procedure was repeated ten times using the same overall dataset, yielding ten repeated chromosome-based splits with target proportions of 64% training, 16% validation, and 20% holdout testing.

Specifically, a random search-based chromosome selection algorithm was designed. Given a target sample size, this algorithm repeatedly samples combinations of chromosomes such that the total number of samples in the selected subset is as close as possible to the predefined proportion, while the proportion of positive samples closely matches the reference distribution. Because chromosome-level partitioning imposes strong combinatorial constraints, exact target ratios could not always be achieved. Therefore, we optimized chromosome subsets to approximate the predefined sample-size proportions while prioritizing similarity in class distribution to the global dataset.

First, a subset of chromosomes is selected as the holdout test set; then, from the remaining chromosomes, another subset is selected as the validation set, with the rest assigned to the training set. This ensures that the three subsets are completely non-overlapping at the chromosome level. After splitting, 10 independent combinations of training, validation, and holdout test sets were obtained. The validation set was used for model selection and threshold optimization, while the holdout set was reserved exclusively for final performance evaluation.

### Baseline Models

For each dataset, DNA sequences were first represented as k-mer count features using character-level n-gram modeling. The RF classifier was then trained based on these features. To identify the optimal model configuration, a grid search was performed independently on each dataset over a predefined hyperparameter space, including k-mer length k∈ {4,5,6,7,8}cc, minimum document frequency min_df∈ {1,2,5}, number of trees n_estimators∈ {300,600}, maximum tree depth max_depth∈ {None,20,40}, minimum number of samples per leaf node min_samples_leaf∈ {1,2,5}, and the maximum number of features considered at each split max_features∈ {sqrt,0.3}.

For LR, the same feature extraction strategy as that used for RF was adopted. For each independent dataset, a classification pipeline consisting of CountVectorizer and LogisticRegression was constructed, and exhaustive search was performed over a predefined hyperparameter space. The searched hyperparameters included k-mer length k∈ {4,5,6,7,8}, minimum document frequency min_df∈ {1,2,5}, and regularization strength C∈ {0.1,1.0,3.0,10.0}. The LR classifier was optimized using the liblinear solver, with the maximum number of iterations set to 2000.

For gkm-SVM, classification performance was evaluated using a hyperparameter combination search strategy. For each candidate hyperparameter configuration and each dataset, the training-set kernel matrix was first computed using gkmsvm_kernel, and the corresponding classifier was then trained using gkmsvm_train. The candidate hyperparameter combinations examined in this study included (L=10, K=6, maxnmm=3), (L=10, K=5, maxnmm=3), (L=10, K=6, maxnmm=2), (L=8, K=5, maxnmm=2), and (L=8, K=6, maxnmm=2), where L denotes the l-mer length, K denotes the number of informative matching positions, and maxnmm denotes the maximum number of mismatches allowed.

For DNABERT2, DNA sequences from each of the ten independent datasets were encoded using the tokenizer corresponding to the pretrained DNABERT2 model. The model was fine-tuned with a learning rate of 2×10^-5^, a training batch size of 16, a validation batch size of 64, 10 training epochs, and a weight decay coefficient of 0.01.

For LR, RF, gkm-SVM, and DNABERT2, model selection was performed on the validation set using AUC as the primary criterion. Based on the predicted probabilities or scores of the selected best model on the validation set, threshold optimization was subsequently conducted over a grid ranging from 0 to 1 with a step size of 0.01. The threshold that yielded the highest F1-score was selected as the optimal decision threshold. Finally, the selected model and its corresponding threshold were applied to the holdout test set for performance evaluation.

Across ten independent holdout test sets, DNABERT2 consistently demonstrated the best performance, achieving an accuracy of 0.7786 ± 0.0048, precision of 0.7448 ± 0.0080, recall of 0.8509 ± 0.0078, F1-score of 0.7937 ± 0.0032, and ROC-AUC of 0.8633 ± 0.0089. In contrast, logistic regression (LR) showed weaker results, with an accuracy of 0.6131 ± 0.0060, precision of 0.5746 ± 0.0055, recall of 0.8824 ± 0.0108, F1-score of 0.6953 ± 0.0013, and ROC-AUC of 0.7064 ± 0.0121, while random forest (RF) achieved slightly better performance, with an accuracy of 0.6342 ± 0.0037, precision of 0.5900 ± 0.0026, recall of 0.8805 ± 0.0034, F1-score of 0.7065 ± 0.0028, and ROC-AUC of 0.7250 ± 0.0155. The gkm-SVM model performed at an intermediate level, reaching an accuracy of 0.6721 ± 0.0050, precision of 0.6264 ± 0.0058, recall of 0.8584 ± 0.0090, F1-score of 0.7237 ± 0.0019, and ROC-AUC of 0.7632 ± 0.0075.

### DPBindNet

In the feature encoding stage, a four-channel one-hot encoding scheme was employed to represent nucleotide bases. For unknown bases (N), a uniform distribution vector [0.25, 0.25, 0.25, 0.25] was assigned to avoid the loss of information and bias introduced by conventional all-zero encoding. In addition, random shift augmentation was introduced during training, where sequences were perturbed within a specified range and the vacated positions were padded with N, thereby enhancing the model’s robustness to positional variations of local motifs.

The feature extraction module of DPBindNet consists of three convolutional layers. The first convolutional layer takes 4 input channels and outputs 64 channels, with a kernel size of 7, padding size of 3, and replicate padding. It is followed by Batch Normalization, a ReLU activation function, and a max-pooling layer with a kernel size of 2. The second convolutional layer has 64 input channels and 128 output channels, with a kernel size of 7 and padding size of 3, followed by Batch Normalization, ReLU activation, and max pooling. The third convolutional layer has 128 input channels and 256 output channels, with a kernel size of 7 and a dilation rate of 2, corresponding to a padding size of 6. This layer is followed by Batch Normalization and a ReLU activation function. Subsequently, masked global max pooling and masked global average pooling are applied along the sequence dimension based on valid sequence lengths, and the pooled features are concatenated and passed through a dropout layer (dropout = 0.30) and a fully connected layer to produce the final logit. During evaluation, the logit is transformed into a prediction probability using a sigmoid function.

For model training, the AdamW optimizer was adopted with a learning rate of 1 × 10^-3^ and a weight decay of 1 × 10^-4^. In terms of training strategy, an adaptive learning rate scheduling method based on validation AUC was employed using ReduceLROnPlateau (patience = 2, decay factor = 0.5), along with an early stopping mechanism (patience = 8) to terminate training when validation AUC did not improve for consecutive epochs. Additionally, random shift augmentation (maximum shift of ±5) was applied at the data level to further improve model robustness.

Finally, the optimal classification threshold was determined on the validation set by traversing thresholds with a step size of 0.01 and selecting the threshold that maximized the F1-score. This threshold was then fixed and applied to the independent test set to obtain stable and reliable classification performance. For the ten datasets generated via a repeated random chromosome holdout splitting strategy, each dataset was used to independently train and save the best model weights (model1-model10), and performance was evaluated on the corresponding test set.

The model demonstrated robust and consistent performance across the ten independent holdout test sets (accuracy = 0.8515 ± 0.0069; precision = 0.8370 ± 0.0154; recall = 0.8738 ± 0.0137; F1-score = 0.8548 ± 0.0059; ROC-AUC = 0.9258 ± 0.0042).

### Integrated Gradients

First, we performed a preliminary screening of samples based on model-predicted probabilities, and only high-confidence native sequences were subjected to interpretability analysis. The probability thresholds used for high-confidence sequence screening were the same model-specific thresholds that had been determined independently for the corresponding models during classification. Specifically, the thresholds were set as follows: {model1: 0.44, model2: 0.58, model3: 0.72, model4: 0.46, model5: 0.65, model6: 0.46, model7: 0.46, model8: 0.33, model9: 0.48, model10: 0.39}.

For each independent dataset, we performed forward prediction on the development set samples and retained sequences whose predicted probabilities exceeded the corresponding threshold as candidate sequences. We then computed IG attribution using a baseline tensor of the same shape as the input, where all elements were set to 0.25. Specifically, linear interpolation was performed between the baseline and the original input, and a discrete approximation of the path integral was computed using a fixed number of 50 steps, yielding attribution values for each position and each channel.

For each sequence, the IG attribution tensor was first aggregated across the four nucleotide channels by taking the absolute value and summing them to obtain a position-wise attribution score. The attribution values at both ends of each sequence (5 bp on each side) were then set to zero. A fixed-length sliding window (w = 10) was applied to aggregate positional importance, and for each sequence, the top three window scores were selected and averaged to serve as the sequence-level importance metric. After computing the importance scores, we selected the top 80% high-scoring sequences from each of the 10 development sets. The frequencies of all 5-mers within these sequences were then calculated and used for subsequent sequence generation. The composite score for each sequence was calculated by multiplying the number of models classifying the sequence as positive (the H3K18bu-associated class) by its mean Integrated Gradients importance score.

The holdout set was not used in attribution analysis, k-mer enrichment analysis, or sequence generation.

### Sequence Generation

To construct sequences of length 15-20 using 5-mers, we adopted a heuristic assembly strategy based on high-frequency 5-mers with soft overlaps. Specifically, four 5-mers were randomly sampled from the set of high-frequency 5-mers to serve as local modules. Adjacent k-mers were then concatenated using a predefined soft-overlap strategy, where the overlap length was randomly selected within the range of 0-4 bp. Based on this overlap, the k-mers were progressively assembled into an intermediate sequence. If the resulting sequence was shorter than the target length, the remaining positions were filled by randomly sampling nucleotides according to the base distribution estimated from the high-frequency k-mer set. If the sequence exceeded the target length, the generation process was restarted via resampling.

Using this method, we generated 500,000 sequences for each target length between 15 and 20, resulting in a total of 3,000,000 sequences based on high-frequency 5-mers. Additionally, 100,000 sequences for each length in the same range were generated using low-frequency 5-mers under the same assembly framework. For these sequences, binding potential was evaluated using all ten models with their respective model-specific thresholds, and the corresponding importance scores were computed. A combined score was then defined as the product of the number of models that predicted a sequence as binding and the mean importance score, and this score was used as the criterion for sequence selection.

### Point Mutation

From the 3,000,000 generated sequences, we selected the top 10,000 sequences ranked by combined score and constructed perturbed samples using a random point-mutation strategy. For each sequence, the number of mutation sites was first randomly determined between 1 and 5. Mutation positions were then sampled uniformly without replacement, and the original nucleotide at each selected position was replaced with one of the other three nucleotides with equal probability. This design ensured that the mutations were unbiased while preserving biological plausibility.

This procedure did not alter sequence length but introduced local perturbations in nucleotide composition. For each original sequence, 10 mutated variants were generated, resulting in a total of 100,000 mutated sequences spanning different perturbation levels. Combined scores were then recalculated for all mutated sequences, and the top 100 sequences ranked by combined score were selected for downstream structural analysis.

### Complex Structure Prediction

For the top 100 sequences ranked by combined score, putative complex conformations were modeled in batch using Protenix. Each sequence was modeled in complex with the N-terminal 1 to 40 amino acid segment of histone H3 carrying the K18 butyrylation modification. The peptide sequence used for structure prediction was ARTKQTARKSTGGKAPRKQLATKAARKSAPATGGVKKPHR. For each sequence, five distinct complex models were generated.

### Rosetta Refinement and Interface Analysis

Because butyrylated lysine is a noncanonical residue not included in the default Rosetta residue library, we first obtained the standard structural file for butyrylated lysine from the RCSB database under the ligand code BTK. The ligand structure was conformationally optimized using RDKit (v2025.03.3)^48^ and then converted into a Rosetta-compatible noncanonical residue parameter file for subsequent calculations.

Each Protenix-predicted complex structure was then subjected to conformational refinement using the Rosetta relax module with the generated BTK residue definition. This step was used to relieve local geometric clashes while maintaining the overall plausibility of the original complex geometry. The parameter nstruct was set to 20, such that 20 optimized decoy conformations were generated for each input structure. Since 100 sequences each yielded five Protenix-predicted complex models, a total of 500 initial structures were refined, resulting in 10,000 optimized decoy conformations.

Interface energetics for each relax-optimized decoy were then evaluated using the Rosetta InterfaceAnalyzer.static.linuxgccrelease module with the same BTK residue parameter file. The ref2015 scoring function was used for energy evaluation, and the options pack_input true and pack_separated true were enabled.

Given the basic residue enrichment of the histone tail and the expected features of the binding interface, we focused on the following Rosetta scoring terms in downstream analysis: dG_separated, dG_cross, fa_elec, delta_unsatHbonds, fa_intra_rep, dSASA_int, and hbond_E_fraction. For each complex, the best-scoring conformation was extracted as the representative modeled conformation. Each representative complex was then ranked according to each selected scoring term, and a final average relative ranking was obtained by aggregating the rankings across all evaluated metrics.

### RNA-seq

Total RNA was extracted from the cortex of mice for RNA-seq analysis. RNA quality was assessed by Agilent Bioanalyzer 2100 system (Agilent Technologies). cDNA library construction and sequencing were performed by Novogene Bioinformatics Technology Co., Ltd (Tianjin, China) with the Illumina NovaSeq X Plus. Raw reads were trimmed with fastp (v0.23.4)^49^ and aligned to the GRCm39 (NCBI) reference genome using HISAT2 (v2.2.1)^50^. Gene level counts were obtained with featureCounts (v2.0.3)^51^, and differential expression analysis was performed in R (4.3.3) with DESeq2 (v1.42.1)^52^. GO and KEGG enrichment analyses were performed using clusterProfiler (v4.10.1), with the minimum gene-set size set to 10^53^. Over-representation analysis (ORA) was used to evaluate the enrichment of the input genes in the corresponding functional terms or pathways. For all enrichment analyses, raw *P* values were adjusted for multiple testing using the Benjamini-Hochberg (BH) method to control the false discovery rate (FDR). Based on the analysis parameters used in this study, terms or pathways with an adjusted *P* value < 0.05 were retained.

### scATAC-seq

For scATAC-seq, nuclei were isolated according to the 10x Genomics Demonstrated Protocol for Single Cell ATAC Sequencing (CG000169-Rev E). Briefly, cell suspensions were washed once with PBS/0.04% BSA, and 2 × 105 cells were collected by centrifugation (300 × g for 5 min). The cell pellet was then resuspended in 100 μL of freshly prepared lysis buffer (10 mM Tris-HCl pH 7.4, 10 mM NaCl, 3 mM MgCl_2_, 0.1% Tween-20, 0.1% NP40 Substitute, 0.01% Digitonin, and 1% BSA). The lysates were subsequently diluted with 1 ml of wash buffer (10 mM Tris-HCl, pH 7.4, 10 mM NaCl, 3 mM MgCl2, 0.1% Tween-20, 1% BSA), followed by centrifugation to pellet nuclei (500 × g for 5 min). The nuclei were then resuspended in 30 μL of 1× Nuclei Buffer (10x Genomics, PN:2000207). The integrity of isolated nuclei was verified by phase-contrast microscopy, and nuclei concentration was measured using a Luna FX7 Automated Cell Counter (Logos Biosystems).

Resuspended nuclei were subjected to transposition and loaded onto a Chromium Next GEM Chip H (10x Genomics, PN:1000161) using the Chromium Next GEM Single Cell ATAC Reagent Kit v2 (10x Genomics, PN:1000390), followed by barcoding on a 10x Chromium Controller in accordance with the manufacturer’s protocol. DNA fragments derived from barcoded cells were then amplified, and sequencing libraries were generated using reagents from the Single Cell ATAC Reagent Kit v2 following the manufacturer’s guidelines. Libraries were sequenced on an Illumina NovaSeq X Plus platform to produce 50-bp paired-end reads at Novogene Bioinformatics Technology Co., Ltd.

### scATAC-seq data processing

Each sample was processed independently using Cell Ranger ATAC (v2.2.0)^54^ for read alignment, peak calling, and generation of count matrices. Briefly, FASTQ files for each sample were analyzed using the cellranger-atac count pipeline with default parameters. Reads were aligned to the mouse reference genome (GRCm39; 10x Genomics reference package: refdata-cellranger-arc-GRCm39-2024-A). For each sample, sample-specific barcodes were assigned using the sample identifier.

The data were then imported into Seurat (v5.2.1)^55^ and Signac (v1.16.0)^56^ for downstream single-nucleus chromatin accessibility analysis. Signac was used to calculate fragment counts, TSS enrichment, and nucleosome signal for each nucleus. Low-quality nuclei were excluded based on the following criteria: fragment counts between 1,000 and 100,000, detected peaks >1,000, TSS enrichment >1, and nucleosome signal <4. Batch effects among samples were corrected using Harmony (v1.2.4)^57^. Dimensionality reduction was performed using latent semantic indexing (LSI) following the Signac workflow, followed by clustering analysis. Gene activity scores were calculated using the GeneActivity function in Signac. After normalization of the gene activity matrix, cell types were manually annotated based on cluster-specific marker genes identified using Seurat, with reference to the CellMarker 2.0 database and marker gene activity patterns.

### scRNA-seq

Single-cell suspensions from mouse brain tissue were prepared using the Adult Brain Dissociation Kit (Miltenyi Biotec, 30-107-677). The obtained suspensions were sequentially passed through 70-μm and 30-μm cell strainers (Miltenyi Biotec, PN:130-098-458 and 130-098-462), followed by treatment with Red Blood Cell Lysis Solution (Miltenyi Biotec, PN:130-094-183). Cell viability was evaluated using the Countstar Rigel system (Alit Biotech). Dead cells were subsequently eliminated using the Dead Cell Removal Kit (Miltenyi Biotec, PN:130-090-101). The remaining cells were resuspended in 1× PBS (Invitrogen) containing 0.04% BSA to achieve a final concentration of 700-1200 cells/μL and processed with the Chromium Single Cell 3′ Reagent Kit v3.1 (PN 1000268) according to the manufacturer’s guidelines at Novogene Bioinformatics Technology Co., Ltd. Cell suspensions were loaded onto a Chromium Chip (v3.1 PN:1000120) and barcoded using a Chromium Controller. RNA from the barcoded cells was reverse-transcribed, amplified, and converted into sequencing libraries using the 10x Genomics Library Construction Kit (v3.1 PN:1000190) following the manufacturer’s instructions. The libraries were sequenced on an Illumina NovaSeq platform to produce 150-bp paired-end reads at Novogene Bioinformatics Technology Co., Ltd.

### scRNA-seq analysis

Raw sequencing reads were processed with Cell Ranger (v9.0.1) and aligned to the mouse reference genome refdata-gex-GRCm39-2024-A to generate gene count matrices. Downstream quality control and filtering were performed in Seurat. Batch effects across samples were corrected with Harmony, after which dimensionality reduction, clustering and marker-gene identification were carried out in Seurat. Cluster annotation was performed with CellMarker2 Database. Count matrices were imported using Read10X, and Seurat objects were generated using CreateSeuratObject. Genes detected in at least five cells were retained. Cells were retained for downstream analysis if they had more than 200 and fewer than 4,000 detected genes and a mitochondrial transcript percentage below 20%. Each group included three biological replicates. Differential expression analysis was performed separately within each cell type using the FindMarkers function with the Wilcoxon rank-sum test in Seurat. Genes expressed in at least 10% of cells in either group were tested, with no log-fold-change prefilter applied. Differentially expressed genes were defined using an unadjusted P value < 0.05. Gene Ontology enrichment analysis was performed for each cell type using compareCluster with enrichGO across biological process, cellular component and molecular function categories, with Benjamini–Hochberg correction, a P-value cutoff of 0.01 and a q-value cutoff of 0.05.

### Chemical synthesis

Additional methodological details are described in the Supplemental Information.

### Statistics analysis

All experiments involving statistical analyses were performed with at least three independent biological replicates to ensure reproducibility. Data are presented as mean ± s.e.m. Statistical analyses were performed using GraphPad (v10.1.2). Differences between two groups were evaluated using a two-tailed Student’s t test, whereas comparisons among multiple groups were assessed by one-way analysis of variance (ANOVA) followed by Dunnett’s multiple-comparisons test. A P value < 0.05 was considered statistically significant.

### Data and code availability

All sequencing data have been deposited in China National GeneBank under accession CNP0009361 (https://db.cngb.org/data_resources/project/CNP0009361/), and the code is available on GitHub (https://github.com/liusai1/EpiDEC).

## Acknowledgments

This work was supported by Key Laboratory of Traditional Chinese Medicine Compound Pharmacokinetics of the State Administration of Traditional Chinese Medicine, grants from National Natural Science Foundation of China (82607542), National Natural Science Foundation of China (U26A20607), Sanming Project of Medicine in Shenzhen (SZSM202301035), The Fundamental Research Funds for the Central Universities (2632025ZD10); Young Elite Scientists Sponsorship Program by CAST (2024-2026QNRC001), Haihe Laboratory of Cell Ecosystem Innovation Fund (22HHXBSS00005). Computational chemistry and deep learning computations were supported by the computing infrastructure of the High-Performance Computing Center of China Pharmaceutical University.

## Author contributions

X.N.L., G.J.W., and Z.Y.Z. proposed the conceptions and designed the experiment; X.N.L., G.J.W., and Z.Y.Z. supervised the project and experiments; Y.T.S. and E.H.S measured butyryl-CoA and SCFAs concentration in clinical CSF and plasma; S.L. and Z.Z. developed the AI model and performed the bioinformatics analyses. W.J. synthesized EpiDEC. Y.T.S., Y.S., Y.Y., and C.X.W. performed molecular biology experiments; Y.T.S. and Y.S. performed animal experiments and analysis; F.W. and Q.X. collected clinical CSF and plasma samples; H.T.L. prepared the schematic illustrations. X.N.L., Z.Y.Z., Y.T.S., S.L., W.J., and Z.Z. drafted the manuscript; X.N.L., Z.Y.Z., G.J.W. and Z.Z. revised the manuscript.

## Competing interest declaration

The authors declare no competing interests.

## Supplemental information for

**The Supplemental information file includes:**

Figs. S1 to S10

Tables S1 to S3

Chemical synthesis

Characterization of products

Supplemental figures

**Other Supplemental information for this manuscript include the following:**

Data S1 to 5

**Data S1,** Information regarding human plasma and cerebrospinal fluid (CSF) samples, together with quantitative analysis results of Butyryl-CoA and SCFAs.

**Data S2,** Histone H3-interacting proteins identified by AP-MS.

**Data S3,** DEGs in brain tissue of AD mice before and after EpiDEC treatment.

**Data S4,** DAGs in neurons of AD mice before and after EpiDEC treatment.

**Data S5,** Potential transcription factors binding to genomic regions associated with DAGs.

**Figure S1.**
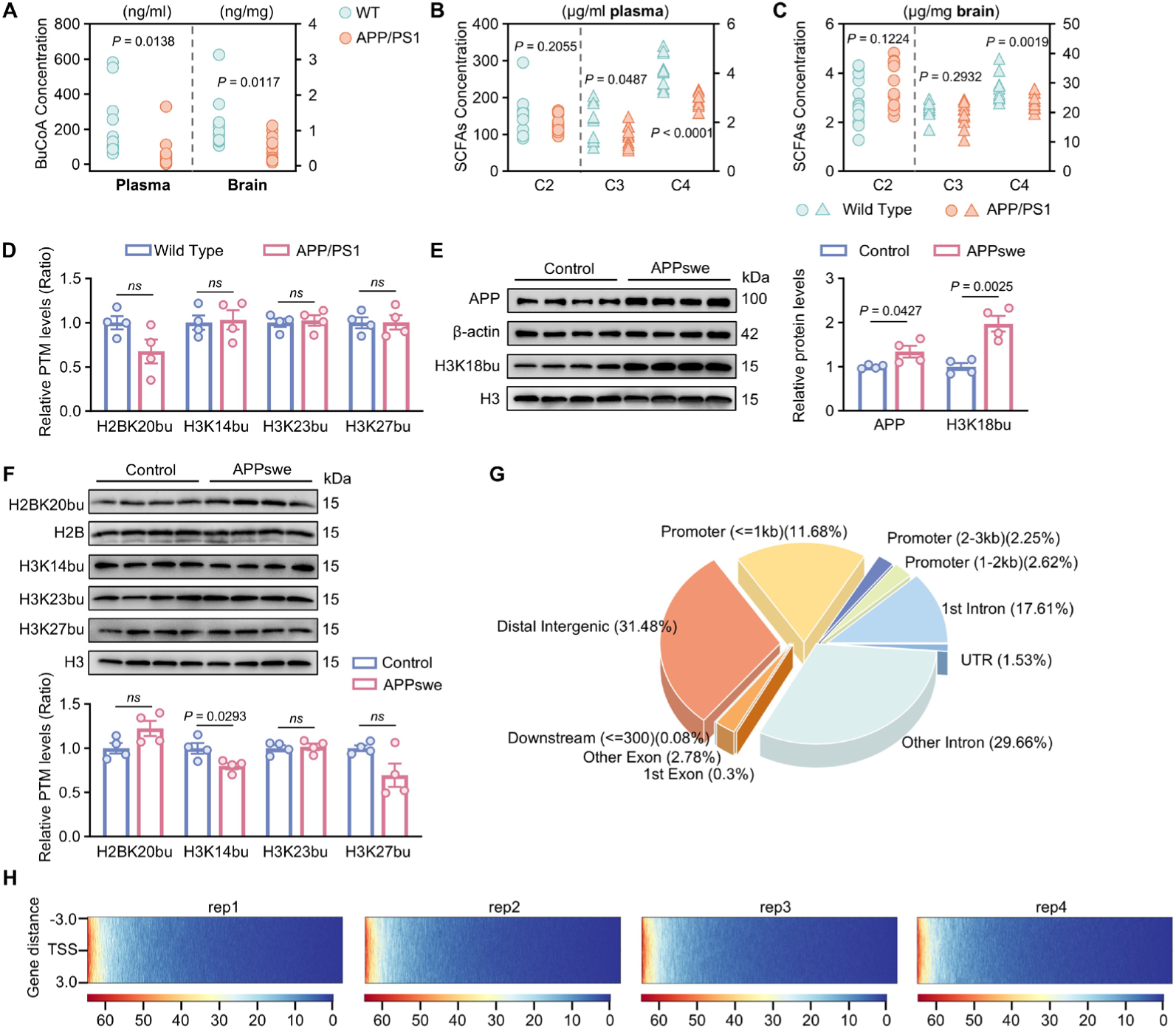
Elevated H3K18bu in AD models. (**A**) Butyryl-CoA levels in plasma and brain of wild-type and APP/PS1 mice. n = 12 per group. (**B and C**) Levels of short-chain fatty acids in plasma (B) and brain (C) of wild-type and APP/PS1 mice. n = 12 per group. (**D**) Quantification of the indicated histone butyrylation levels in the immunoblot shown in Figure 1G. n = 4 per group. (**E and F**) Immunoblot analysis of the indicated histone butyrylation sites in APPswe-expressing Neuro-2a cells and corresponding quantification. n = 4 per group. (**G**) Genomic distribution of H3K18bu peaks identified by CUT&Tag. (**H**) Heatmaps of H3K18bu enrichment around transcription start sites (TSS) across replicates.

**Figure S2.**
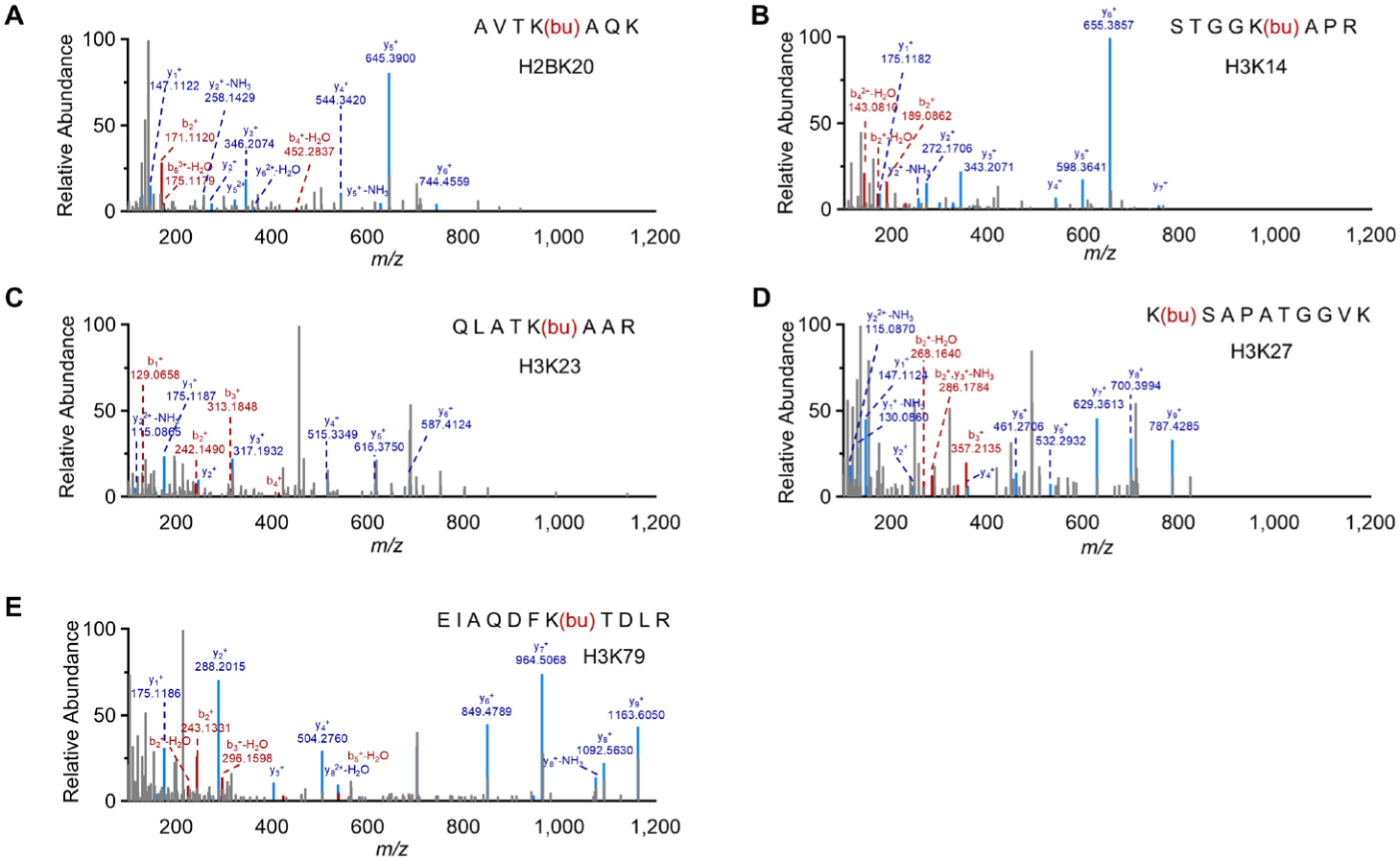
MS/MS spectra of butyrylated histone peptides. (**A-E**) MS/MS spectra of representative histone peptides containing Kbu at H2BK20 (A), H3K14 (B), H3K23 (C), H3K27 (D), H3K79 (E).

**Figure S3.**
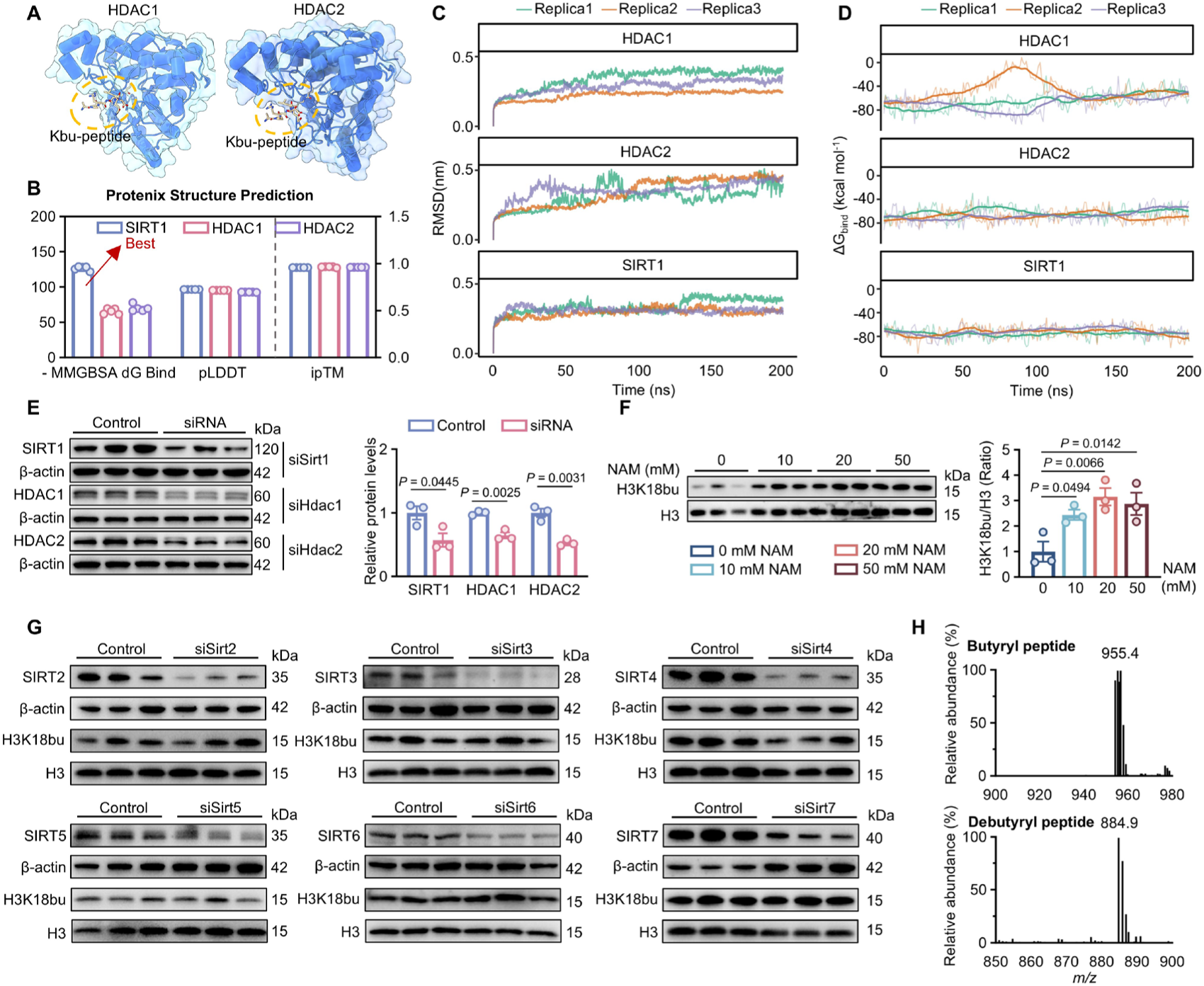
Validation of SIRT1 as an H3K18bu debutyrylase. (**A**) Predicted binding conformations of HDAC1 (left) and HDAC2 (right) with an H3K18bu peptide using Protenix. (**B**) MMGBSA, pLDDT and ipTM scores for the binding conformations of SIRT1, HDAC1 and HDAC2 in complex with H3K18bu, as predicted by Protenix (n = 5 per group). (**C**) RMSD profiles of HDAC1, HDAC2, and SIRT1 over 200 ns for three independent replicas, illustrating the conformational stability and replica-to-replica variation of each system. (**D**) Time evolution of MM/PBSA binding free energy (ΔGbind) for SIRT1, HDAC1, and HDAC2 during three independent 200 ns molecular dynamics simulations. (**E**) Immunoblot analysis and quantification of SIRT1, HDAC1, and HDAC2 in Neuro-2a cells 48 h after transfection with the corresponding siRNAs, confirming knockdown efficiency in the experiments shown in Figure 2F. n = 3 per group. (**F**) Immunoblot analysis and quantification of H3K18bu in Neuro-2a cells treated with increasing concentrations of the SIRT inhibitor NAM for 24 h. n = 3 per group. (**G**) Immunoblot analysis of H3K18bu in Neuro-2a cells following 48 h knockdown of SIRT2-7. n = 3 per group. (**H**) Mass spectrometry analysis of a synthetic H3K18bu peptide before and after incubation with SIRT1, showing m/z 955.4 (butyrylated) and 884.9 (debutyrylated), with a ∼70 Da mass difference corresponding to the butyryl group.

**Figure S4.**
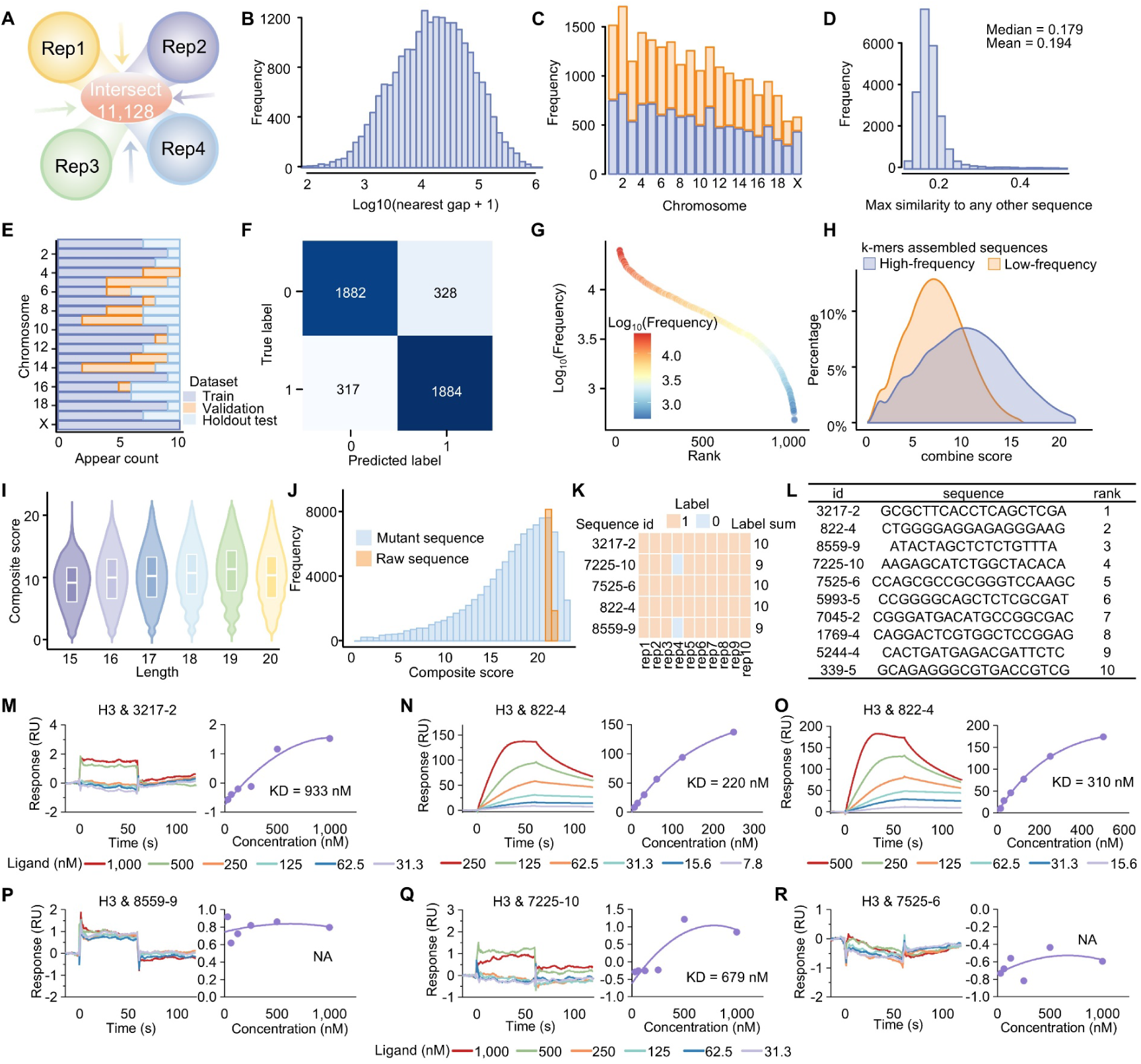
Development and validation of DPBindNet for H3K18bu-associated genomic sequence classification and ligand candidate prioritization. (**A**) Venn diagram showing the overlap of shared peaks identified from multiple biological replicates. (**B**) Histogram showing the distribution of the minimum genomic distance (log10-transformed nearest gap + 1) among all sequences in the dataset. (**C**) Histogram showing the distribution of positive and negative sequences across different chromosomes. (**D**) Histogram showing the distribution of Jaccard similarity between each sequence and its most similar counterpart in the dataset. (**E**) Bubble plot illustrating the frequency with which each chromosome is assigned to the training, validation, and holdout test sets across ten repeated chromosome-based splits. (**F**) Averaged confusion matrix summarizing model performance in predicting whether sequences are classified as H3K18bu-associated or background sequences. (**G**) Rank-frequency plot showing the occurrence frequency of all k-mers within high-importance sequences. (**H**) Density plot comparing the composite score distributions of sequences assembled from high-frequency k-mers and low-frequency k-mers. (**I**) Violin plot showing the distribution of composite scores across sequences of different lengths. (**J**) Histogram showing the composite scores distribution of sequences after random mutation. (**K**) Performance of the five top candidate sequences across 10 replicates. (**L**) Top 10 candidate sequences ranked by integrated score, with their nucleotide composition features and identifiers. (**M-R**) Representative SPR sensorgrams showing the binding of the top five ranked DNA ligands to immobilized histone H3.

**Figure S5.**
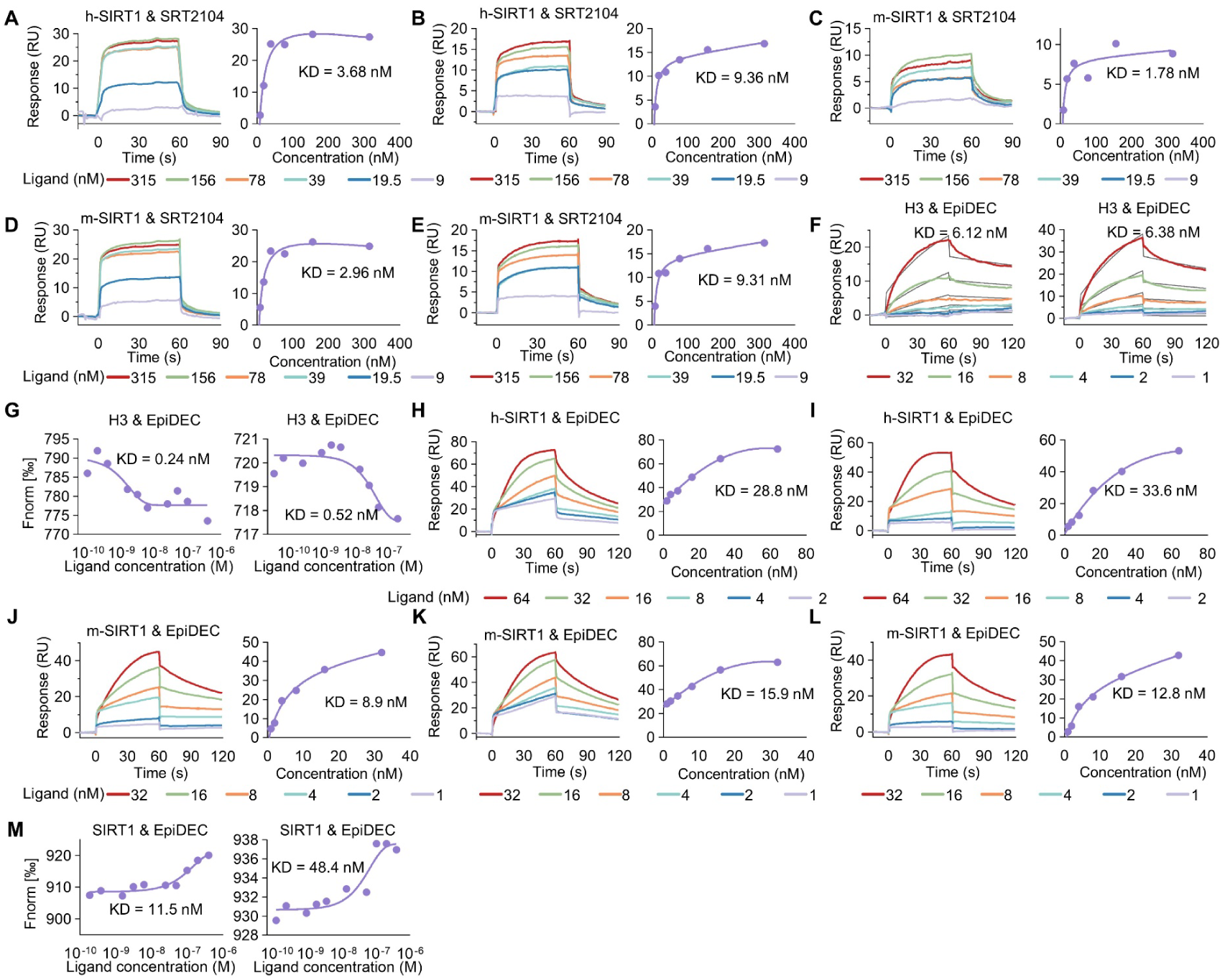
Retention of binding of EpiDEC to its target proteins. (**A-E**) SPR analysis of SRT2104 binding to immobilized SIRT1 from human and mouse. (**F**) SPR analysis of EpiDEC binding to immobilized H3. (**G**) MST measurement of the binding affinity of EpiDEC to H3. (**H-L**) SPR analysis of EpiDEC binding to immobilized SIRT1 from human (H and I) and mouse (J-L). (**M**) MST measurement of the binding affinity of EpiDEC to SIRT1.

**Figure S6.**
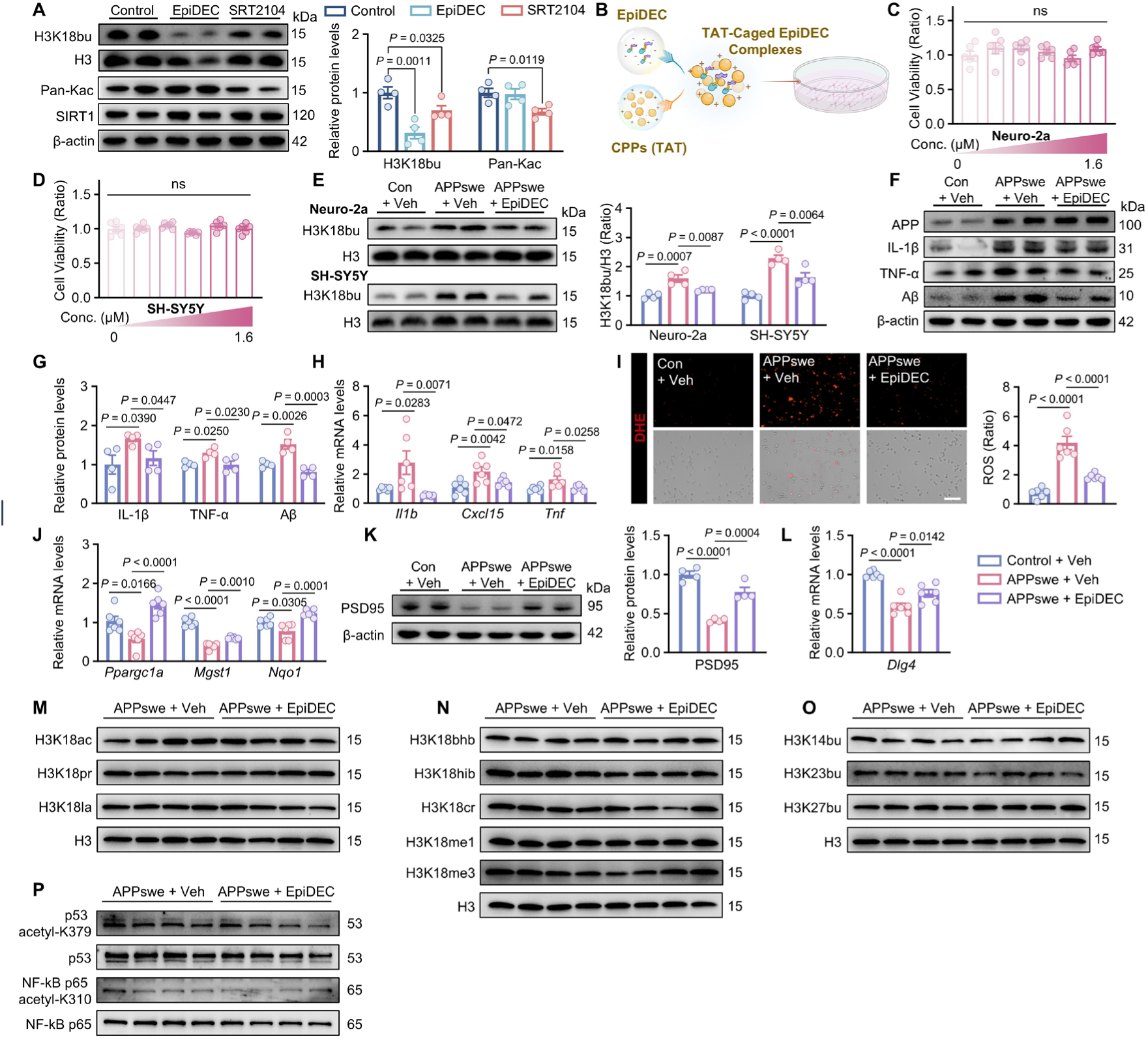
EpiDEC attenuates AD-related cellular phenotypes via H3K18 debutyrylation. (**A**) Immunoblot analysis and quantification of H3K18bu and histone lysine acetylation (Kac) in Neuro-2a cell lysates treated with EpiDEC or the SIRT1 ligand SRT2104 at the same concentration and for the same duration. n = 4 per group. (**B**) Experimental scheme for EpiDEC treatment in cells. (**C** and **D**) Cell viability assessed by MTT assay in Neuro-2a (C) and SH-SY5Y (D) cells treated with increasing concentrations of EpiDEC. n = 6 per group. (**E**) Immunoblot analysis and quantification showing EpiDEC-induced H3K18 debutyrylation in APPswe-expressing Neuro-2a and SH-SY5Y cells. n = 4 per group. (**F** and **G**) Immunoblot analysis (F) and quantification (G) of Aβ, IL-1β and TNF-α. (**H**) qPCR analysis of mRNA levels of *Il1b*, *Cxcl15* and *Tnf*. n = 6 per group. (**I**) Representative DHE staining images and quantification of ROS levels. n = 6 per group. (**J**) qPCR analysis of mRNA levels of *Ppargc1a*, *Mgst1* and *Nqo1*. n = 6 per group. (**K**) Immunoblot analysis and quantification of PSD95. n = 4 per group. (**L**) qPCR analysis of mRNA levels of *Dlg4*. n = 6 per group. (**M-P**) Off-target evaluation of EpiDEC across histone H3 modifications, including reported SIRT-regulated modifications at H3K18 (M), other modifications at H3K18 (N), butyrylation at additional lysine residues on histone H3 (O), and acetylation of representative non-histone SIRT1 substrates (P).

**Figure S7.**
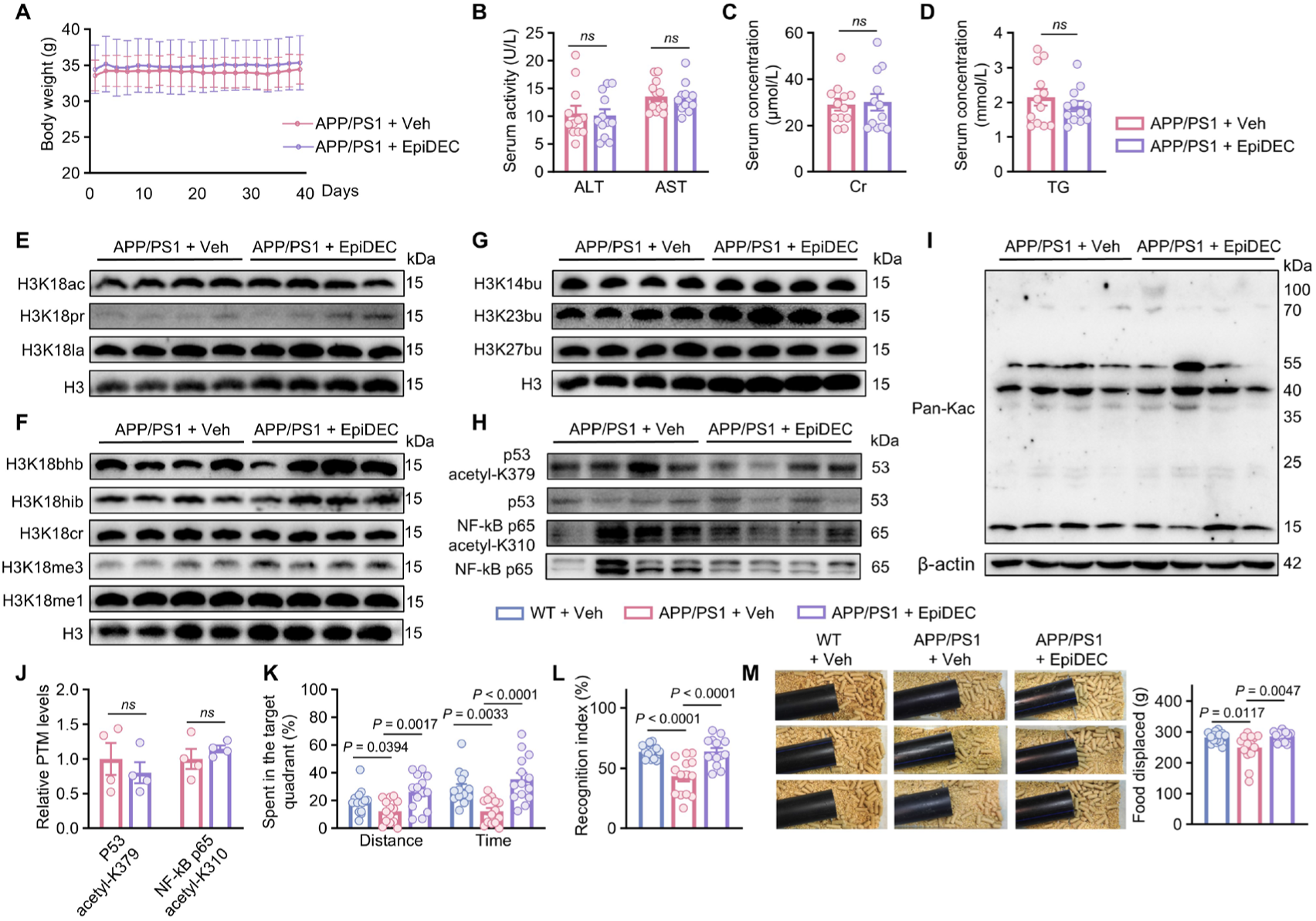
Comprehensive evaluation of *in vivo* safety, behavior and off-target effects of EpiDEC. (**A**) Body weight changes over 40 days during treatment and behavioral testing in APP/PS1 mice receiving vehicle or EpiDEC. n = 14 per group. **(B-D)** Serum ALT and AST activity (B), creatinine (Cr) (C) and triglyceride (TG) (D) levels in APP/PS1 mice treated with vehicle or EpiDEC. n = 12 per group. **(E-I)** Off-target evaluation of EpiDEC across histone H3 modifications, including reported SIRT-regulated modifications at H3K18 (E), other modifications at H3K18 (F), butyrylation at additional lysine residues on histone H3 (G), acetylation of representative non-histone SIRT1 substrates (H), and global acetylation (I) in tissue lysates. **(J)** Quantification of relative p53 K379 and NF-kB p65 K310 acetylation levels shown in (H), n = 4 per group. **(K)** Distance and time spent in the target quadrant in the Morris water maze in wild-type and APP/PS1 mice treated with vehicle or EpiDEC. **(L)** Recognition index in the novel object recognition test. **(M)** Representative images of the burrowing test and quantification of displaced food weight. n = 14 mice per group for behavioral experiments.

**Figure S8.**
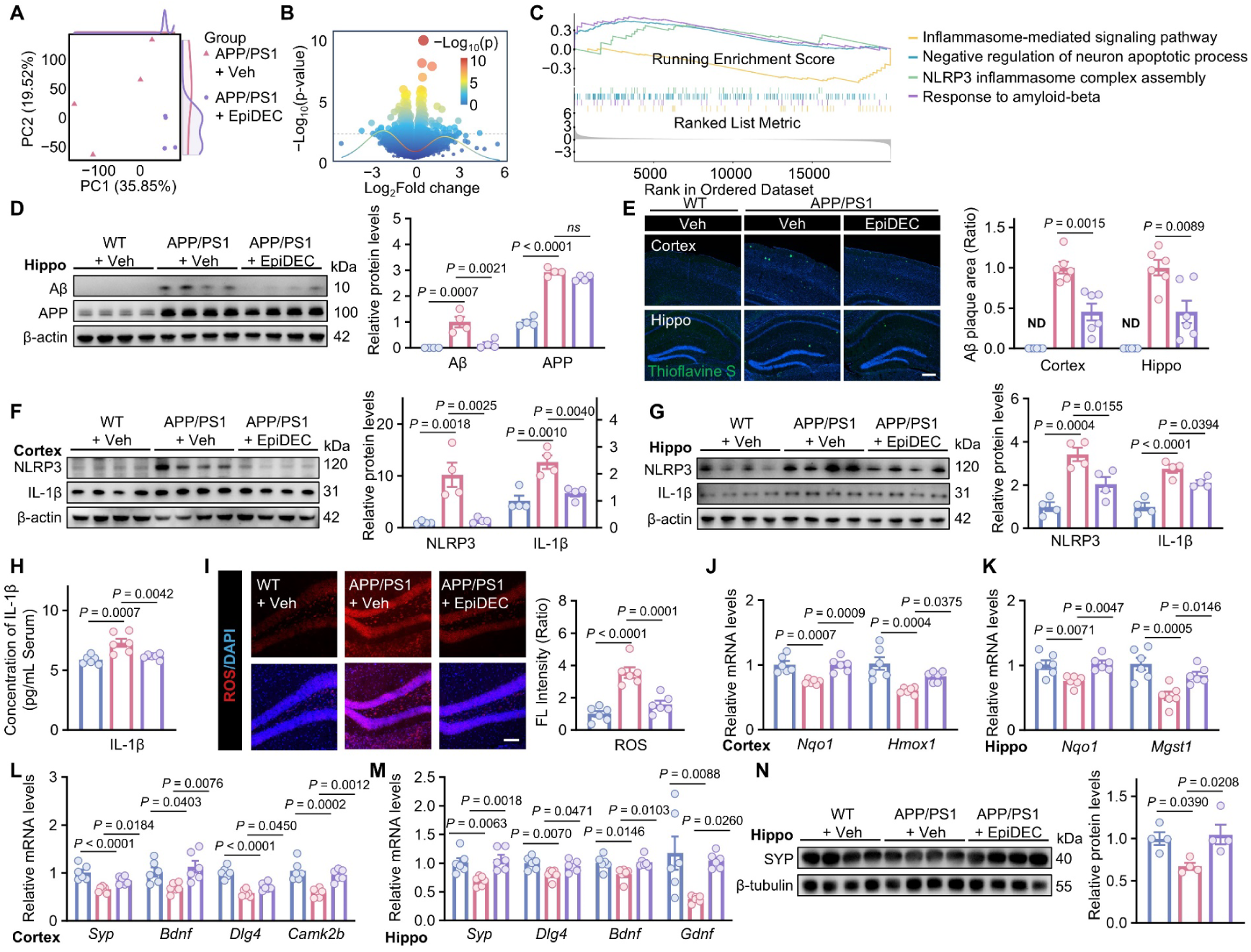
EpiDEC treatment ameliorates AD pathology via H3K18 debutyrylation. (**A**) Principal component analysis (PCA) of transcriptomic profiles from APP and EpiDEC-treated groups. (**B**) Volcano plot showing differentially expressed genes between APP and EpiDEC-treated groups. (**C**) Gene set enrichment analysis (GSEA) showing enrichment of selected pathways. (**D**) Immunoblot analysis and quantification of Aβ and APP in the hippocampus across three groups. n = 4 per group. (**E**) Representative Thioflavin S staining images and quantification of Aβ plaques areas in the cortex and hippocampus. n = 6 per group. (**F** and **G**), Immunoblot analysis and quantification of IL-1β and NLRP3 in the cortex (**F**) and hippocampus (**G**). n = 4 per group. (**H**) Serum IL-1β levels measured by ELISA. n = 6 per group. (**I**) Representative DHE staining images and quantification of ROS levels in the hippocampus. n = 6 per group. Scale bars, 50 μm. (**J**) qPCR analysis of mRNA levels of *Nqo1* and *Hmox1* in the cortex. n = 6 per group. (**K**) qPCR analysis of mRNA levels of *Nqo1* and *Mgst1* in the hippocampus. n = 6 per group. (**L**) qPCR analysis of mRNA levels of *Syp*, *Bdnf*, *Dlg4* and *Camk2b* in the cortex. n = 6 per group. (**M**) qPCR analysis of mRNA levels of *Syp*, *Dlg4*, *Bdnf* and *Gdnf* in the hippocampus. n = 6 per group. (**N**) Immunoblot analysis and quantification of synaptophysin (SYP) in the hippocampus. n = 4 per group.

**Figure S9.**
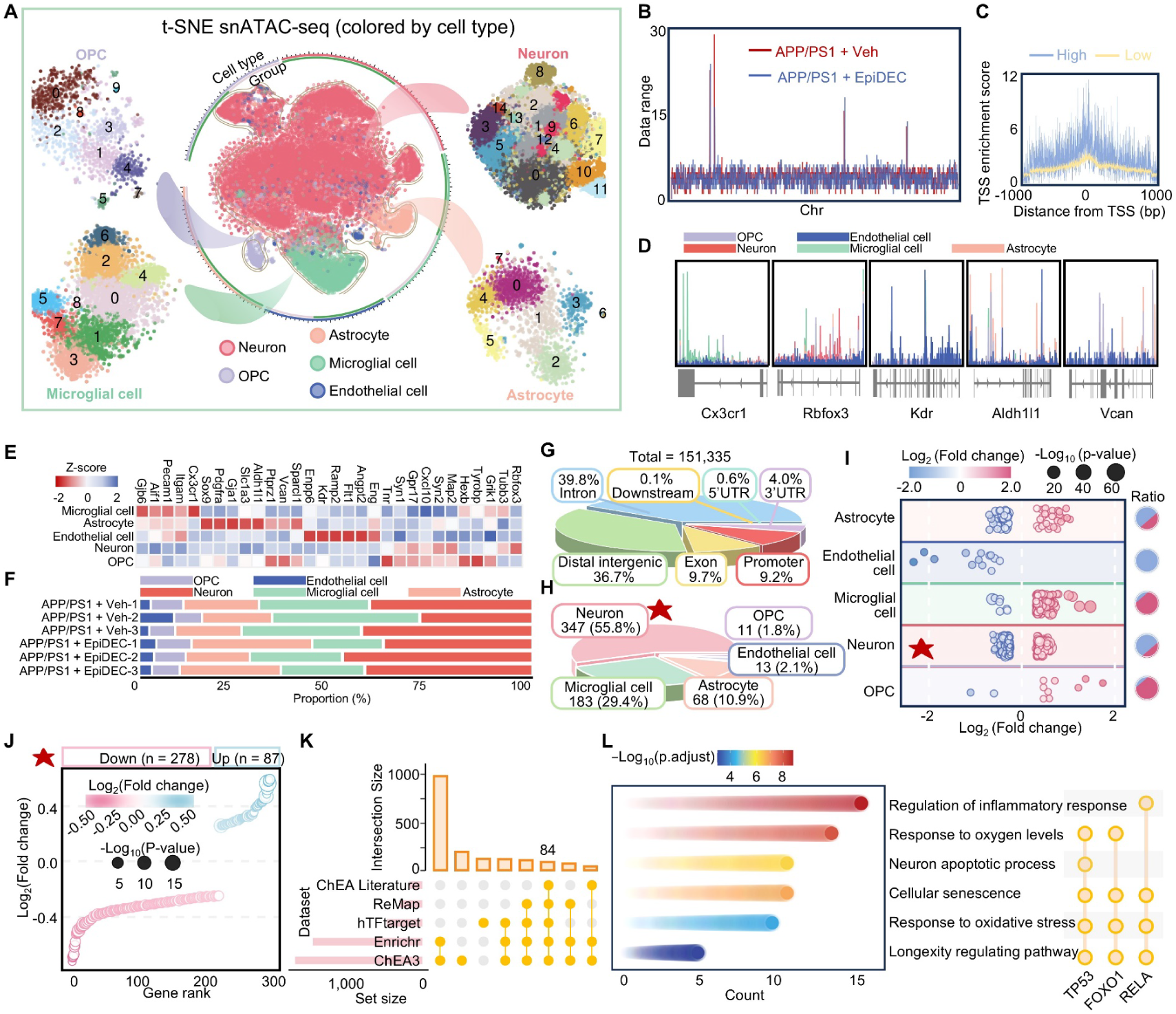
snATAC-seq identifies EpiDEC-associated changes in chromatin accessibility and inferred gene activity. (**A**) Scatter plot showing snATAC-based cell type annotation and t-SNE dimensionality reduction. (**B**) Visualization of the average peak intensity across the genomes of the brains from APP/PS1 and APP/PS1 + EpiDEC mice. (**C**) Visualization of the distribution of relative distances between peaks and TSSs. (**D**) Visualization of marker gene-associated peaks across major cell types. (**E**) Heatmap showing gene activity of marker genes across major cell types. (**F**) Stacked bar plot showing the relative proportions of major cell types in each sample. (**G**) Pie chart showing the genomic distribution of peaks. (**H**) Pie chart showing the number of potential differentially accessible genes (DAGs) across major cell types. (**I**) Scatter plot showing the number distribution of differentially accessible genes (DAGs) across major cell types. (**J**) Scatter plot showing the distribution of neuron-associated DAGs. (**K**) Integrative plot showing high-confidence transcription factors associated with neuron-associated DAGs. (**L**) GO enrichment analysis showing biological pathways enriched for these transcription factors.

**Figure S10.**
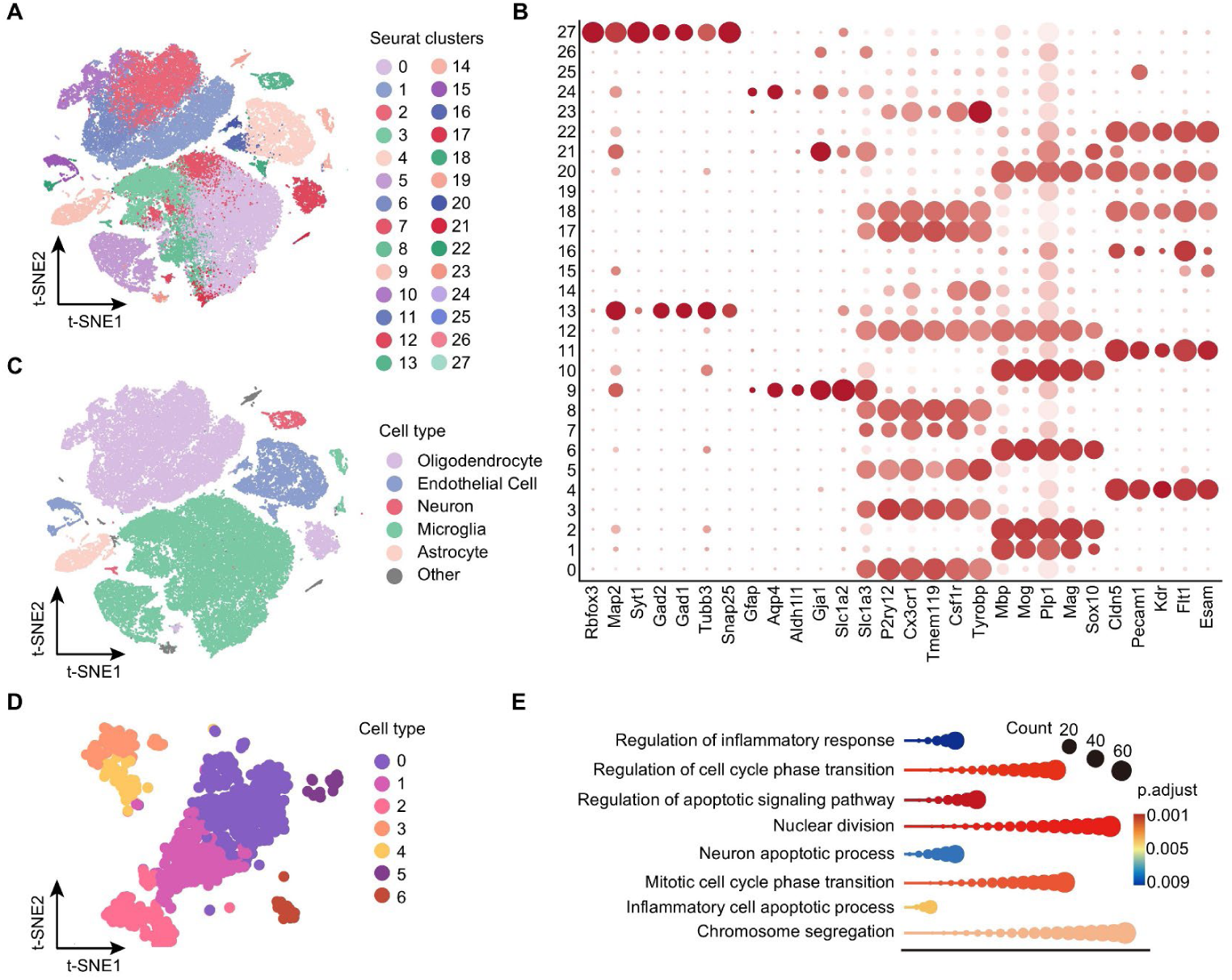
scRNA-seq revealed that EpiDEC significantly altered the transcriptional levels of genes involved in inflammation, oxidative stress, and neuronal apoptosis. (**A**) The scatter plot shows the t-SNE distribution of all cell clusters after single-cell sequencing-based clustering. (**B**) The dot plot shows the major marker genes of all cell clusters. (**C**) The scatter plot shows the t-SNE distribution of the major cell types after annotation. (**D**) The scatter plot shows the major cell types identified after neuronal subtype analysis. (**E**) GO analysis visualization shows the biological pathways significantly enriched among the differentially expressed genes in neurons identified by single-cell differential gene expression analysis.

**Table S1.**
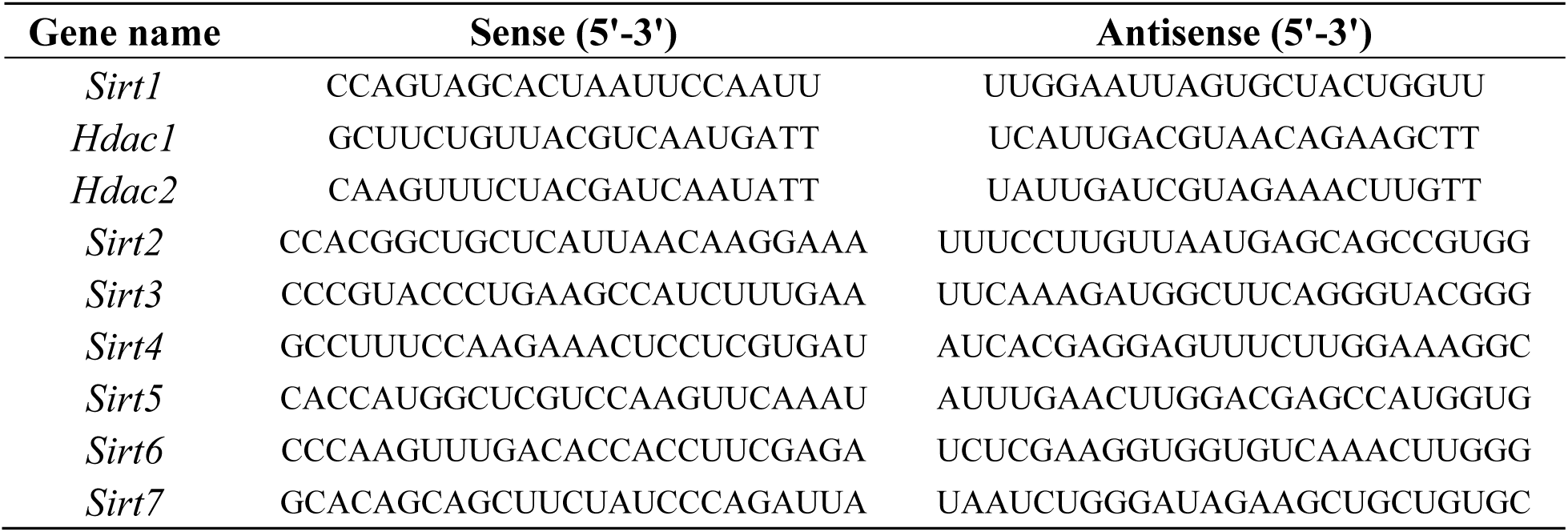
siRNA sequence used in this study.

**Table S2.**
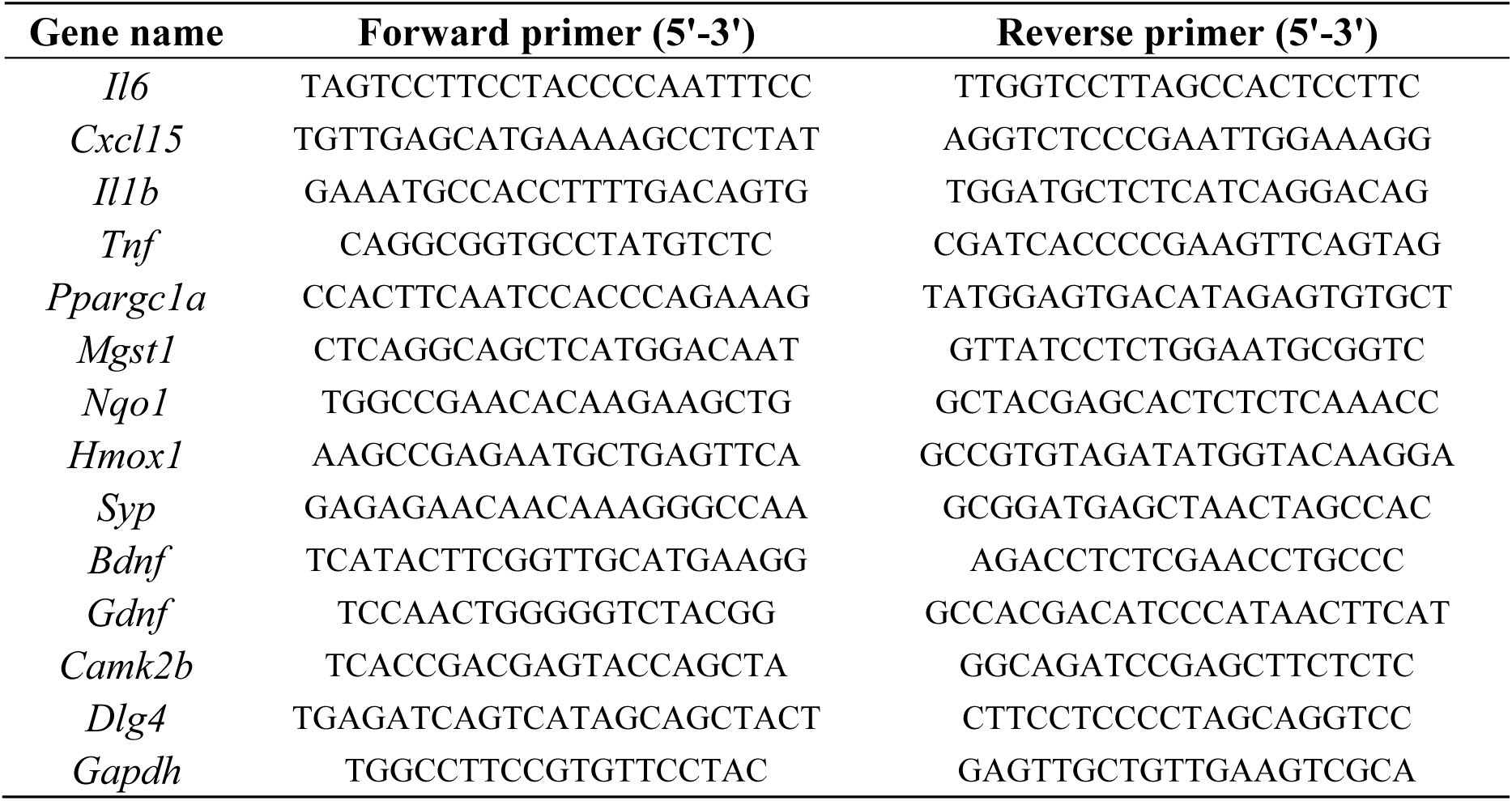
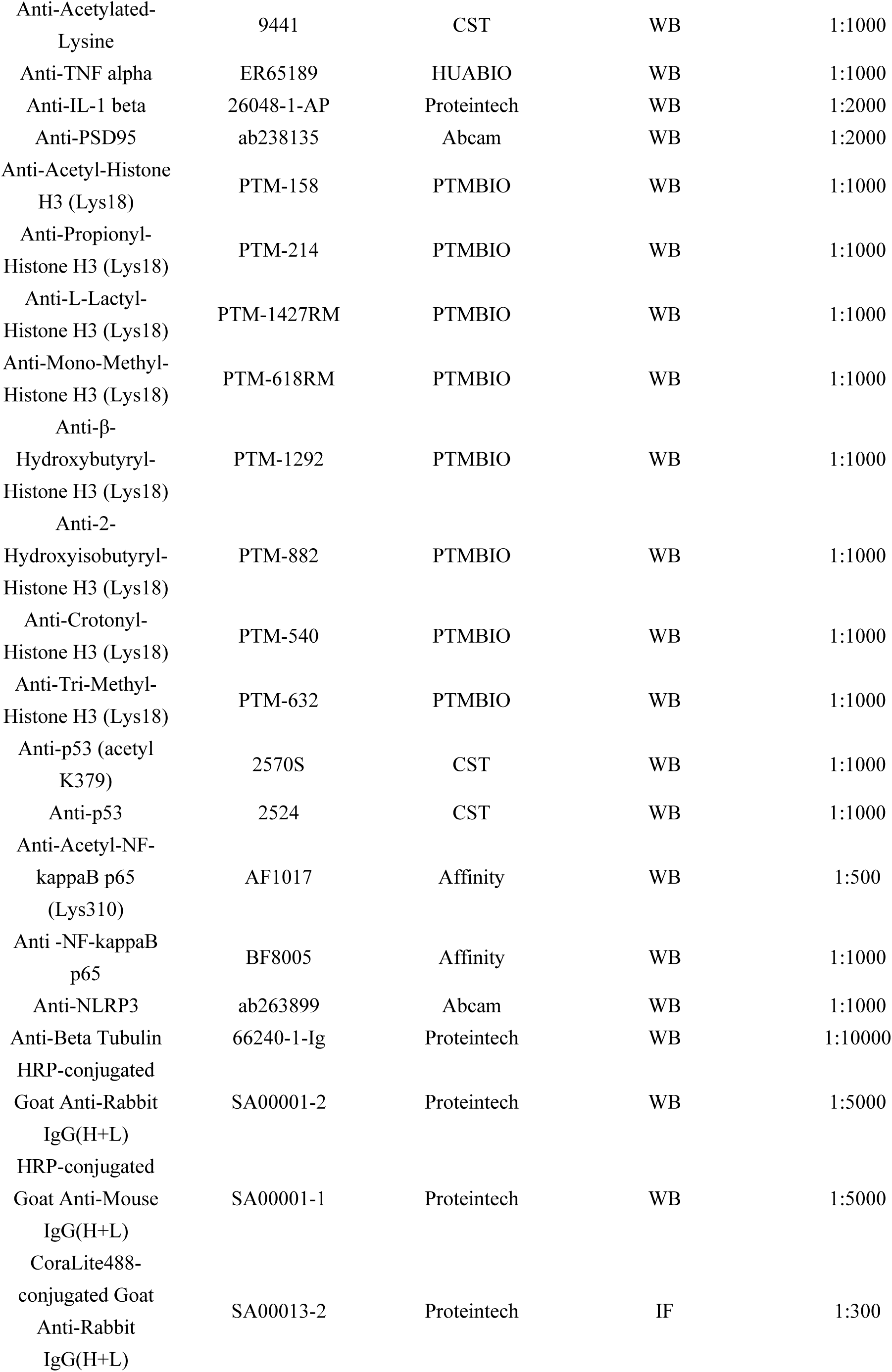
The specific primer sequences for qRT-PCR.

**Table S3.** The primary and secondary antibodies used in the study.

| **Primary antibody** | **Catalog No.** | **Source** | **Usage** | **Dilution** |
|---|---|---|---|---|
| Anti-Butyryllysine | PTM-301RM | PTMBIO | IF/WB | 1:100(IF)<br>1:1000(WB) |
| Anti-Histone H3 | 17168-1-AP | Proteintech | IF/WB/PLA/IP | 1:5000(WB)<br>1:600(IF/PLA) |
| Anti-Butyryl-Histone H2B (Lys20) | PTM-316 | PTMBIO | WB | 1:1000 |
| Anti-Histone H2B | PTM-1006 | PTMBIO | WB | 1:1000 |
| Anti-Butyryl-Histone H3 (Lys14) | PTM-334RM | PTMBIO | WB | 1:1000 |
| Anti-Butyryl-Histone H3 (Lys23) | PTM-307 | PTMBIO | WB | 1:1000 |
| Anti-Butyryl-Histone H3 (Lys27) | PTM-315 | PTMBIO | WB | 1:1000 |
| Anti-Histone H3 (butyryl K18) | ab241458 | Abcam | IF/WB | 1:2500(WB)<br>1:100(IF) |
| Anti-Butyryl-Histone H3 (Lys18) | PTM-331 | PTMBIO | CUT&Tag | \ |
| Anti-Beta Actin | 66009-1-Ig | Proteintech | WB | 1:5000 |
| Anti-APP/Beta Amyloid | 25524-1-AP | Proteintech | WB | 1:1000 |
| Anti-SIRT1 | 9475 | CST | WB/IP | 1:1000(WB) |
| Anti-HDAC1 | 10197-1-AP | Proteintech | WB | 1:8000 |
| Anti-HDAC2 | 12922-3-AP | Proteintech | WB | 1:5000 |
| Anti-SIRT2 | 19655-1-AP | Proteintech | WB | 1:5000 |
| Anti-SIRT3 | 10099-1-AP | Proteintech | WB | 1:1000 |
| Anti-SIRT4 | 28148-1-AP | Proteintech | WB | 1:2000 |
| Anti-SIRT5 | 15122-1-AP | Proteintech | WB | 1:2000 |
| Anti-SIRT6 | 67510-1-Ig | Proteintech | WB | 1:2000 |
| Anti-SIRT7 | 12994-1-AP | Proteintech | WB | 1:2000 |
| Anti-FLAG | 66008-4-Ig | Proteintech | IP/WB/IF/PLA | 1:5000(WB)<br>1:300(IF/PLA) |
| Normal Rabbit IgG | 2729 | CST | IP | \ |
| Normal Mouse IgG | 68860 | CST | IP/CUT&Tag | \ |
| Anti-beta-Amyloid | 8243 | CST | WB | 1:500 |
| Anti-Synaptophysin | 17785-1-AP | Proteintech | WB | 1:5000 |
| Anti-BDNF | 25699-1-AP | Proteintech | WB | 1:500 |
| Anti-IBA1 | 019-19741 | FUJIFILM Wako Pure Chemical Corporation | IF | 1:500 |
| Anti-NeuN | ab177487 | Abcam | IF | 1:100 |
| CoraLite488-conjugated Goat Anti-Mouse IgG(H+L) | SA00013-1 | Proteintech | IF | 1:300 |
| CoraLite594–conjugated Goat Anti-Rabbit IgG(H+L) | SA00013-4 | Proteintech | IF | 1:300 |

IF-Immunofluorescence; WB-Western Blot; PLA-Proximity Ligation Assay; IP-Immunoprecipitation

### Chemical synthesis

All starting materials, solvents, and reagents used were obtained from commercial sources and used without further purification. Anhydrous solvents were purchased commercially and stored over molecular sieves. Reactions were monitored by thin-layer chromatography (TLC) using pre-coated silica gel plates GF-254. All DNA oligonucleotides were synthesized based on standard phosphoramidite solid-phase synthesis by GenScript Corporation. Proton (^1^H) and carbon (^13^C) nuclear magnetic resonance (NMR) spectra were recorded on the Bruker AVANCE NEO 600 spectrometer, with chemical shifts referenced to residual deuterated solvent peaks. Chemical shifts (δ) are reported in parts per million (ppm), coupling constants (J) are given in Hertz (Hz). Signal multiplicities are designated as follows: s (singlet), d (doublet), dd (doublet of doublets), t (triplet), q (quartet) and m (multiplet). Mass measurements for high-resolution mass spec (HRMS) and low-resolution mass (LRMS) were performed on an Agilent 6230 TOF. High performance liquid chromatography (HPLC) and DNA Purification was performed by Nexera LC-40 with a PDA detector; Ultimate UHPLC AQ-C18, 1.8μm, 3.0×150mm.

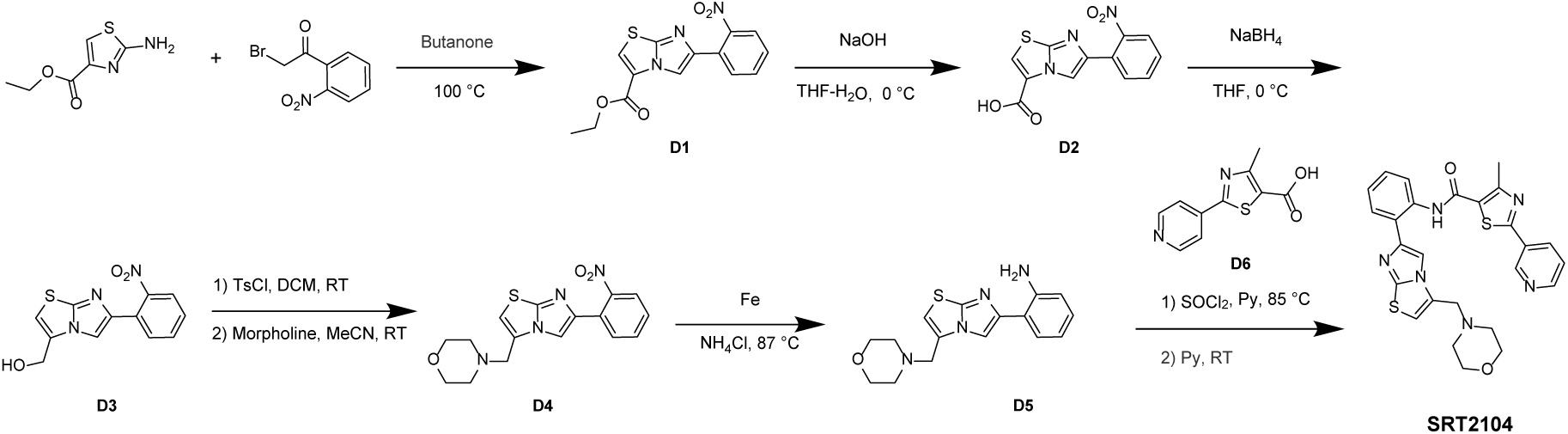

**Scheme S1:** Synthesis of SRT2104.

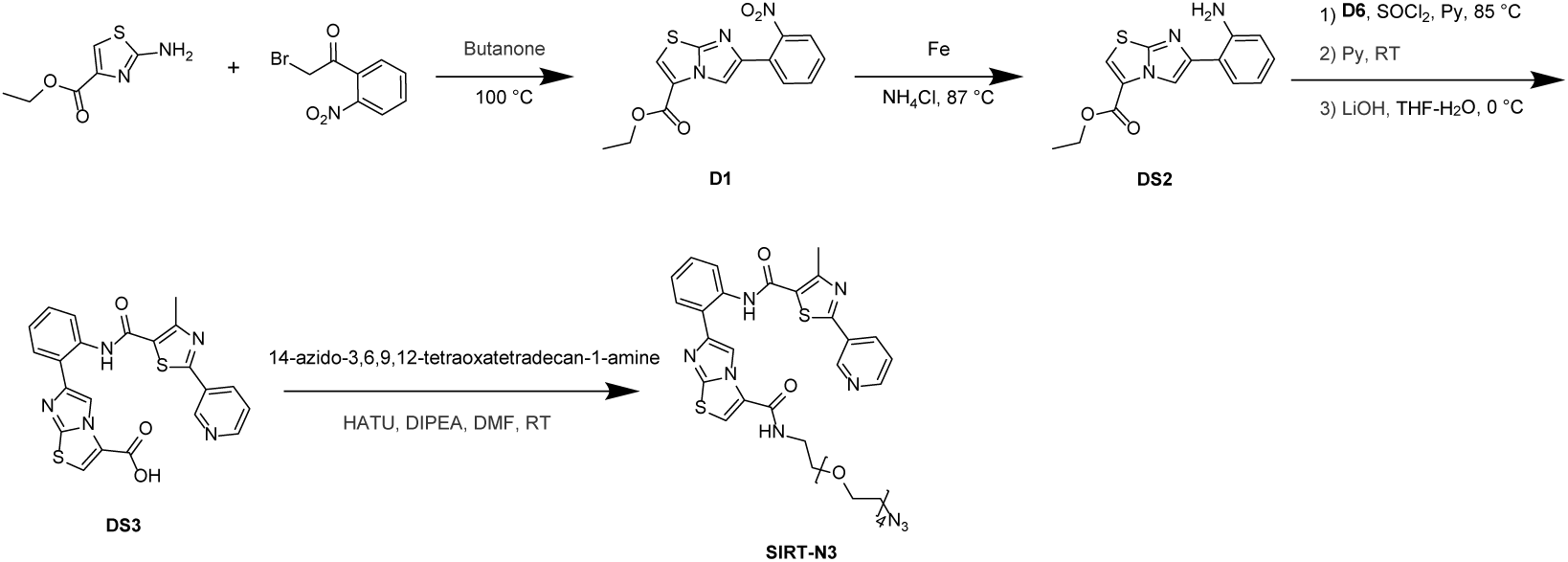

**Scheme S2:** Synthesis of SIRT-N3.

### Synthesis of SRT2104

**Synthesis of ethyl 6-(2-nitrophenyl)imidazo[2,1-*b*]thiazole-3-carboxylate (D1):**

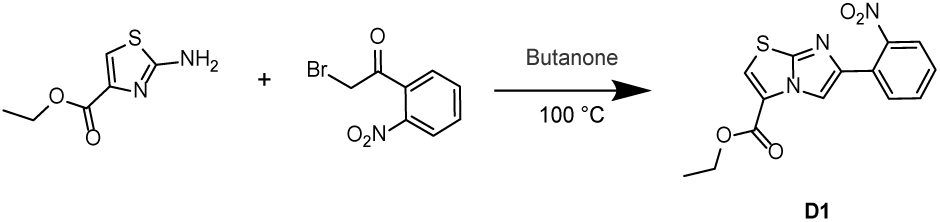

To a solution of Ethyl 2-aminothiazole-4-carboxylate (4.20 g, 24.39 mmol, 1.0 equiv.) in butanone (30 mL) was added 2-bromo-2’-nitroacetophenone (5.95 g, 24.39 mmol, 1.0 equiv.), and the resulting reaction mixture was refluxed at 100 °C for 12 h. The reaction solution was filtered to remove insoluble solid impurities, and the filtrate was concentrated under reduced pressure. The residue was further purified by column chromatography on silica gel to produce compound **D1** (5.76 g, 74.4%) as a pale yellow solid.

**^1^H NMR** (600 MHz, DMSO-*d_6_*) δ 8.38 (s, 1H), 8.31 (s, 1H), 7.93 (d, *J* = 7.8 Hz, 1H), 7.82 (d, *J* = 8.0 Hz, 1H), 7.70 (t, *J* = 7.6 Hz, 1H), 7.56 (t, *J* = 7.7 Hz, 1H), 4.42 (q, *J* = 7.1 Hz, 2H), 1.38 (t, *J* = 7.1 Hz, 3H).

**ESI-MS (^+^)**: m/z calculated for C_14_H_11_N_3_O_4_S [M+H]^+^: 318.0; found m/z = 318.05 [M+H]^+^

**Synthesis of 6-(2-nitrophenyl)imidazo[2,1-*b*]thiazole-3-carboxylic acid (D2):**

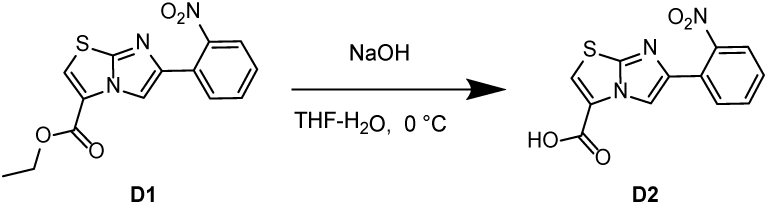

To a solution of **D1** (1.00 g, 3.15 mmol, 1.0 equiv.) in a mixture of THF and H₂O (1:1, v/v, 10 mL) was added NaOH (505.0 mg, 12.61 mmol, 4.0 equiv.) at 0 °C, and the mixture was stirred at room temperature overnight. THF was then evaporated in vacuo, and the aqueous phase was quickly washed with DCM (20 mL × 2). The aqueous phase was acidified with 6 M HCl, and the resulting solid was filtered off, washed with water and dried in vacuo to produce the compound **D2** (807.4 mg, 88.6%) as a deep yellow solid. The product was used without further purification.

**^1^H NMR** (600 MHz, DMSO-*d_6_*) δ 14.12 (s, 1H), 8.38 (s, 1H), 8.24 (s, 1H), 7.94 (d, *J* = 7.8 Hz, 1H), 7.82 (d, *J* = 8.1 Hz, 1H), 7.69 (t, *J* = 7.6 Hz, 1H), 7.58 – 7.52 (m, 1H).

**ESI-MS (^+^)**: m/z calculated for C_12_H_7_N_3_O_4_S [M+H]^+^: 290.0; found m/z = 290.02 [M+H]^+^

**Synthesis of (6-(2-nitrophenyl)imidazo[2,1-*b*]thiazol-3-yl)methanol (D3):**

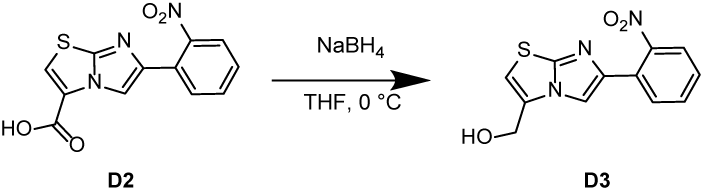

To a solution of **D2** (2.00 g, 6.91 mmol, 1.0 equiv.) in dry THF (20 mL) was added N-methylmorpholine (1.05 g, 10.37 mmol, 1.5 equiv.). The mixture was stirred at 0 °C for 5 minutes, followed by the addition of isobutyl chloroformate (0.94 g, 6.91 mmol, 1.0 equiv.), and the resulting mixture was stirred at 0 °C for 3 h. The reaction progress was monitored by TLC until complete consumption of the starting material was observed. Subsequently, 10 mL of a solution of NaBH₄ (392.4 mg, 10.37 mmol, 1.5 equiv.) was slowly added dropwise, and the mixture was stirred at 0 °C for 1 h before being allowed to warm to room temperature and stirred for an additional 1 h. The solvent was removed by concentration in vacuo and extracted with DCM (20 mL × 3). The combined organic phases were dried over anhydrous sodium sulfate, filtered, and the filtrate was concentrated under reduced pressure. The residue was purified by column chromatography on silica gel to afford compound **D3** (0.81 g, 42.6%) as a pale yellow solid.

**^1^H NMR** (600 MHz, CDCl_3_) δ 7.89 (d, J = 7.9 Hz, 1H), 7.77 (s, 1H), 7.70 (d, J = 8.0 Hz, 1H), 7.60 (t, J = 7.6 Hz, 1H), 7.44 (td, J = 7.7, 1.4 Hz, 1H), 6.90 (s, 1H), 4.70 (s, 2H).

**ESI-MS (^+^)**: m/z calculated for C_12_H_9_N_3_O_3_S [M+H]^+^: 276.0; found m/z = 276.04 [M+H]^+^

**Synthesis of 4-((6-(2-nitrophenyl)imidazo[2,1-*b*]thiazol-3-yl)methyl)morpholine (D4):**

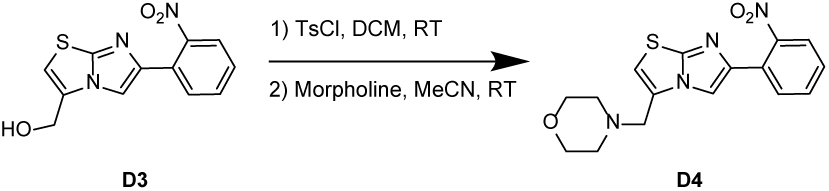

To a solution of **D3** (310.0 mg, 1.13 mmol, 1.0 equiv.) in DCM (20 mL) was added triethylamine (TEA, 170.9 mg, 1.69 mmol, 1.5 equiv.) and 4-Dimethylaminopyridine (13.8 mg, 112.61 μmol, 0.1 equiv.), followed by p-toluenesulfonyl chloride (TsCl, 429.4 mg, 2.25 mmol, 2.0 equiv.) at 0 °C. The resulting mixture was stirred at room temperature for 3 h. Then the reaction progress was monitored by TLC until complete consumption of the starting material. Upon completion, the reaction was quenched with sodium bicarbonate, and the mixture was extracted with DCM (20 mL × 3). The combined organic phases were washed with saturated citric acid solution and saturated brine, dried over anhydrous sodium sulfate, and filtered to produce p-Toluenesulphonic acid ester intermediates. To a solution crude material in acetonitrile (10 mL) was added triethylamine (TEA, 0.2 mL) followed by morpholine (117.58 mg, 1.35 mmol, 1.2 equiv.). The resulting mixture was stirred at room temperature for 18 h. Upon completion, the reaction was quenched with water, and the mixture was extracted with DCM (10 mL × 3). The combined organic phases were washed with saturated citric acid solution and saturated brine, dried over anhydrous sodium sulfate, and filtered. The residue was purified by column chromatography on silica gel to produce **D4** (195.4 mg, 63.0%) as a deep orange solid.

**^1^H NMR** (600 MHz, CDCl_3_) δ 7.94 (d, *J* = 7.8 Hz, 1H), 7.89 (s, 1H), 7.65 (d, *J* = 8.0 Hz, 1H), 7.59 (t, *J* = 7.6 Hz, 1H), 7.41 (t, *J* = 7.7 Hz, 1H), 6.66 (s, 1H), 3.74 (t, *J* = 4.6 Hz, 4H), 3.64 (s, 2H), 2.50 (s, 4H).

**ESI-MS (^+^)**: m/z calculated for C_16_H_16_N_4_O_3_S [M+H]^+^: 345.1; found m/z = 345.10 [M+H]^+^

**Synthesis of 2-(3-(morpholinomethyl)imidazo[2,1-*b*]thiazol-6-yl)aniline (D5):**

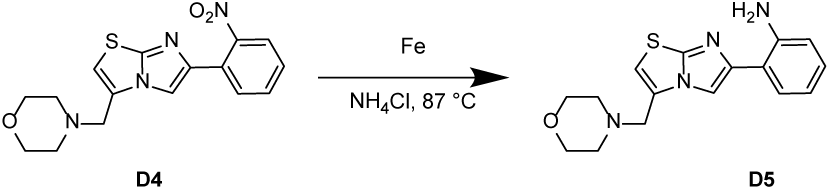

To a solution of **D4** (200.0 mg, 580.74 µmol, 1.0 equiv.) in a mixture of saturated ammonium chloride and ethanol (1:1, v/v, 5 mL) was added reduced iron powder (81.0 mg, 1.45 mmol, 2.5 equiv.). The resulting mixture was refluxed and stirred at 87 °C for 3 h. After the reaction was completed, the mixture was filtered while hot. To the filtrate was added 30 mL of water, and the mixture was extracted with EA (30 mL × 3). The combined organic phases were washed with saturated brine, dried over anhydrous sodium sulfate, and filtered. The solvent was removed by concentration in vacuo, and the residue was purified by column chromatography on silica gel to afford **D5** (159.2 mg, 87.0%) as a brown product.

**^1^H NMR** (600 MHz, DMSO-*d_6_*) δ 8.10 (s, 1H), 7.47 (d, *J* = 7.8 Hz, 1H), 7.14 (s, 1H), 6.99 – 6.95 (m, 1H), 6.71 (d, *J* = 8.0 Hz, 1H), 6.56 (t, *J* = 7.4 Hz, 1H), 6.14 (s, 2H), 3.70 (s, 2H), 3.58 (t, *J* = 4.5 Hz, 4H), 2.47 (t, *J* = 4.6 Hz, 4H).

**ESI-MS (^+^)**: m/z calculated for C_16_H_18_N_4_OS [M+H]^+^: 315.1; found m/z = 315.13 [M+H]^+^

### Synthesis of SRT2104

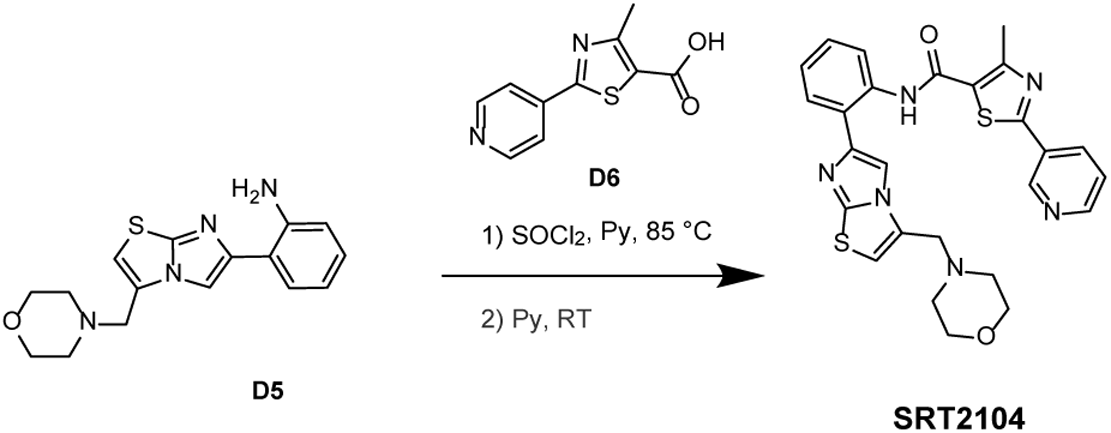

To a solution of commercially available 4-methyl-2-(pyridin-3-yl)thiazole-5-carboxylic acid (**D6**) (160.0 mg, 726.46 µmol, 1.0 equiv.) was dissolved in thionyl chloride (5 mL), and the mixture was heated and stirred at 85 °C for 3 h until it became clear. The reaction mixture was concentrated in vacuo to afford the corresponding acid chloride compound, which was set aside for the next step.

The above-prepared acid chloride was dissolved in dry pyridine (5 mL), and added dropwise to a solution of 2-(3-(morpholinomethyl)imidazo[2,1-b]thiazol-6-yl)aniline (**D5**) (150.0 mg, 477.09 µmol, 1.0 equiv.) in dry THF (10 mL) at 0 °C. The resulting mixture was allowed to warm to room temperature and stirred for 1 h, then filtered directly. 5 mL of methanol was added to the filter cake, and recrystallization afforded the pure **SRT2104** (114.0 mg, 46.3%) as a light yellow solid.

**^1^H NMR** (600 MHz, CDCl_3_) δ 12.73 (s, 1H), 9.22 (d, *J* = 1.6 Hz, 1H), 8.72 – 8.67 (m, 2H), 8.32 (dt, *J* = 8.0, 2.0 Hz, 1H), 7.97 (s, 1H), 7.62 (dd, *J* = 7.8, 1.6 Hz, 1H), 7.42 (dd, *J* = 7.9, 4.8 Hz, 1H), 7.35 (ddd, *J* = 8.6, 7.3, 1.6 Hz, 1H), 7.14 (td, *J* = 7.5, 1.3 Hz, 1H), 6.74 (s, 1H), 3.74 (t, *J* = 4.6 Hz, 4H), 3.69 (s, 2H), 2.89 (s, 3H), 2.54 (t, *J* = 4.6 Hz, 4H).

**^13^C NMR** (151 MHz, CDCl_3_) δ 163.76, 159.95, 158.02, 151.38, 148.44, 147.98, 146.48, 136.61, 133.95, 129.57, 128.93, 128.60, 128.23, 126.64, 123.99, 123.84, 121.57, 121.29, 110.58, 109.48, 77.37, 77.16, 76.95, 66.91, 55.80, 53.51, 17.72.

**ESI-MS (^-^)**: m/z calculated for C_26_H_24_N_6_O_2_S_2_ [M-H]^-^: 515.1; found m/z = 515.13 [M-H]^-^

### Synthesis of SIRT-N3

**Synthesis of ethyl 6-(2-aminophenyl)imidazo[2,1-*b*]thiazole-3-carboxylate (DS2):**

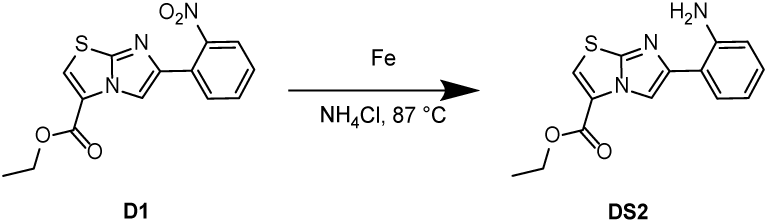

The compound **DS2** was synthesized following the same procedure as **D5** and purified by silica gel chromatography, affording a brown solid in 82.9% yield.

**^1^H NMR** (600 MHz, CDCl_3_) δ 8.27 (s, 1H), 7.73 (s, 1H), 7.49 (d, *J* = 6.9 Hz, 1H), 7.13 – 7.07 (m, 1H), 6.74 (t, *J* = 7.4 Hz, 2H), 4.45 (q, *J* = 7.1 Hz, 2H), 1.44 (t, *J* = 7.1 Hz, 3H).

**ESI-MS (^+^)**: m/z calculated for C_14_H_13_N_3_O_2_S [M+H]^+^: 288.1; found m/z = 288.08 [M+H]^+^ **Synthesis of 6-(2-(4-methyl-2-(pyridin-3-yl)thiazole-5-carboxamido)phenyl)imidazo[2,1-*b*]thiazole-3-carboxylic acid (DS3):**

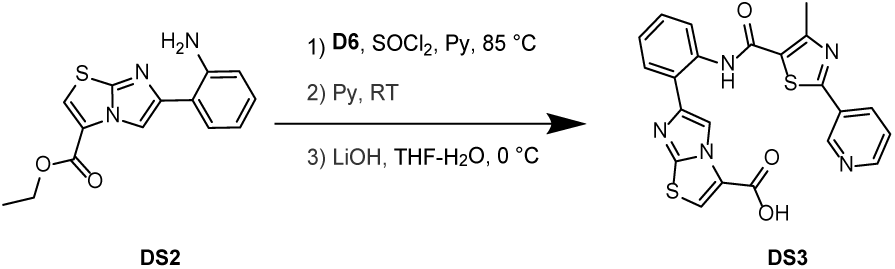

The first two synthetic steps were carried out following the same procedure as **SRT2104**, and the product was obtained as a yellow oily compound after recrystallization in 62.9% yield.

To a solution of the above-obtained ethyl ester compound (1.65 g, 3.37 mmol, 1.0 equiv.) in a mixture of THF and H₂O (1:1, v/v, 20 mL) was added LiOH (145.2 mg, 6.07 mmol, 1.8 equiv.) at 0 °C. The mixture was stirred at this temperature for 30 minutes, and the reaction progress was monitored by TLC until completion. Upon completion, 10 mL of saturated brine was added to the reaction mixture, which was then washed with DCM (20 mL × 3). The aqueous phase was adjusted to the appropriate pH with 6 M HCl, followed by direct filtration. The collected solid was dried in vacuo to give **DS3** (1.20 g, 77.2%) as a dark yellow insoluble solid.

**ESI-MS** (^+^): m/z calculated for C_22_H_15_N_5_O_3_S_2_ [M+H]^+^: 462.1; found m/z = 462.07 [M+H]^+^

### Synthesis of SIRT-N3

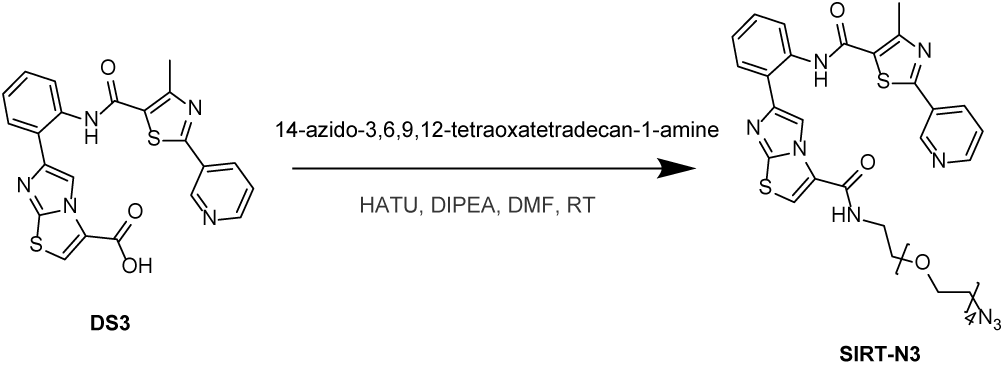

To a solution of 6-(2-(4-methyl-2-(pyridin-3-yl)thiazole-5-carboxamido)phenyl)imidazo[2,1-b]thiazole-3-carboxylic acid (**DS3**) (240.0 mg, 0.52 mmol, 1.2 equiv.) in DMF (10 mL) was added DIPEA (140.0 mg, 1.08 mmol, 2.5 equiv.) followed by HATU (247.0 mg, 0.65 mmol, 1.5 equiv.) sequentially. The mixture was stirred in an ice bath for 30 minutes, and then 14-azido-3,6,9,12-tetraoxatetradecan-1-amine (113.0 mg, 0.43 mmol, 1.0 equiv.) was added. The resulting mixture was stirred at room temperature for more than 6 h. After the reaction mixture was filtered, the filtrate was extracted with EA (20 mL × 3), and the combined organic phases were washed with saturated brine (30 mL × 3). The resulting residue was concentrated in vacuo, and recrystallization afforded the **SIRT-N3** (170.1 mg, 55.58% yield) as a pale yellow solid. This product was used directly for conjugation with nucleic acids without further purification.

**^1^H NMR** (600 MHz, DMSO-*d_6_*) δ 12.68 (s, 1H), 9.18 (s, 1H), 9.00 (t, J = 5.6 Hz, 1H), 8.74 (d, J = 4.8 Hz, 1H), 8.65 (s, 1H), 8.49 (d, J = 8.2 Hz, 1H), 8.36 (d, J = 8.2 Hz, 1H), 8.22 (s, 1H), 7.86 (d, J = 7.8 Hz, 1H), 7.65 – 7.52 (m, 1H), 7.33 (t, J = 7.7 Hz, 1H), 7.18 (t, J = 7.5 Hz, 1H), 3.67 – 3.41 (m, 18H), 3.35 (t, J = 4.9 Hz, 2H), 2.77 (s, 3H).

**^13^C NMR** (151 MHz, DMSO-*d_6_*) δ 163.96, 159.37, 158.07, 157.39, 152.13, 147.84, 147.52, 145.24, 136.08, 134.24, 128.88, 128.43, 127.88, 127.40, 126.61, 124.86, 124.61, 121.80, 121.55, 119.28, 112.65, 70.29, 70.26, 70.24, 70.21, 70.17, 70.15, 69.68, 69.17, 50.46, 40.45, 40.32, 40.18, 40.04, 39.90, 39.76, 39.62, 39.53, 17.72.

**HR-ESI-MS** (^+^): m/z calculated for C_32_H_35_N_9_O_6_S_2_ [M+H]^+^: 706.2224; found m/z = 706.2228 [M+H]^+^

### Oligonucleotide sequence and chemical modifications

The 18-nucleotide oligonucleotide (modified oligo) had the sequence 5′-CTGGGGAGGAGAGGGAAG-3′. All 18 nucleotides were modified with 2′-O-(2-methoxyethyl) (2′-MOE) groups. The cytosine residue at position 1 (C1) was additionally modified with a 5-methyl group (5-methylcytosine, m⁵C). The oligonucleotide contained a fully phosphorothioate (PS)-modified backbone, with PS linkages between adjacent nucleotides. An alkyne functional group was introduced at the 3′ terminus. The oligonucleotide was purified by high-performance liquid chromatography (HPLC) and supplied RNase-free.

### General conjugation method

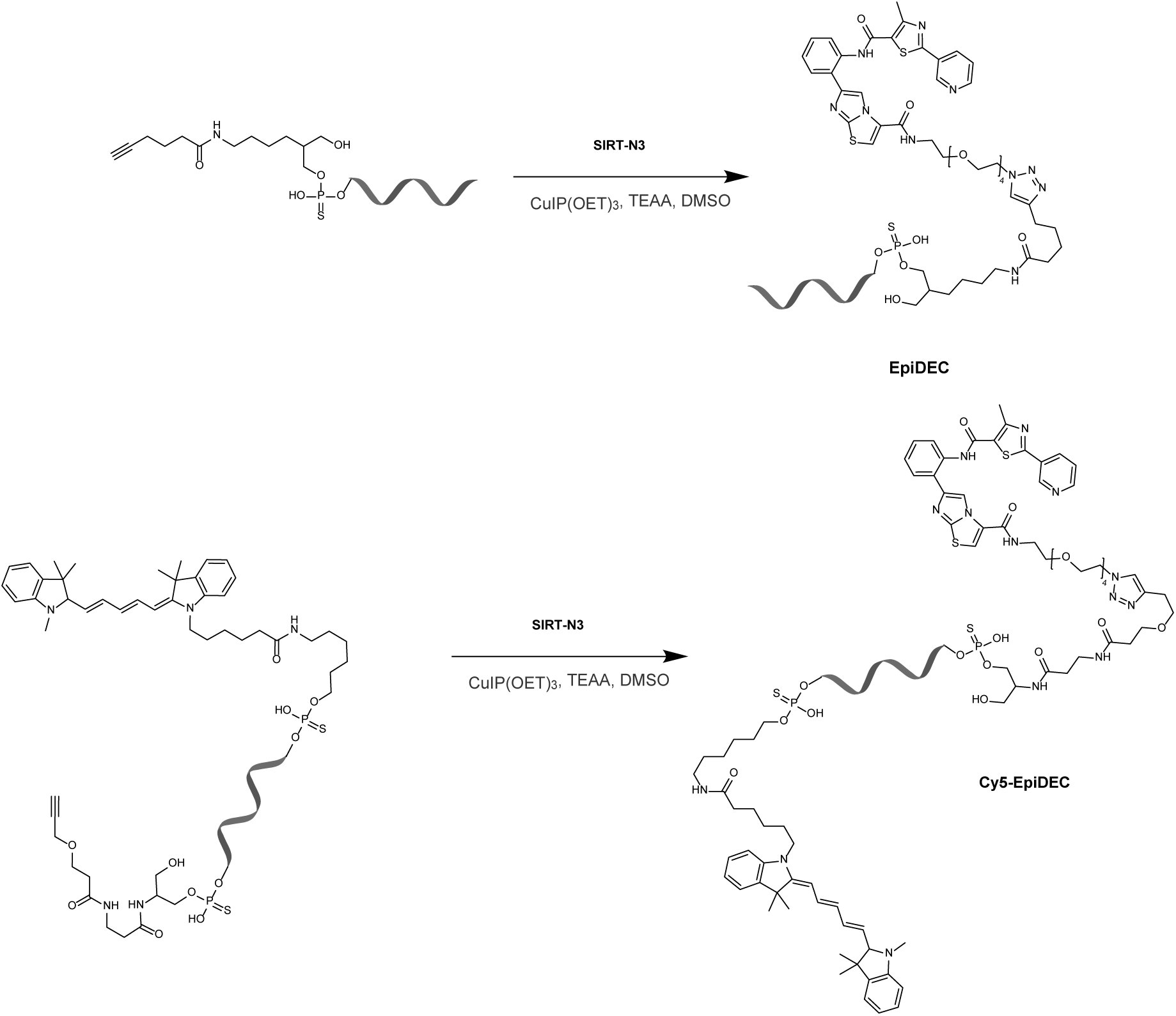

**Scheme S3:** Conjugation of oligonucleotides.

To a solution of the modified oligo in Enzyme-free H_2_O (1 mM, 20 µL, 20 nmol) was added **SIRT-N3** in DMSO (21.5 mM, 20 µL, 430 nmol), triethylammonium acetate (TEAA) buffer (2 M, 2 µL, 4 µmol), and CuIP(OEt)_3_ in DMSO (100 mM, 8 µL, 800 nmol). The mixture was shaken at 40 ℃ for 4 h to afford a mixture.

### Purification of EpiDEC

The reaction mixture was purified using HPLC. HPLC conditions were as follows; Column: Ultimate UHPLC AQ-C18, 1.8μm, 3.0×150mm, Mobile phase: A = 0.1 M TEAA buffer (pH = 7.0), B = Acetonitrile. Gradient: B% =10 over 2 min, 10-95 over 18 min, 95 over 3 min, 95-10 over 0.1 min, 10 over 2 min. Flow rate: 0.5 mL/min, Detection: 254 nm, Column temperature: 35 °C.

### Characterization of products

**^1^H and ^13^C NMR spectra**

**^1^H-NMR spectrum of compound D1**

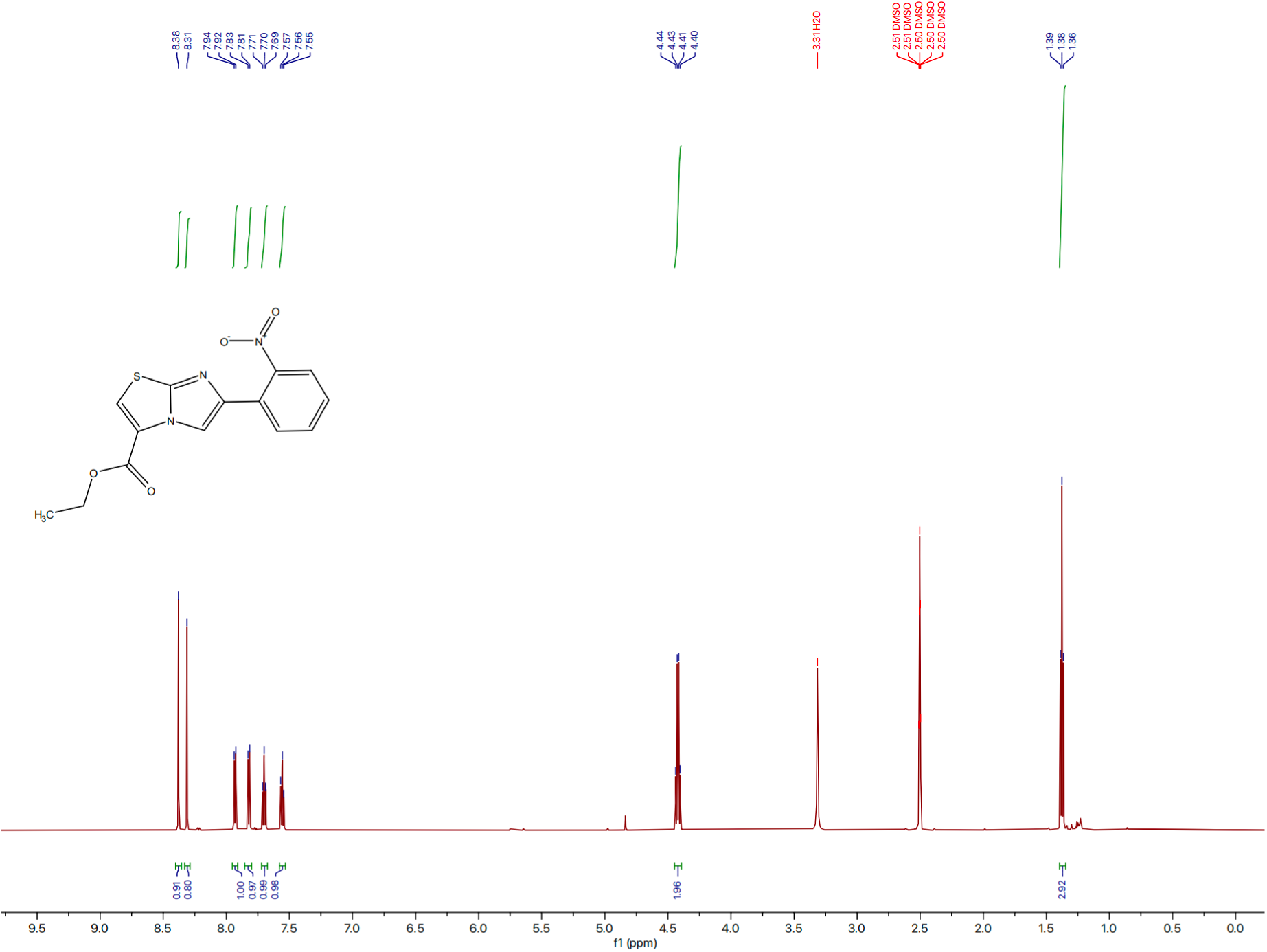

**^1^H-NMR spectrum of compound D2**

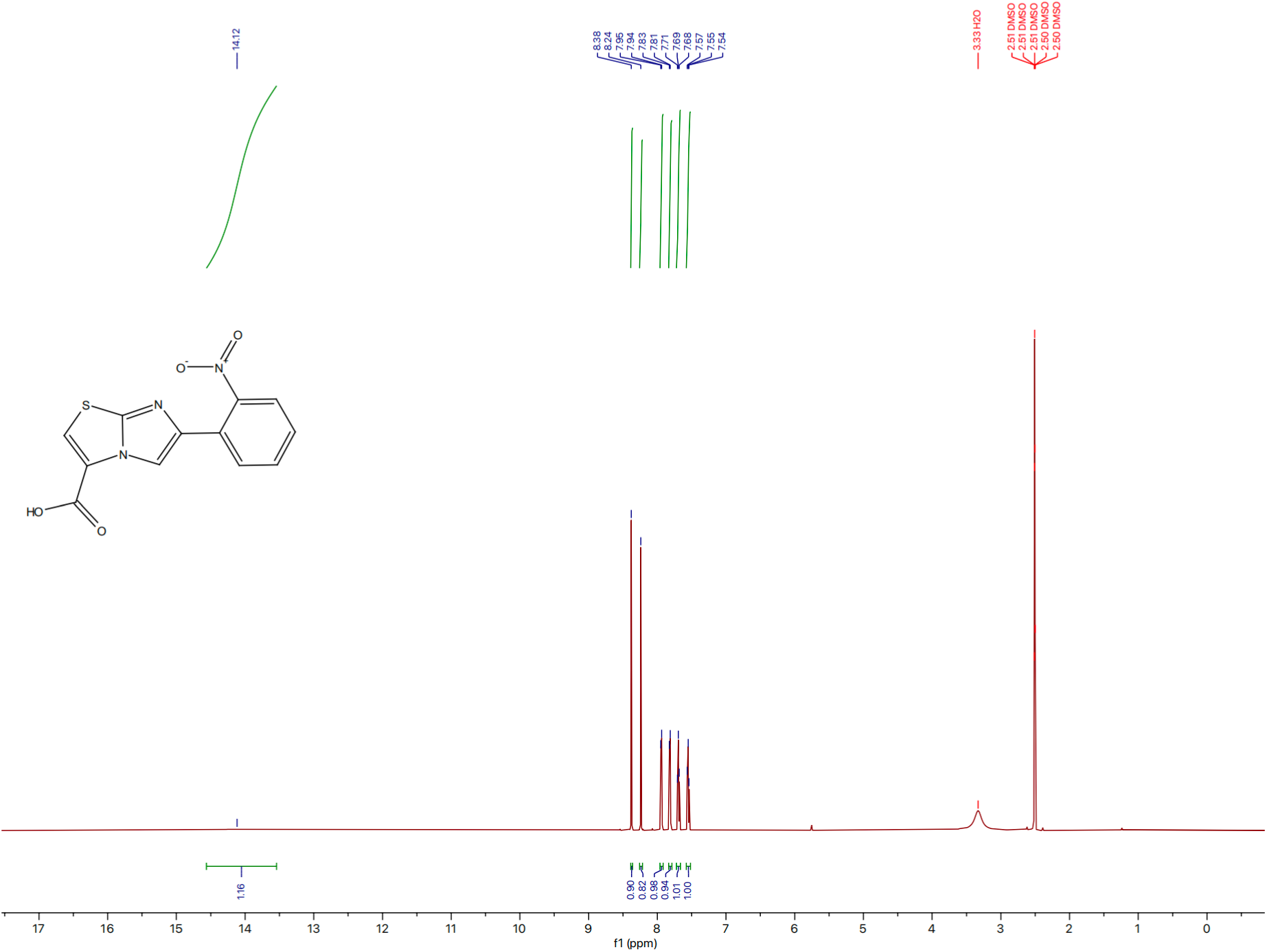

**^1^H-NMR spectrum of D3**

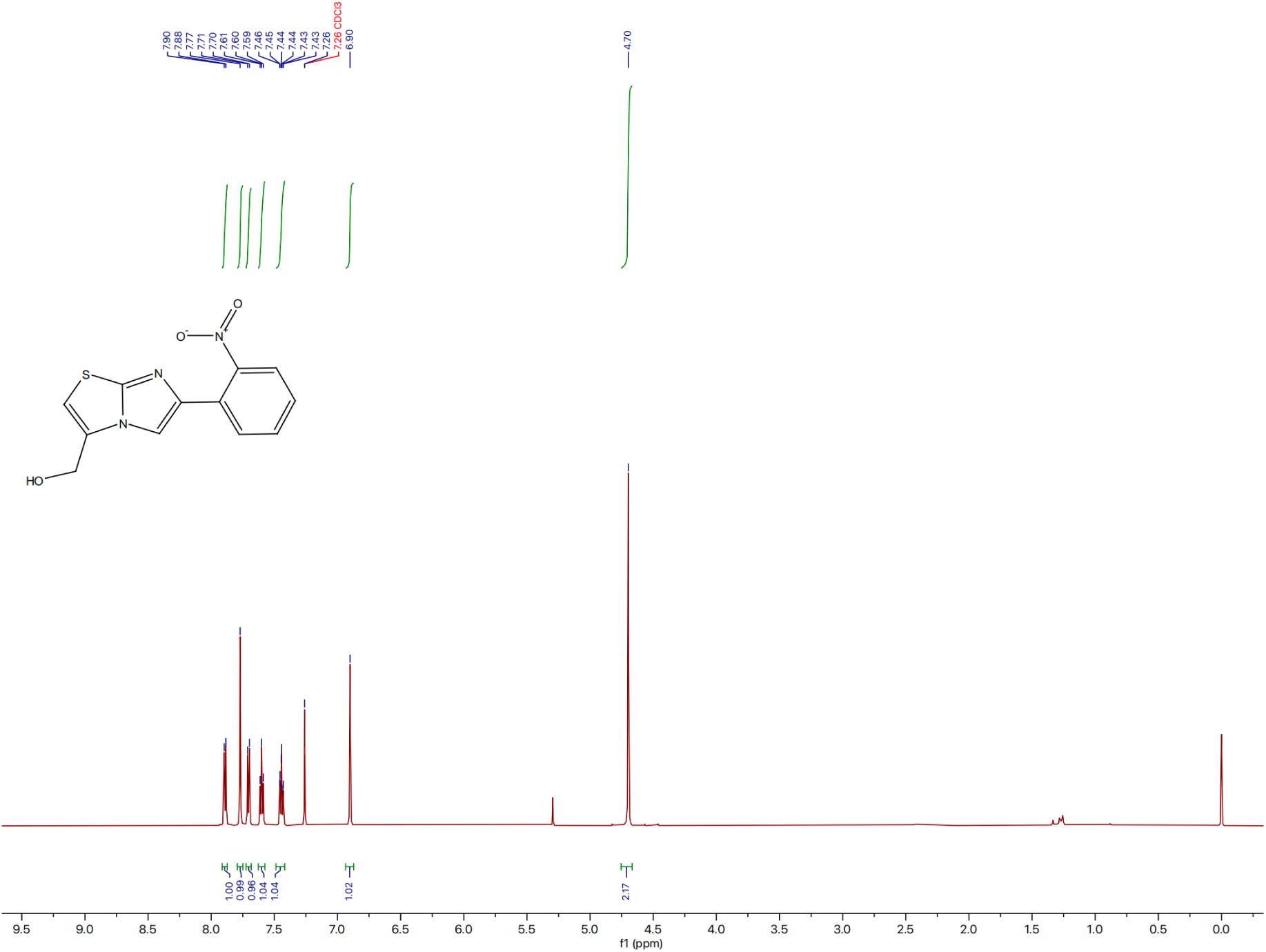

**^1^H-NMR spectrum of D4**

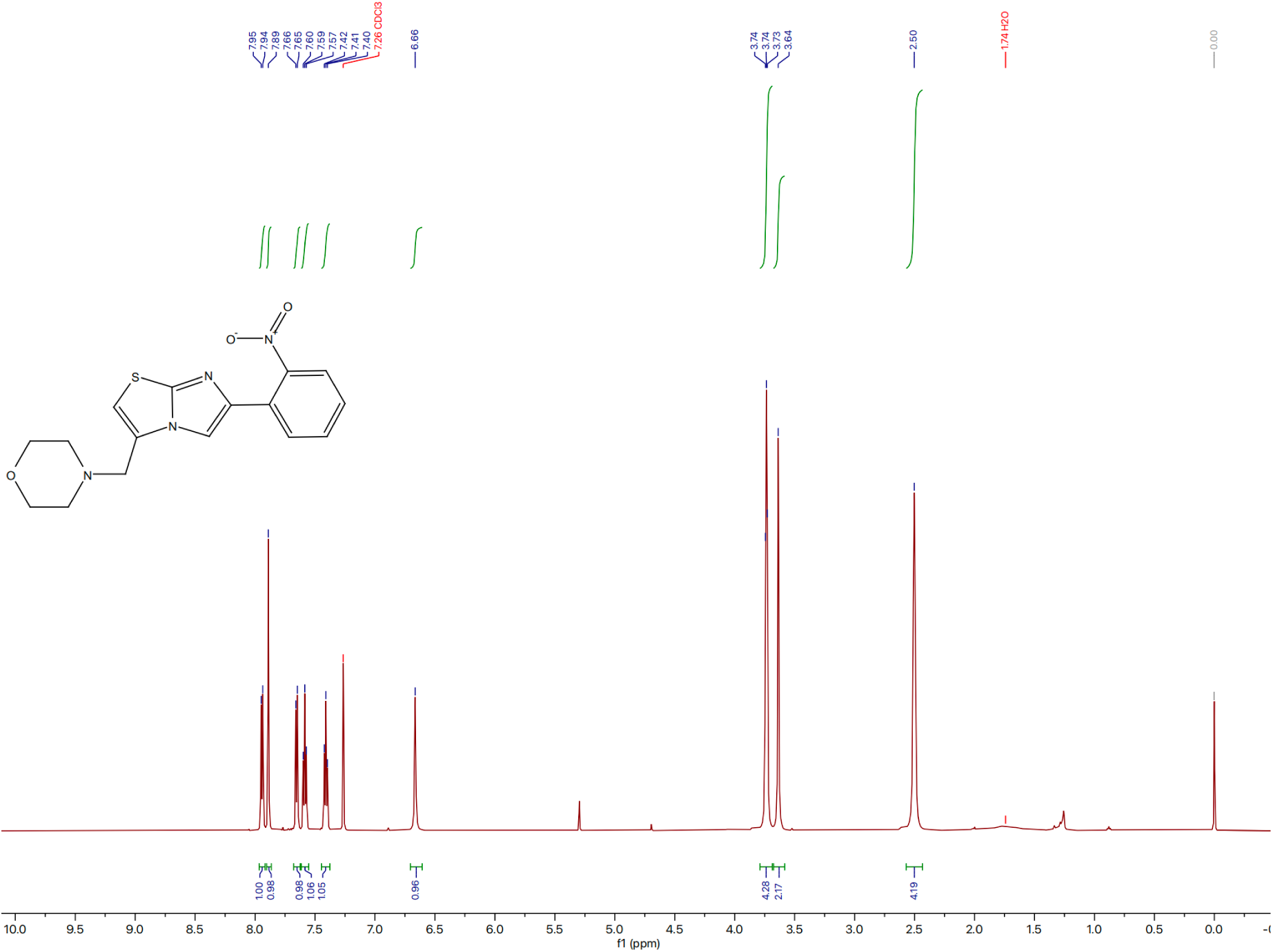

**^1^H-NMR spectrum of compound D5**

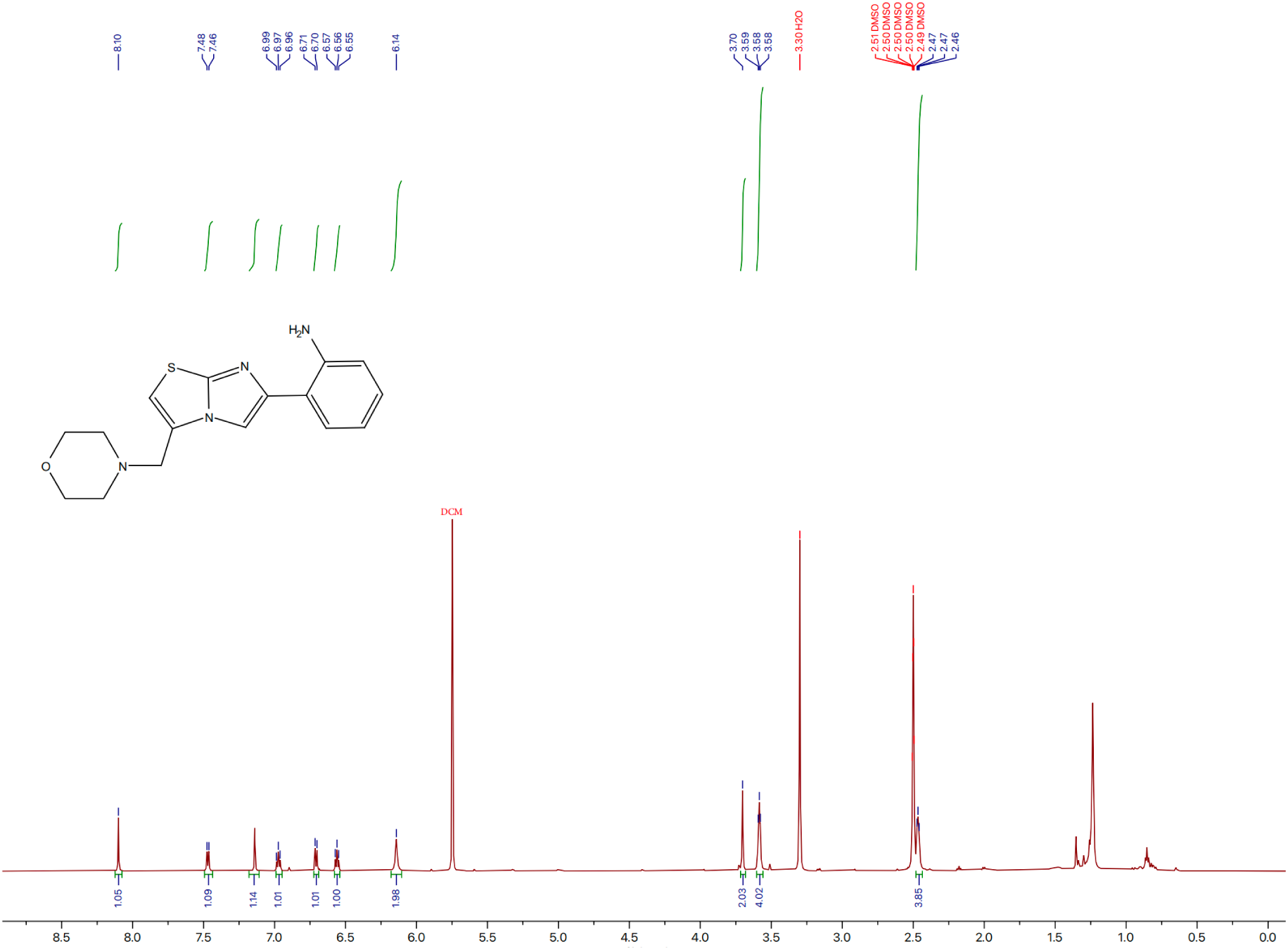

**^1^H-NMR spectrum of SRT2104**

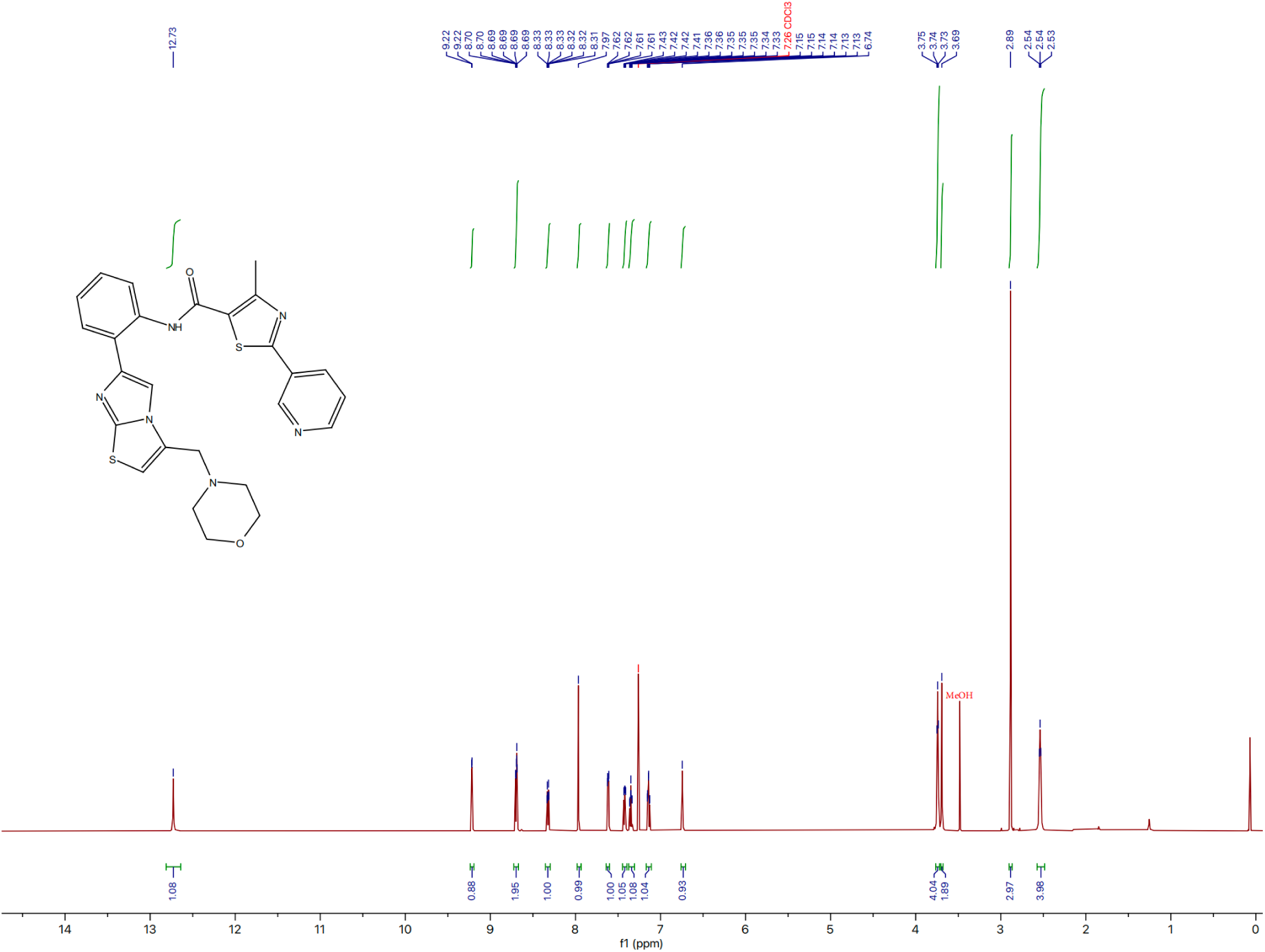

**^13C^-NMR spectrum of SRT2104**

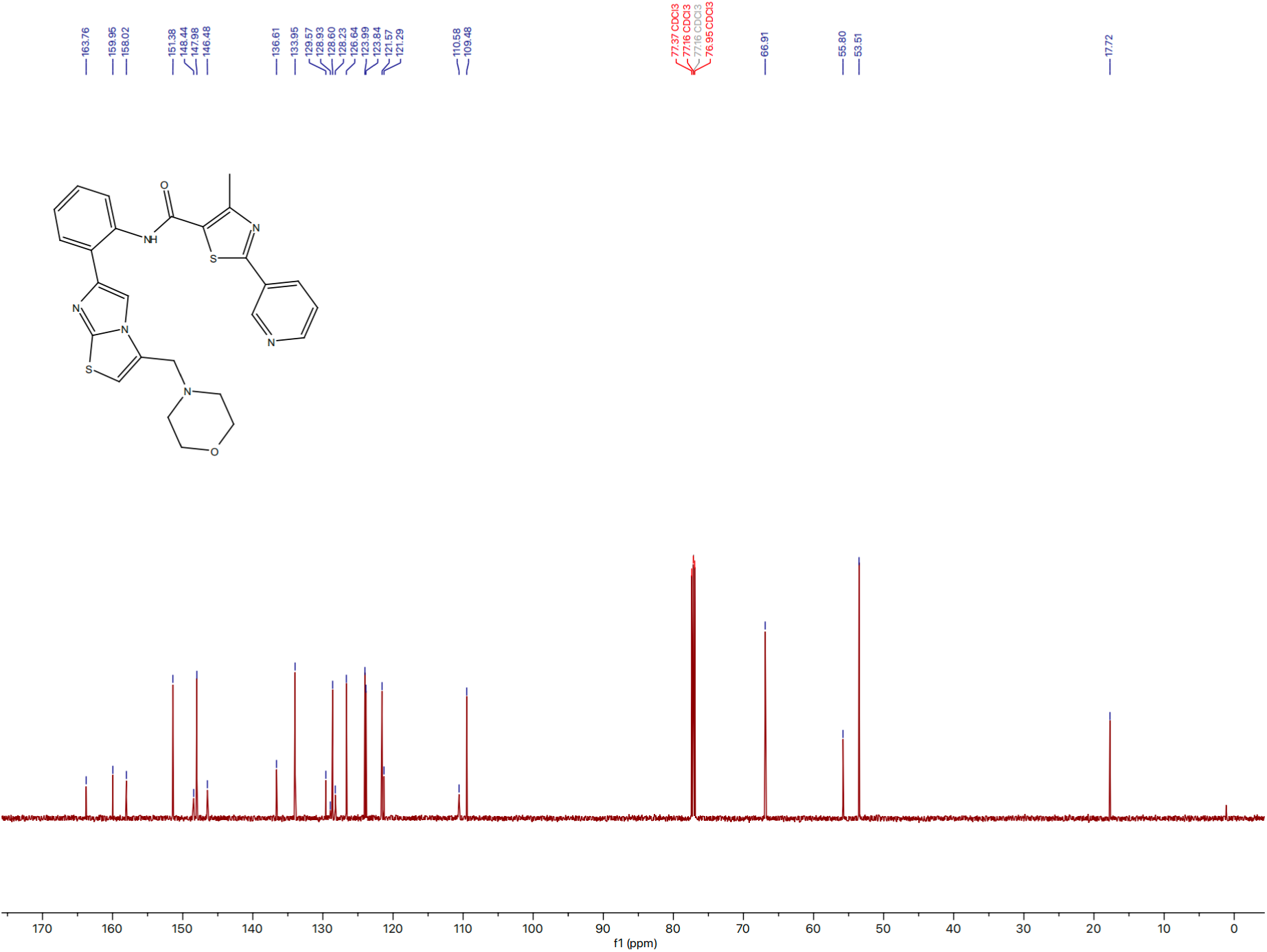

**ESI^-^-MS of SRT2104**

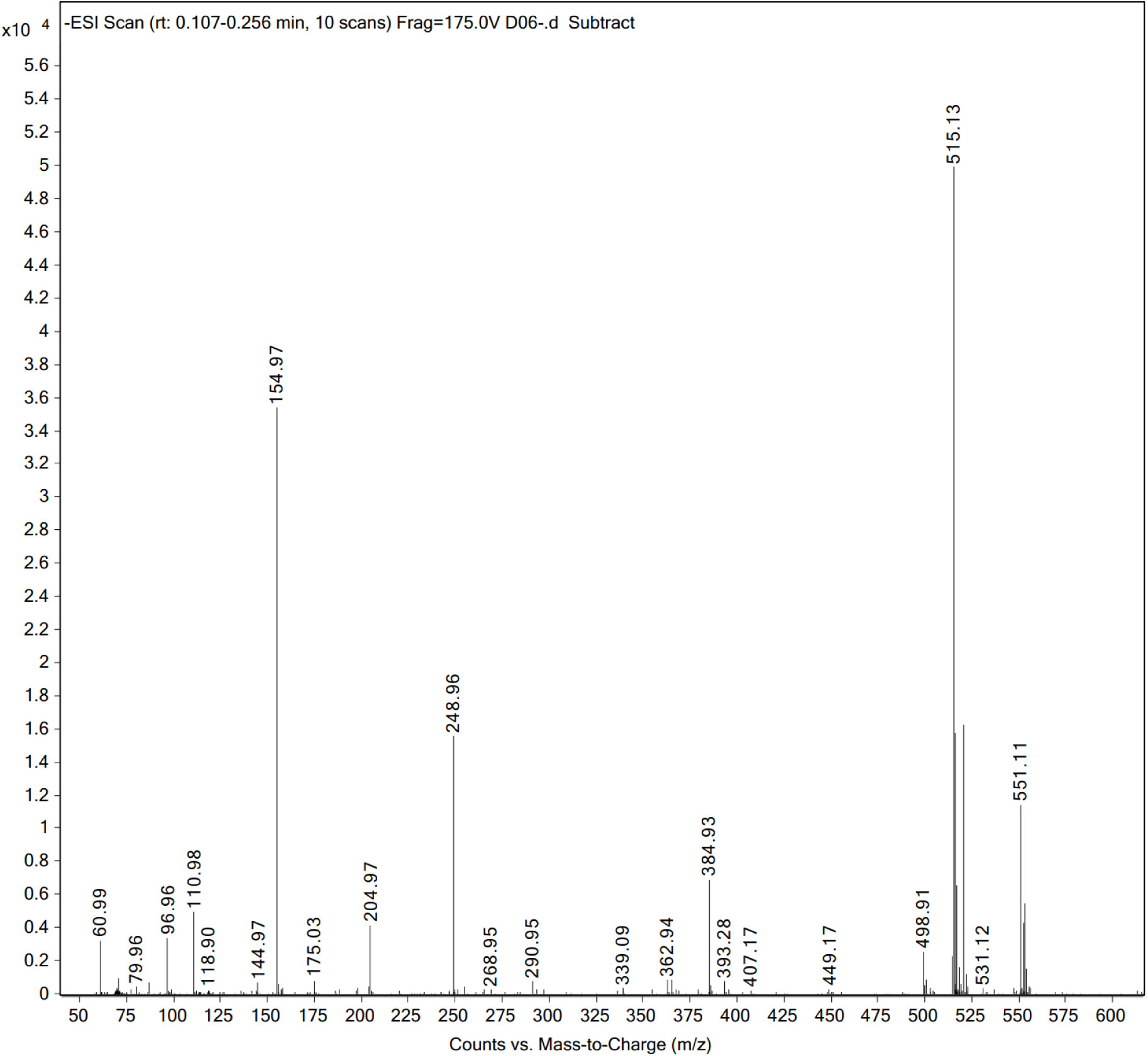

**^1^H-NMR spectrum of DS2**

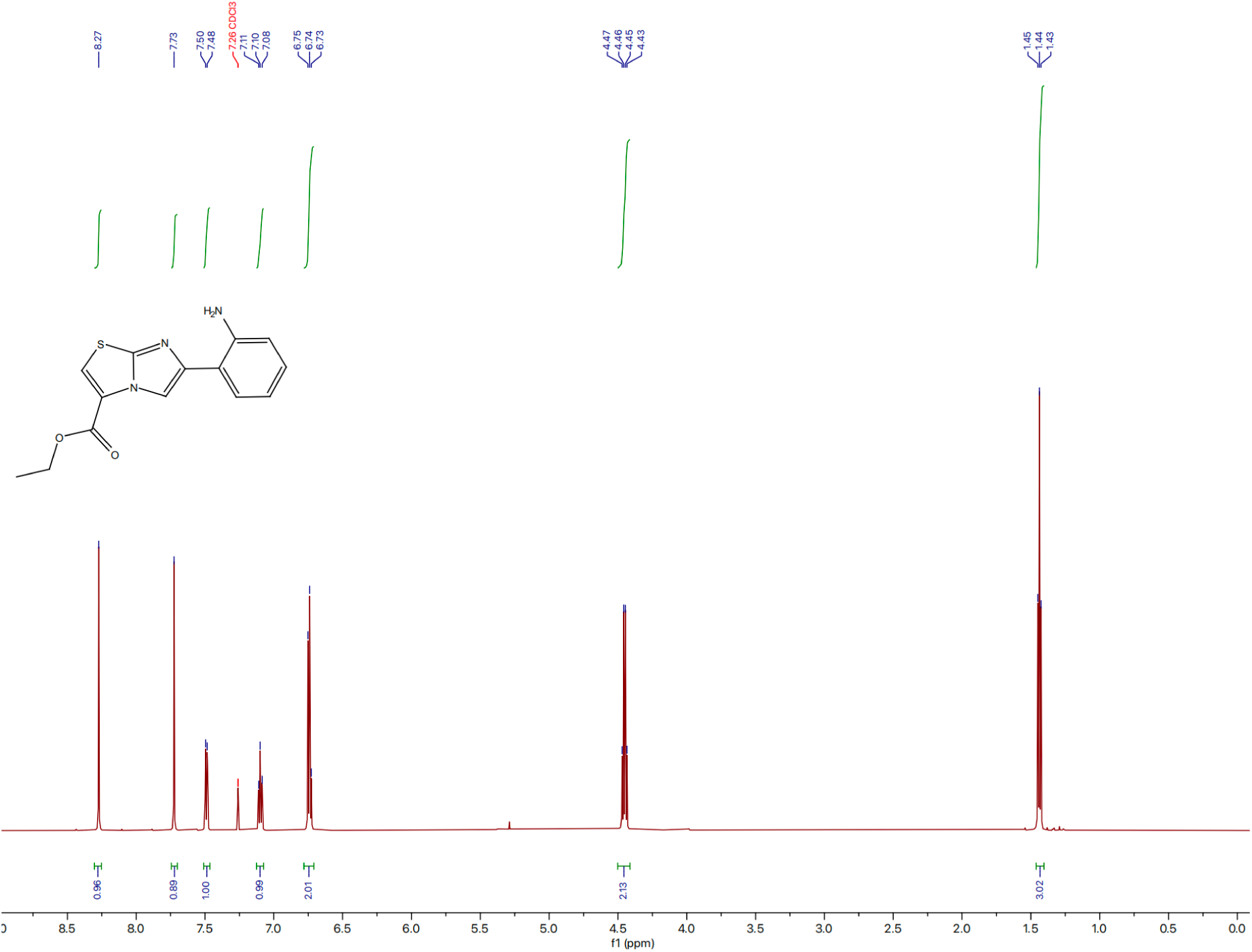

**ESI^+^-MS of DS3**

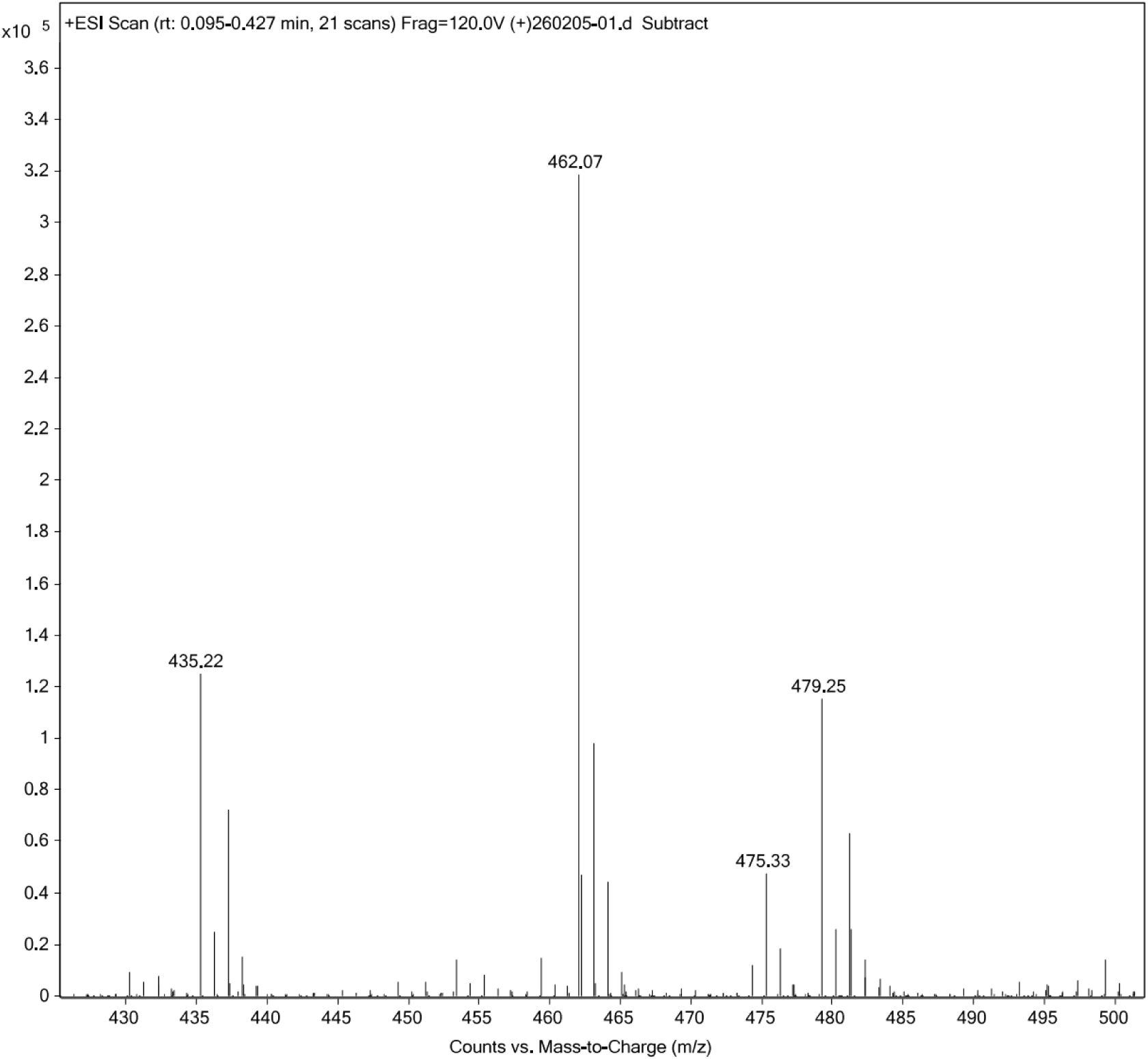

**^1^H-NMR spectrum of SIRT-N3**

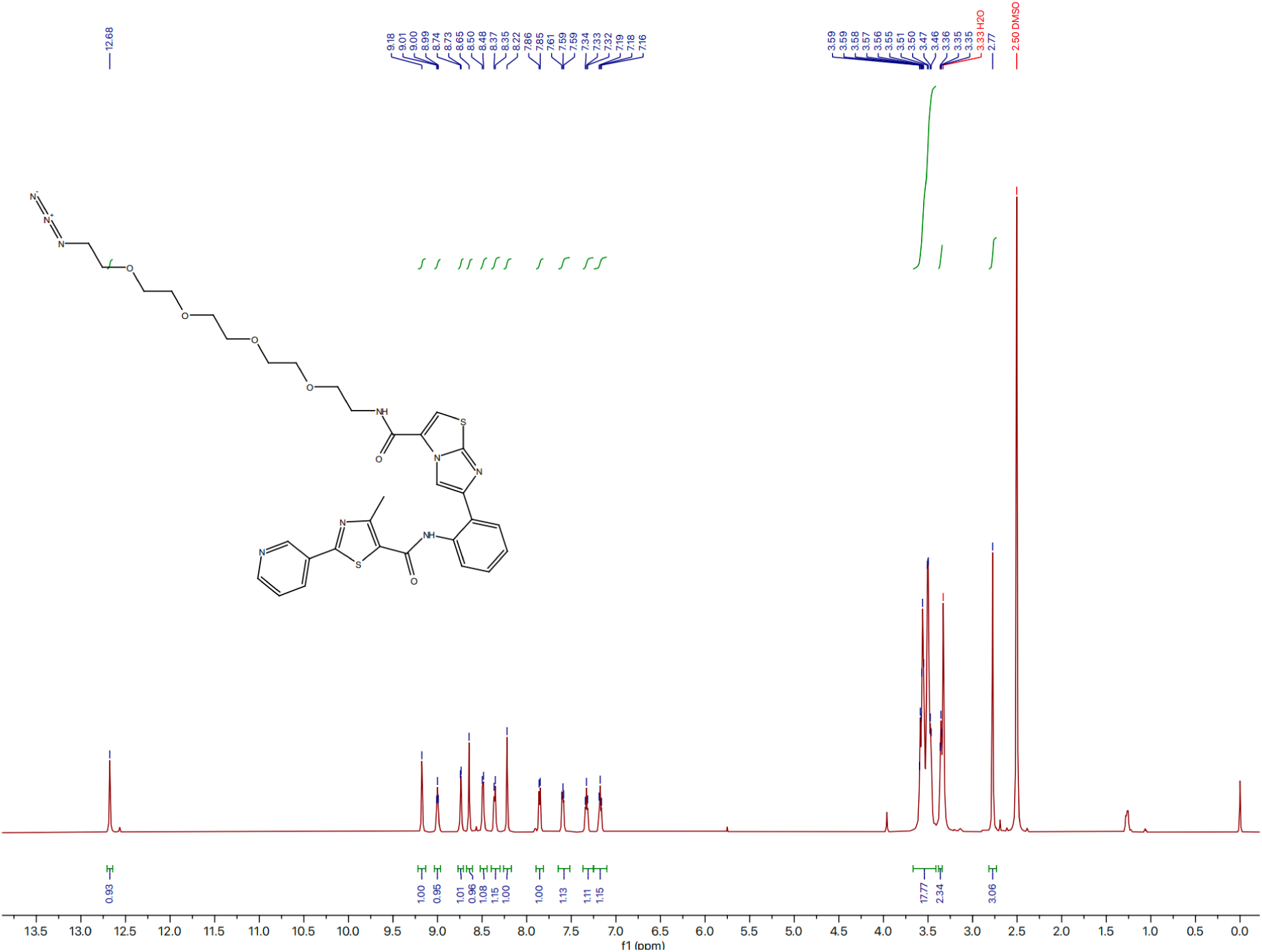

**^13^C-NMR spectrum of SIRT-N3**

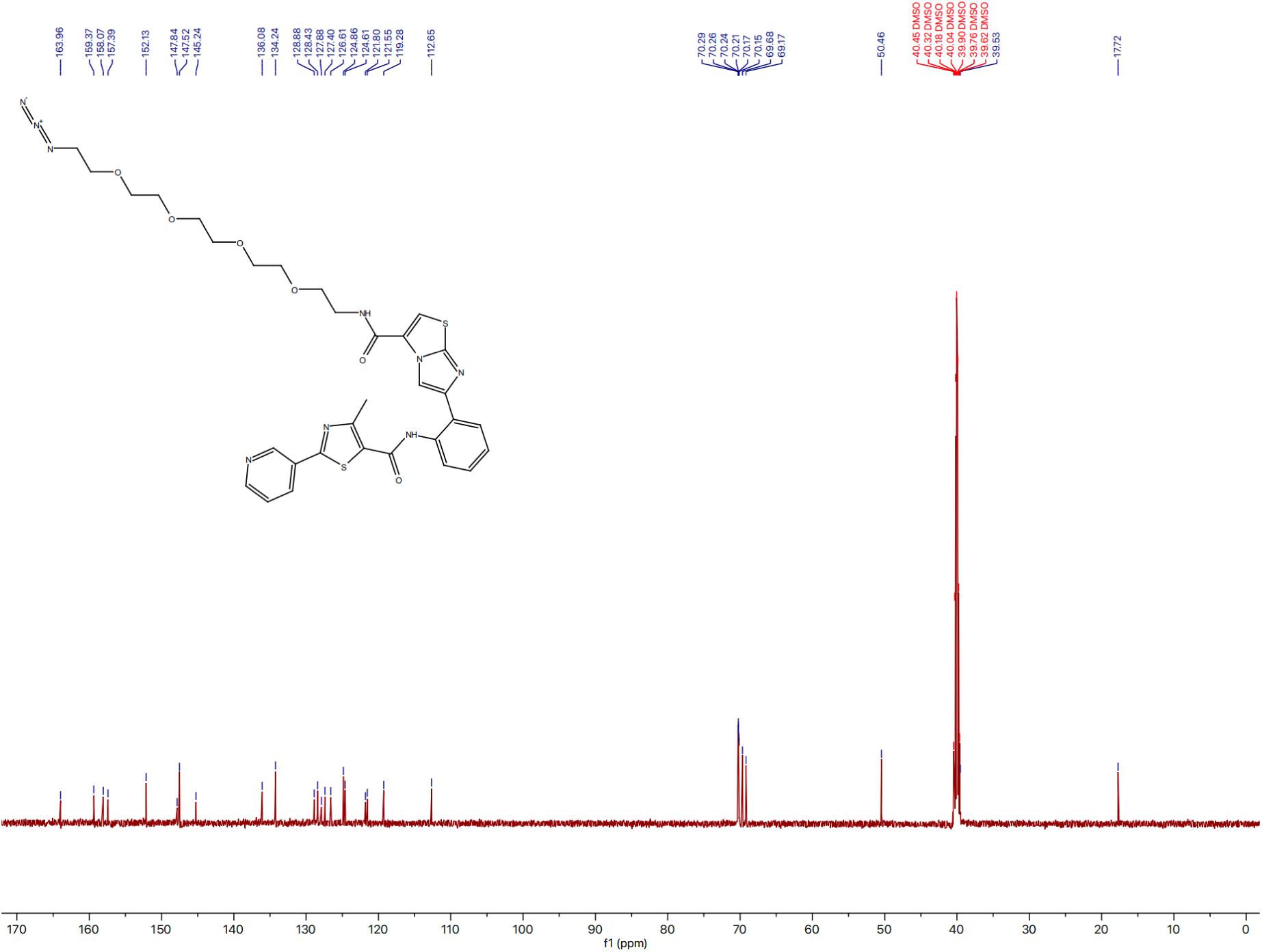

**ESI^+^-HRMS of SIRT-N3**

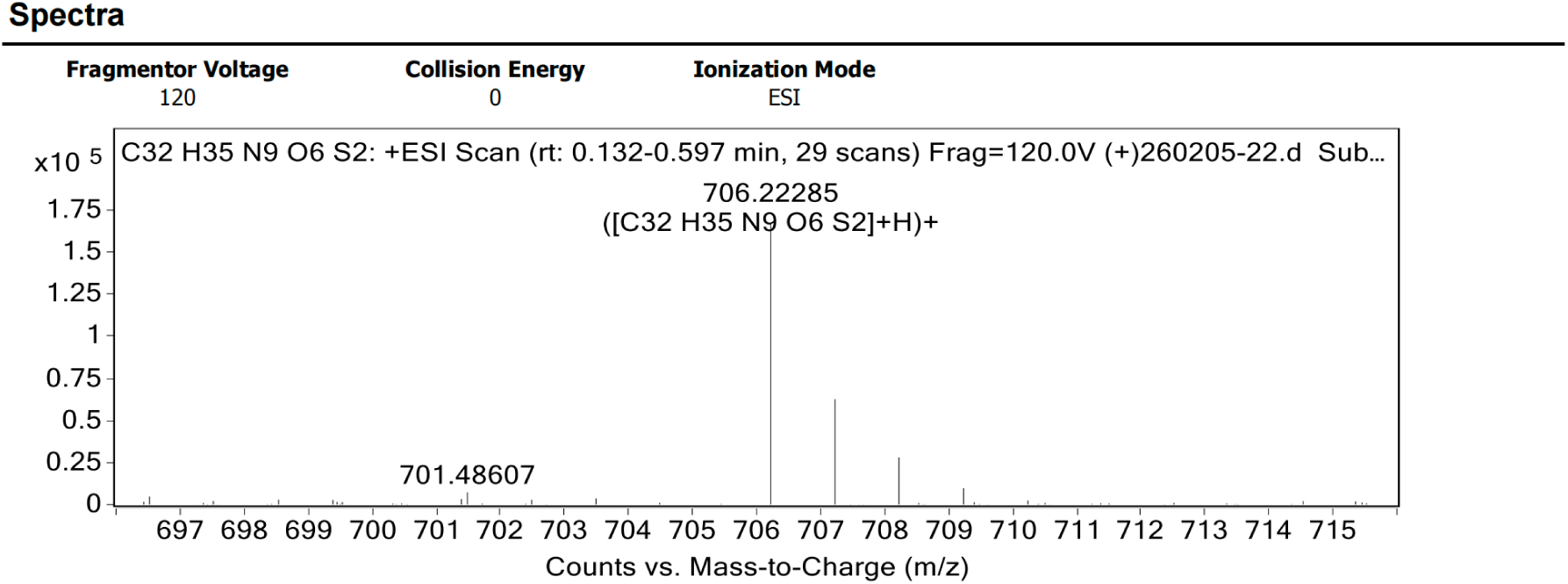

**MS of modified oligo**

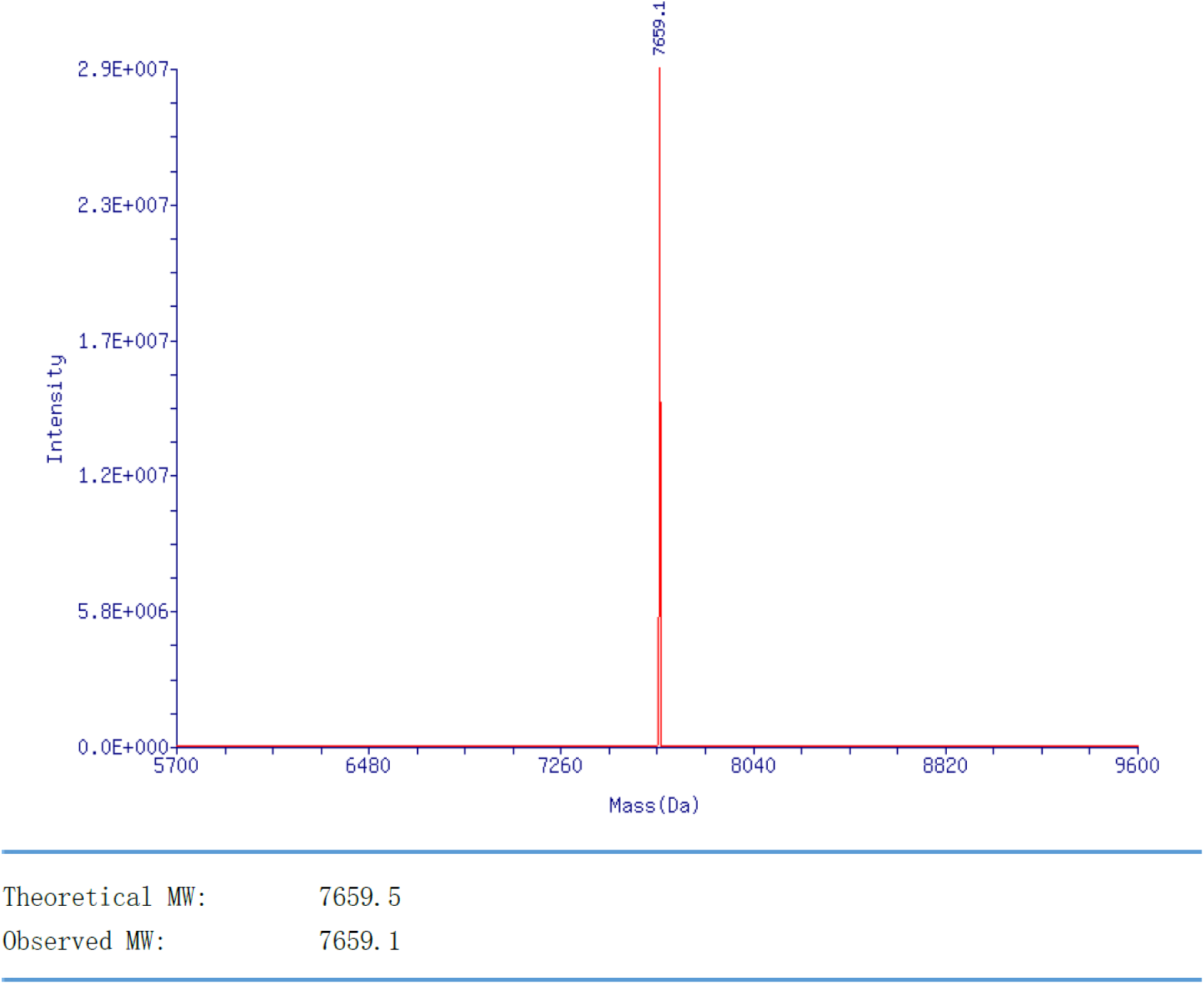

**MS of EpiDEC**

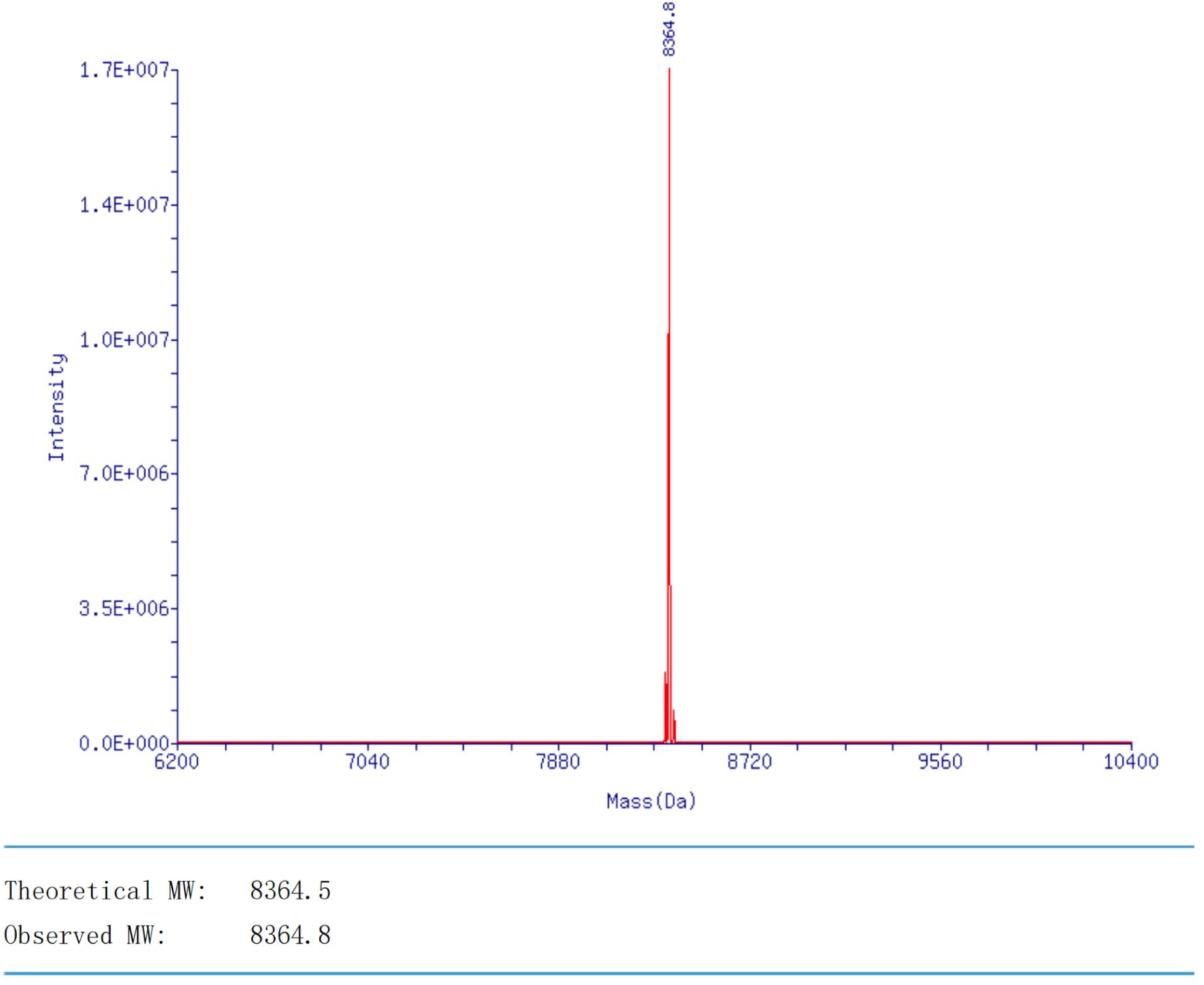

**MS of Cy5-EpiDEC**

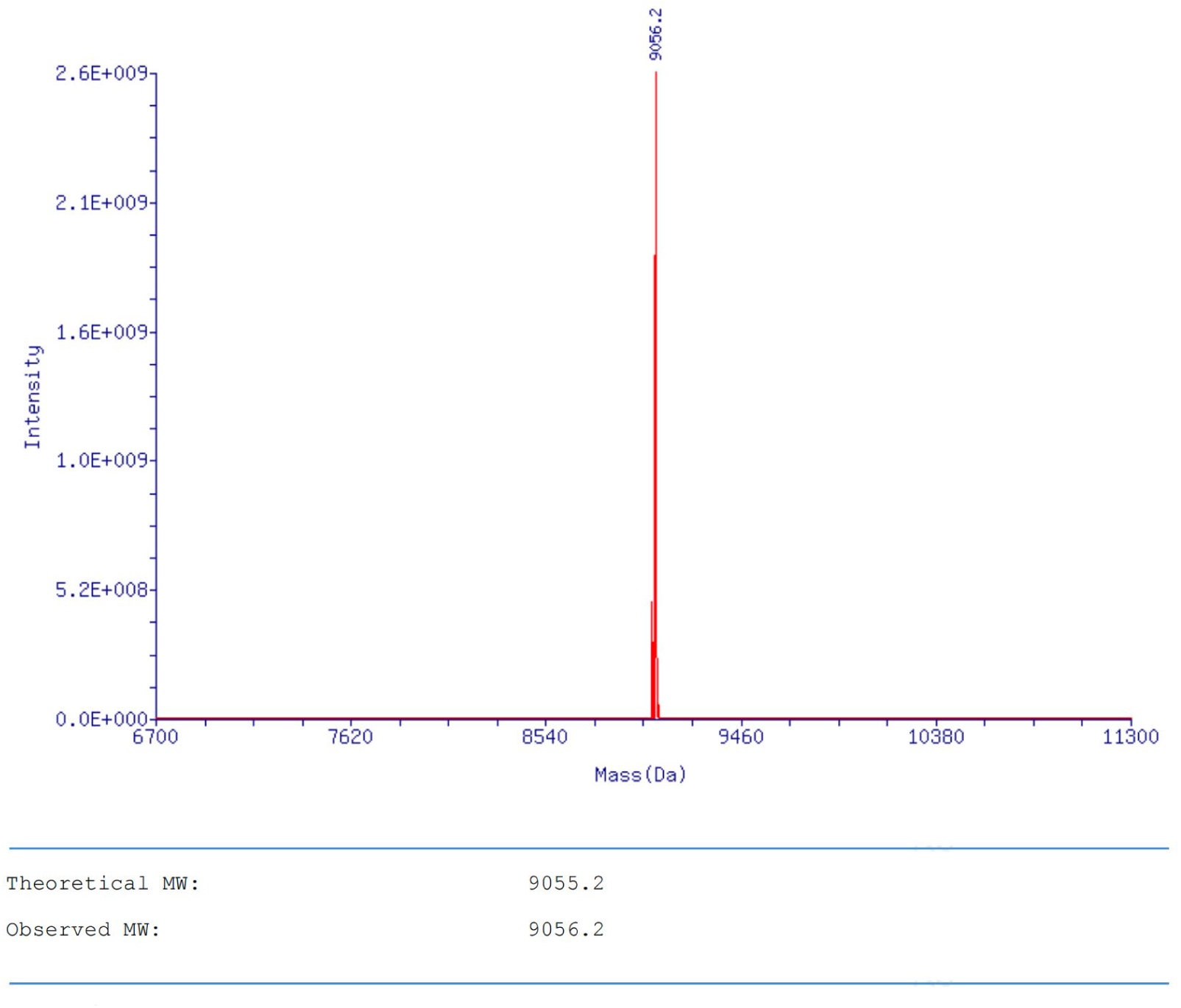

**HPLC of EpiDEC**

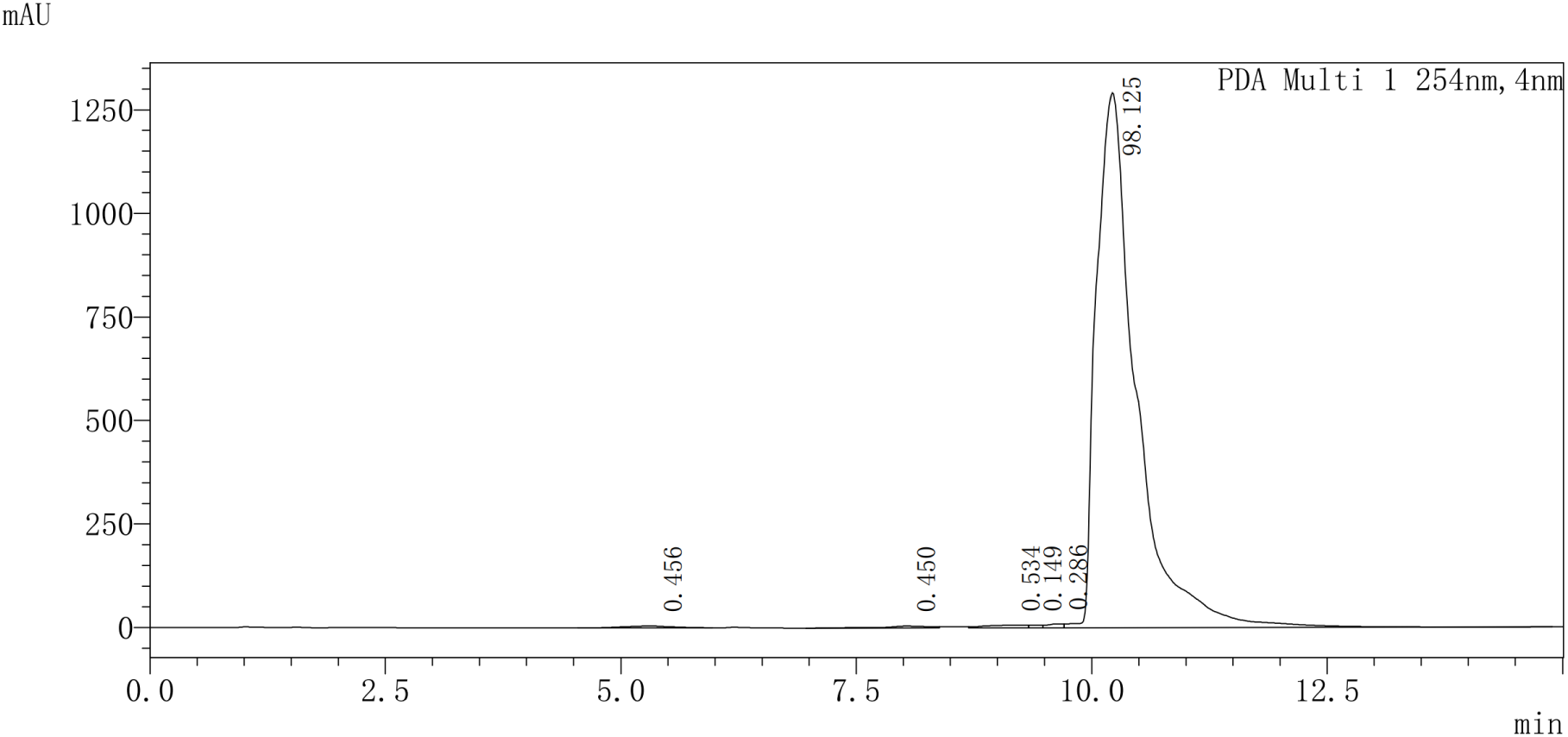

**HPLC of SRT2104**

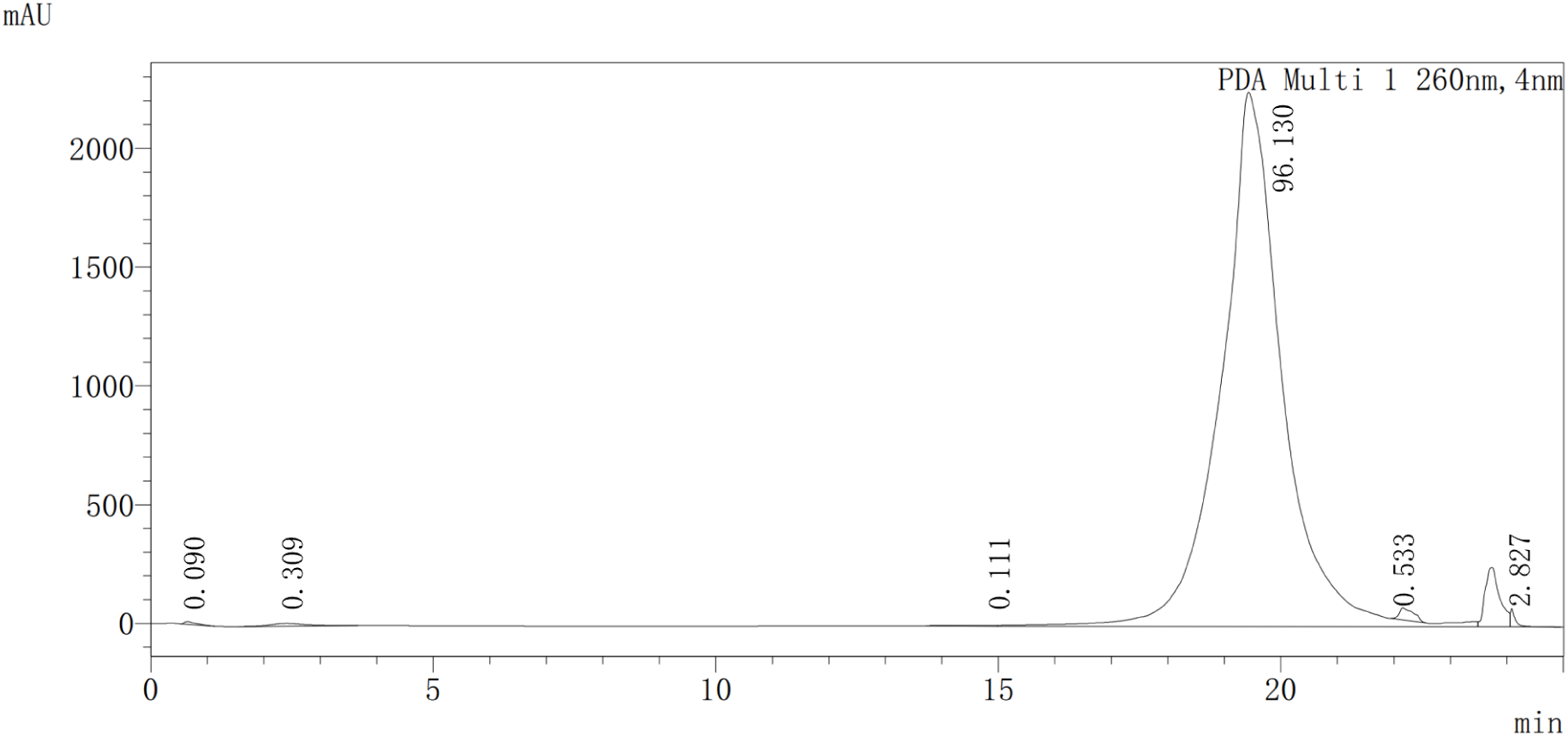

## Notes

https://doi.org/10.6084/m9.figshare.35239639

### Competing Interest Statement

The authors have declared no competing interest.

